# Sex-biased population genetics models of local ancestry: a phase-type distribution approach

**DOI:** 10.64898/2026.12.16.773803

**Authors:** Javier González-Delgado, Andrii Serdiuk, Victor Krim-Yee, Simon Gravel

## Abstract

The genomes of admixed individuals can be modeled as mosaics of segments, or tracts, inherited from different source populations. Because recombination breaks down these tracts over generations, their length distribution is informative about the timing and magnitude of admixture. Existing inference tools using tract lengths rely on Markovian approximations that are biased for recent admixture and are restricted to autosomes, which prevents the inference of sex-specific migration. Here we generalize tract-length inference to include sex-biased migration and the X chromosome. To do so, we present a framework to build Markovian approximations of genetic transmission, which starts by modeling recombination during a single meiosis as a Markov process along the genome, and then derives Markov models of ancestral lineages as Quotient Markov Chains. This framework clarifies the relationship between classical Markovian approximations, provides generic formulae for their transition rates, and yields models of increasing accuracy and biological realism. We then show that, under any such model, the distribution of tract lengths can be expressed as a phase-type distribution (or a mixture of them), which avoids tedious model-specific calculations. These methods are implemented in `tracts 2.0`, which also adopts a standardized, Demes-based specification of demographic models. The suitability of `tracts 2.0` is illustrated through demographic inference from local ancestry on six admixed populations from the 1000 Genomes Project, in which tracts on the autosomes and the X chromosome are analyzed jointly. Inferred models with a single pulse of gene flow recapitulate previously documented patterns of male-biased European gene flow in most populations. The best-fit models, however, feature recurrent gene flow. In the Colombian and Puerto Rican populations, inferred gene flow in more recent generations features male bias from multiple source populations, implying a female-biased contribution from the admixed population.

## 1 Introduction

In many species, geographic or social boundaries lead to preferential mating within subgroups. Such preferential mating can lead, via mutation, drift, and selection, to divergence in allele frequencies across subgroups. Admixture refers to mating between individuals from diverged subgroups (which we also refer to as *source populations*). Models of admixture can be relevant to describe demographic or evolutionary changes, as well as to describe observed patterns of genetic diversity. The relevant definition of source populations is problem-specific – as such, admixture is not so much an intrinsic property of a mating event as a property of the model we use to make sense of observations. In a demographic model, populations or individuals are considered admixed if they receive ancestry from two or more source populations. Real populations or individuals are referred to as admixed when we model their genome using an admixture model.

To understand why admixture produces distinct patterns of genetic diversity along the genome, it is useful to consider the genome of each individual as a mosaic of segments inherited from different ancestors at some point in the past. In admixed individuals, we can imagine constructing a mosaic by tracing the inheritance of each genomic segment to its most recent ancestor from a source population, and labeling the segment according to the corresponding source population – we refer to such labeling as *local ancestry*. Genetic variation within a mosaic piece in an admixed individual will tend to be more similar to the corresponding source population, leading to tracts of correlated variation along the genome. Given suitable reference panels related to the source populations, it is often possible to infer local ancestry for sufficiently recent admixture and sufficiently diverged sources [22, 15, 28, 4].

Several approaches have been proposed to learn about admixture history from these correlation patterns. Because recombination breaks down inherited tracts over generations, the length of local ancestry tracts (or the decay of ancestry-related linkage disequilibrium) is informative about the magnitude and timing of admixture events [13, 25, 29]. The `tracts 1.0` approach [13], for example, models the expected length distribution of continuous ancestry tracts. By comparing observations to predictions under different demographic models, it allows the timing and magnitude of migration events to be inferred. The model implemented in `tracts 1.0` has a few clear limitations. First, it is biased for recent migrations [20], as it relies on a Markovian approximation that becomes less accurate in such cases. Second, it is restricted to autosomal sequences, and is therefore of limited use for learning about sex-specific admixture patterns. Third, it models the admixed population as randomly mating, an assumption that is frequently violated. In this work, we overcome the second limitation and mitigate the first.

The basic admixture model used in `tracts 1.0` is rather straightforward [13, 34]: in a target (admixed) population, monoecious individuals at generation *t* have parents either in source population *p* (with probability *m*_*p*_(*t*)), or within the target population (with probability 1 − ∑_*p*_*m*_*p*_(*t*)). Generalizing this model is also straightforward. For example, Goldberg and colleagues [11, 10] proposed a dioecious generalization to account for sex-specific migration rates (where males and females have different rates *m*_*p*_(*t*)). We could similarly extend this framework and define models taking into account structure or assortative mating within the admixed population. However, inference under these models is challenging. [11, 10] derived recursions for mean ancestry proportions along the autosomes and X chromosome within the target population under their sex-biased model, but found that these provided limited information about admixture dynamics – they highlighted ancestry tract lengths as a possible source of additional information. However, deriving tract length distributions poses analytical and numerical challenges as the number of ancestral configurations that we need to model grows with model complexity.

To address this challenge, we present a general framework for building Markovian approximations for more complex genetic transmission models. The main idea is to start by modeling recombination during a single meiosis as a Markov process, and derive Markovian properties on lineages as Quotient Markov Chains [24]. This clarifies the relationship between different classical Markovian approximations and provides generic formulae for Markov transition rates. We apply this framework to model recent admixture, sex-specific admixture and admixture along the X chromosome, and expect that it will be useful beyond local ancestry analysis.

A wide range of predictions can be generated from these approximate models. In this work, we leverage phase-type distributions to derive analytical expressions for the distribution of tract lengths under arbitrary Markovian transmission models. Phase-type distributions describe the time to absorption in a finite-state Markov chain. They are used in biostatistics [1], queuing theory [2] and risk theory [5]. However, their suitability for population genetics was only recently highlighted [17, 16], in the context of coalescent models in which the Markov states (for example, the number of lineages) vary as we go back in time. By modeling ancestry tracts with phase-type distributions, we can compute tract length distributions under sex-specific migration and recombination models, under different transmission modes including sex chromosomes, and at different levels of accuracy. Because tract length distributions are obtained through standard matrix operations, rather than model-specific closed-form calculations, this framework also substantially reduces analytical development time when exploring new models.

The methods developed in this work are implemented in a new version of tracts [13], a software package that infers migration parameters by comparing model-based predictions to the observed distribution of ancestry tract lengths. To use tracts, the user needs to provide a parameterized demographic history. Specifying parameterized demographic models is prone to programming errors [31], and there has been a push in the population genomics community to adopt standardized representations of demographic models that can be shared across software tools [12]. An additional contribution of this work is an adaptation of the Demes demographic representation to models of continuous admixture. The Python implementation of `tracts 2.0` is available at https://github.com/gravelLab/tracts/.

We show that the new framework accurately predicts the length distributions of ancestry tracts on both the autosomes and the X chromosome in six admixed populations from the 1000 Genomes Project [33], with African, European and American ancestries (defined at a time prior to the onset of transatlantic colonization of the Americas). In all six populations, a single-pulse model underestimates the number of long tracts for at least one ancestry. Models that combine several pulses or allow continuous migration correct these departures and substantially improve the fit. Because the X chromosome is modeled jointly with the autosomes, these analyses also yield estimates of sex-specific migration. In most populations, the inferred histories feature a strong male bias in the European contribution, often together with female-biased African or American contributions. Inferred models predict that X chromosome lineages experienced admixture earlier, on average, than autosomal lineages (Figure J.8, particularly in the CLM and PUR population, where we infer elevated male-biased gene flow in the recent past.

To keep the main text accessible, proofs, technical developments and methodological extensions are deferred to the Appendix. This paper is organized as follows:

- In Section 2, we present a general framework for modeling local ancestry as a Markov process. The most accurate model, which relies on the fewest biological assumptions, is described in Section 2.1. Although this model is formally Markovian, it is computationally infeasible in most practical cases. In Section 2.2, we introduce a pipeline that approximates this model through several successive steps, progressively discarding information about genetic transmission while gaining computational efficiency. Three levels of simplification are described in Sections 2.2.1, 2.2.2 and 2.2.3 respectively.
- In Section 3, we introduce the phase-type machinery that enables the derivation of tract length distributions from the models presented in Section 2.
- In Section 4, we describe how demographic inference is performed in `tracts 2.0`. We introduce parametric demographic models, in which the sex-specific migration matrices are determined by a small set of time, rate and sex-bias parameters (Section 4.1), and the optimization strategy used to estimate these parameters by maximum likelihood from autosomal and X chromosome tracts (Section 4.2).
- In Section 5, we apply `tracts 2.0` to six admixed populations from the 1000 Genomes Project. For each one, we compare a single-pulse model with a more complex demographic model, and use the joint analysis of autosomal and X chromosome tracts to infer sex-biased admixture histories.

The reader interested in applications more than in theory can read Section 2.1 for an overview of the models, and skip to Sections 4 and 5.

## 2 Markovian transmission models and local ancestry

### 2.1 A Markovian pedigree-wide (PW) admixture model

To model local ancestry along the genome, we aim to trace each locus in a contemporary genome to a past gene flow event. We consider a single individual at a time, the *proband*, and one haploid copy of their genome, which we will refer to as a *ploid*. Given a ploid, we will analyze the pedigree of the contributing parent (at *t* = 1) going back to generation *T*, assumed to be deep enough that every ancestral lineage encounters gene flow within the pedigree. For simplicity, we also assume that no ancestor occurs more than once in the genealogy. In this setting, ancestry patterns in the proband’s ploid depend on two factors that we will treat as random variables: whether each ancestor is a migrant, and the gamete formation process at each generation, which includes recombination. We will refer to the two random components as the migration status and the transmission status. Throughout, the terms ‘migrant’ and ‘migration’ refer to individuals from the source population entering the target population in the model – they do not entail geographic movement.

To model the migration status, we assume a standard discrete-generations model [34, 13]. Consider *P >* 0 source populations contributing migrants over the last *T >* 0 generations to a target population. Then, a female (resp. male) individual sampled at generation *t* ∈ {1, …, *T* } is a migrant from population *p* ∈ {1, …, *P*} with probability 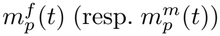. Otherwise, they have two parents from the admixed population. In other words, for *δ*∈ {*m, f*}, the probability 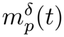 corresponds to the expected proportion of type-*δ* individuals from the target population who originate from population *p* at time *t*. The total type-*δ* expected replacement at generation *t* is given by 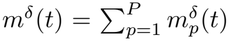. Here, *t* = 1 refers to the parents of the proband. This setting is illustrated in Figure 1(a) for the case *P* = 2.

**Figure 1:**
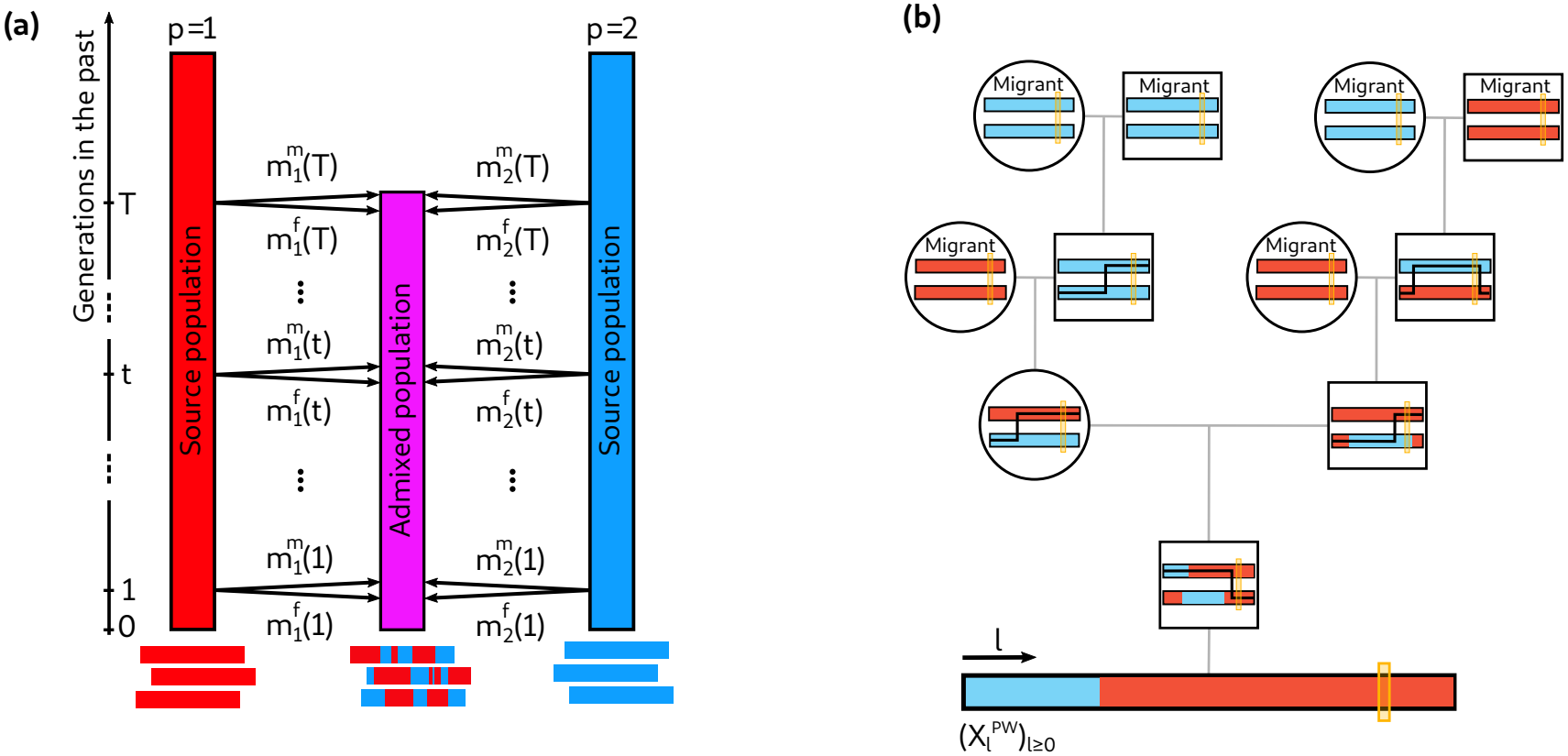
(a): Adapted from [11, Figure 1]. Illustration of the sex-biased admixture model starting at generation *T* in the past, for *P* = 2. At each generation *t* ∈ {1, …, *T*} and for every *δ* ∈ {*m, f*}, a proportion 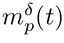 of the target population (purple) is replaced by type-*δ* migrants from source population *p* ∈ {1, 2}. (b): The configuration of migrant individuals and the Markovian paths describing transmissions fully determine the ancestry tracts on the proband’s genome. The state 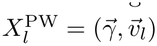 at locus *l* is defined by the migration status 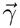 of all individuals, which does not change along the genome, together with meiotic copying choices 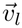 (highlighted in yellow).

When modeling transmission status, we use the classical assumption that recombinations occur randomly and independently so that the copying process during each meiosis follows a continuous-time Markovian path along the genome, alternating between the two parental ploids. Along that path, transitions take place according to a recombination map, which can be sex-dependent (although we will consider only overall scale differences between sexes). This commonly-used recombination model ignores a few biological effects, such as gene conversion, crossover interference, transmission distortion, or non-sex related genetic effects on the recombination maps. We ignore mutations, as they do not affect local ancestry.

We define locus-specific pedigree states 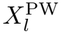 as the collection of binary transmission decisions 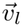 for each meiosis in the pedigree, together with the migration configuration 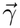 of all individuals in the pedigree. The pedigree states are therefore a collection of states following independent Markov processes along the genome: even the migration status 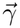, which does not change along the genome, can be defined as a Markov model with zero transition rate (Figure 1(b)). Thus, the Pedigree-wide model is itself Markovian (see Appendix A for formal definitions).

However, implementing the Pedigree-wide model in practice is challenging. First, its state space is very large: states must account for a migration status and a transmission status for each ancestor, whether they carry ancestral material or not. Second, the state space is *disconnected*: because migration states do not change along the genome, each migration configuration defines a disconnected Markov model. In many analytic approaches, this requires us to consider each connected component separately. Under a simplified scenario in which all ancestors in generation *T* are migrants from *P* source populations, and all other individuals are non-migrants, there are 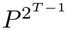 possible migration configurations, each corresponding to a set of 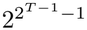 connected states. This makes the model impractical for large *T* . To derive a Markov model that is computationally feasible, we would need to reduce the number of states, and ideally combine disconnected subspaces. To this end, we apply successive levels of approximation until a suitable trade-off between accuracy and computational cost is achieved. This strategy is presented in the following section, and outlined in Figure 2.

**Figure 2:**
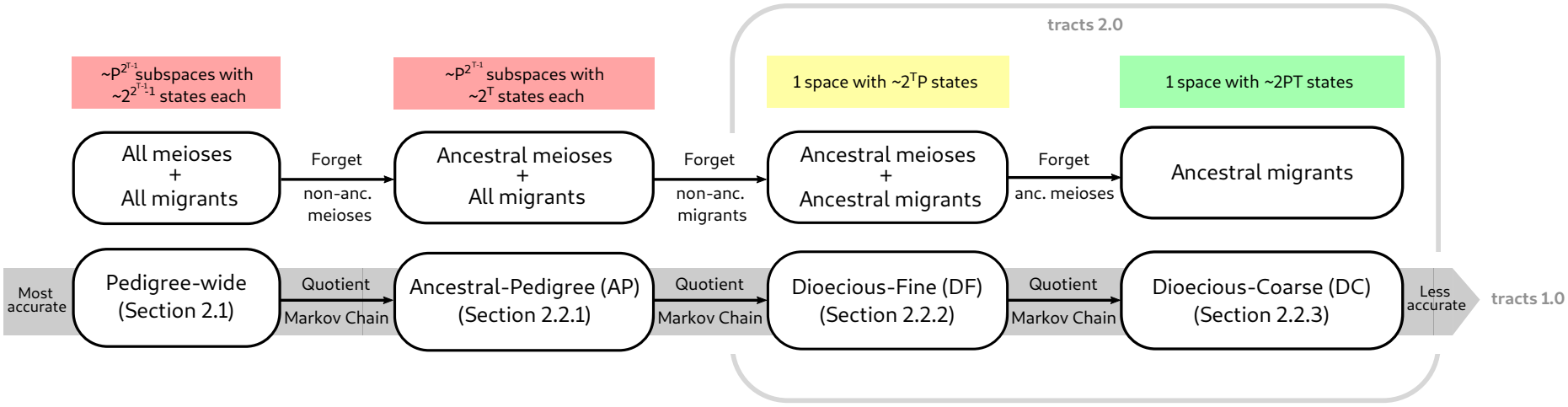
Pipeline of the approximation strategy to define computationally efficient local ancestry models. Each approximation step corresponds to a Quotient Markov Chain defined by forgetting some of the transmission information.

### 2.2 Toward feasible stochastic models of local ancestry

The general approximation strategy consists of grouping together similar states from a parent Markov model to create a ‘coarse-grained’ representation [24]. We refer to states in the parent model as *micro-states* and the coarse-grained (grouped) states as *macro-states*. The parent process induces a *quotient process* on the coarse-grained states. The quotient process is not necessarily Markovian, but we will define *Quotient Markov Chains*, Markovian approximations to the quotient process. This approach is implicit in many population genetic models, including the Sequentially Markov Coalescent (SMC) [23].

In this work, we introduce three Quotient Markov Chains, corresponding to three nested partitions of the Pedigree-wide state space. The full approximation pipeline is illustrated in Figure 2 and further detailed in the subsections that follow. In Section 2.2.1, we group together states that differ only by transmissions that are not genetically ancestral. This reduces the state space dramatically, but leaves many disconnected components. We then further group together states that differ only by the migrant status of individuals who did not contribute genetically (Section 2.2.2). Finally, we group together states that share the time and population of origin of the last migrant, irrespective of the transmission path (Section 2.2.3). This latter model will be used in all applications.

#### 2.2.1 The Ancestral-Pedigree (AP) admixture model

Most of the transitions in the Pedigree-wide model (Figure 1(b)) are not directly observable: they correspond to recombination events that took place in a genetic segment that was not inherited by the proband. If the most recent migration event at a locus occurred at generation *t*, only *t* − 1 pedigree individuals actually transmitted genetic material. While unobservable recombinations may influence the probability of inheriting from a given individual further downstream, we suppose that they are less informative than ancestral recombinations that directly affect the inheritance path. In the *Ancestral-Pedigree (AP)* model, illustrated in Figure 3(a), we therefore merge together all Pedigree-wide states that share a migration status and an ancestral path in the pedigree.

**Figure 3:**
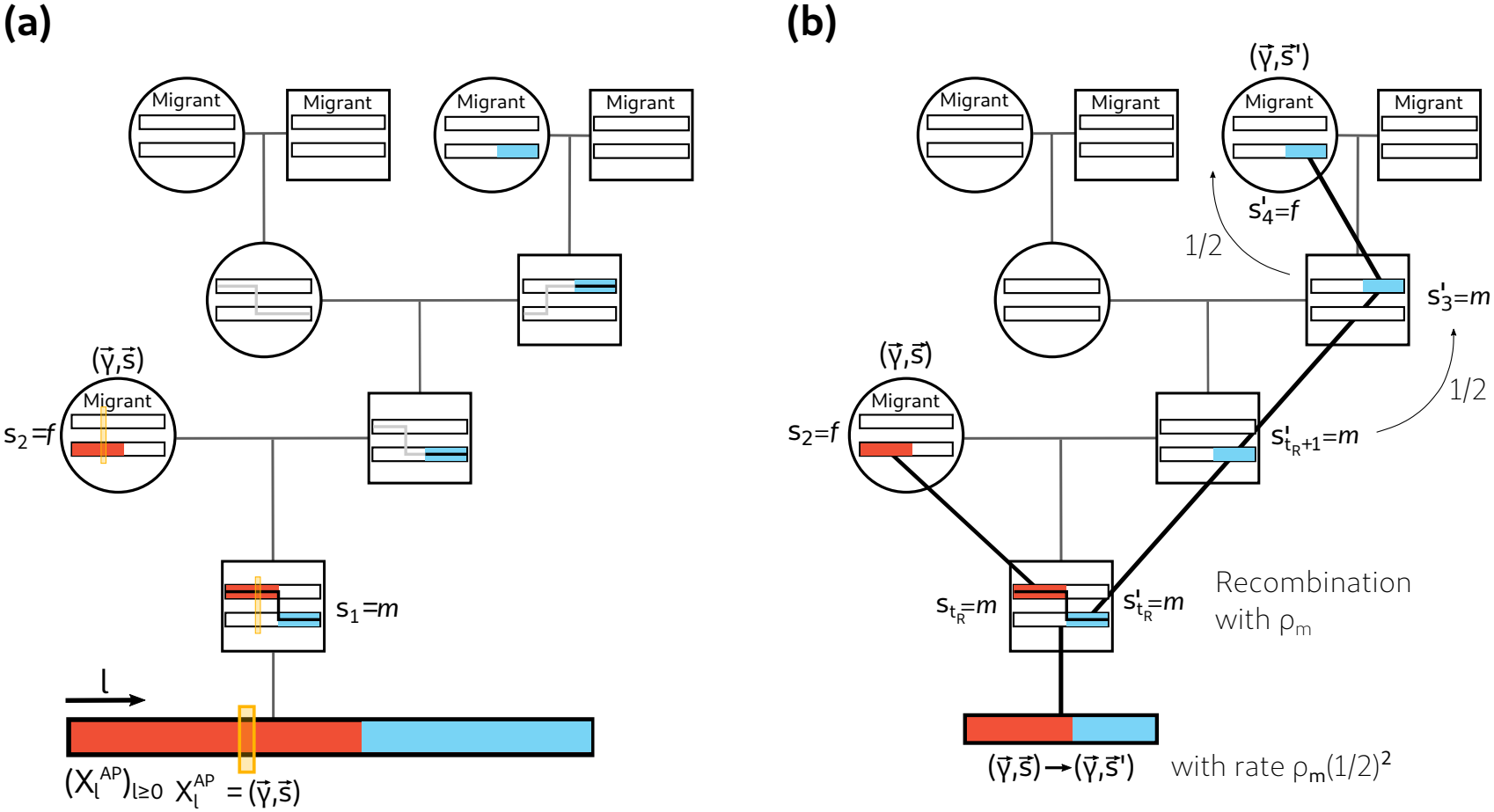
(a) Illustration of the Ancestral-Pedigree (AP) model, a Quotient Markov Chain approximation to the full pedigree model from Figure 1. The process 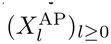 is still Markovian over genomic coordinates, and indexed by the loci *l* ≥ 0. At each *l*, the chain occupies a state 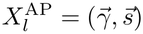 defined by the migration configuration 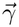 and the *ancestral* meiosis states 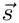: only highlighted ancestral segments are part of the state. (b) Transition from 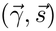 to another state 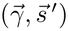 within the same connected subspace.

The AP model also features disconnected components, corresponding to the different migration configurations in the pedigree. Each component can be represented by a vector 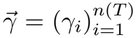, whose entries *γ*_*i*_ ∈ {0, 1, …, *P*} denote the source population of the *i*-th individual, if they are migrant, and *γ*_*i*_ = 0 if they are not. Its length is given by *n*(*T*) = 2^T^ − 1, that is, the number of individuals in the pedigree (recall that we consider the ploid’s half-pedigree starting at *t* = 1). We require that 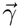 does not assign any individual at generation *T* to the target population. Additionally, 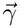 must be consistent with the one-way admixture model, meaning that if an individual is assigned to population *p*, then all their ancestors must also be assigned to population *p*.

The AP state at a locus tells us about the migration configuration 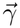 for all pedigree individuals, and the inheritance path 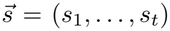 describing the sex of every genetically-contributing ancestor from the proband’s parent to the migrant individual at time *t*. We will use the notation ℓ(·) to denote the length (number of coordinates) of a vector, so 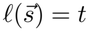.

Figure 3(b) illustrates a transition between a pair of states with matching 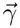. A transition from 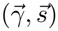 to another state 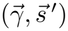 will take place if there is a recombination at generation 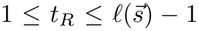. Its corresponding rate will be determined by the sex of the non-migrant ancestor of the ploid at generation *t*_*R*_, and will be denoted by *ρ*_*m*_ if 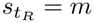 and by *ρ*_*f*_ if 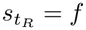. Then, assuming autosomal transmission, the state 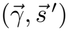 will be occupied with probability 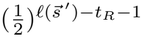 as long as the ploid can reach it through the pedigree, that is, if

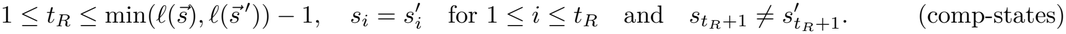

If, for a given pair of states 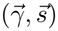 and 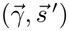, there exists a *t*_*R*_ ≥ 1 such that (comp-states) is satisfied, we will say that both states are *compatible*, meaning that a recombination can mediate a transition between them. The continuous transition rate for 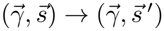 is

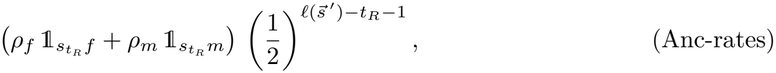

if 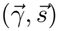 and 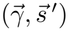 are compatible, and 0 otherwise, where 1_*ij*_ denotes the Kronecker delta and *t*_*R*_ is the generation at which the recombination mediating the transition takes place.

The AP Markovian model is obtained by using the quotient states and transition rates above and assuming the Markov property. This is an approximation: the presence in the pedigree of an unobserved recombination can influence the probability that we visit a particular ancestor downstream. This approximation, common in the SMC, assumes that correlations induced by repeated visits to the same ancestor are relatively modest.

Adapting the AP model to admixture on the X chromosome is straightforward. In that case, the pedigree would remain the same, but transition rules are modified: X chromosomes in males do not recombine and are inherited from the mother. We therefore set *ρ*_*m*_ = 0 and modify the transition probabilities such that a male ancestor has probability one of inheriting from their mother, and zero from their father. If we use *t*_*R*_ to denote the time of the recombination mediating the transition, this yields the continuous rate:

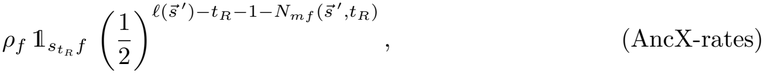

if 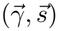 and 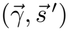 are compatible, and 0 otherwise, where 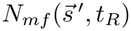 denotes the number of consecutive (*m, f*) coordinates in the vector 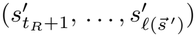. Ancestral states with consecutive males are never accessible in this model, so that we can discard all the male-to-male links in the pedigree, and with it the information about migrant states along these lineages. In other words, we can take a quotient model by merging all Markov components that differ only by inaccessible migrants.

The transition rates (Anc-rates) and (AncX-rates) define a continuous-time Markov chain (CTMC) describing autosomal and X chromosome transmission respectively. Whereas the Pedigree-wide model tracks of the order of 2^T^ transmission decisions, one per meiosis in the pedigree, and thus of the order of 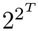 transmission states for each migration configuration, the AP model tracks only the at most *T* decisions along the inheritance path 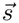, that is, of the order of 2^T^ states per configuration. However, the number of migration configurations 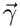, each defining a disconnected component, can still reach 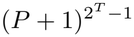, which motivates the next level of approximation.

#### 2.2.2 The Dioecious-Fine (DF) admixture model

In the second simplification step, we aim to build states recording the migration status and transmissions only in individuals who are genetically ancestral to the sample. In other words, states can be obtained from the AP model by ‘forgetting’ the non-ancestral migration status after each recombination. For a given AP state 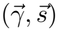, we will denote by 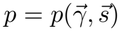 the source population of the ancestral migrant individual. Consequently, we will merge all the 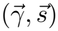 states that share the same tuple 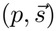 across all configurations 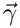. At first glance, this approximation seems more problematic since the migration configuration 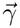 is constant across transitions. As we will see, it is still reasonably accurate if our observations are unlikely to capture multiple visits to the same ancestor. From a computational perspective, this massively reduces the number of states to be considered, and ensures that all states are connected. We refer to this setting as the *Dioecious-Fine (DF)* model.

We will assume that transitions between the new macro-states 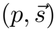 are Markovian. While we obtained this model through abstract quotients of Markov states, a mechanistic, forward-in-time model that reproduces this setting is one where gametes are generated by following a Markovian path in an infinite pool of parental ancestors, with each recombination selecting a different parent. At generation *t* in the past and for every *δ*∈ {*m, f*}, the allele inherited from the type-*δ* parent is drawn from the type-*δ* migrant population *p* with probability 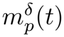. Otherwise, it is sampled from the previous generation by recombining parental haploid genomes. This model, which we refer to as the (sex-specific) Markovian Wright–Fisher (MWF), is illustrated in Figure 4(a). In this model, an individual can have an arbitrarily large number of distinct ancestors at each generation, each of which is independently and randomly chosen to be a migrant or not. This results in an approximation that is equivalent to the SMC [23], and that generalizes the (monoecious) MWF originally presented in [13].

**Figure 4:**
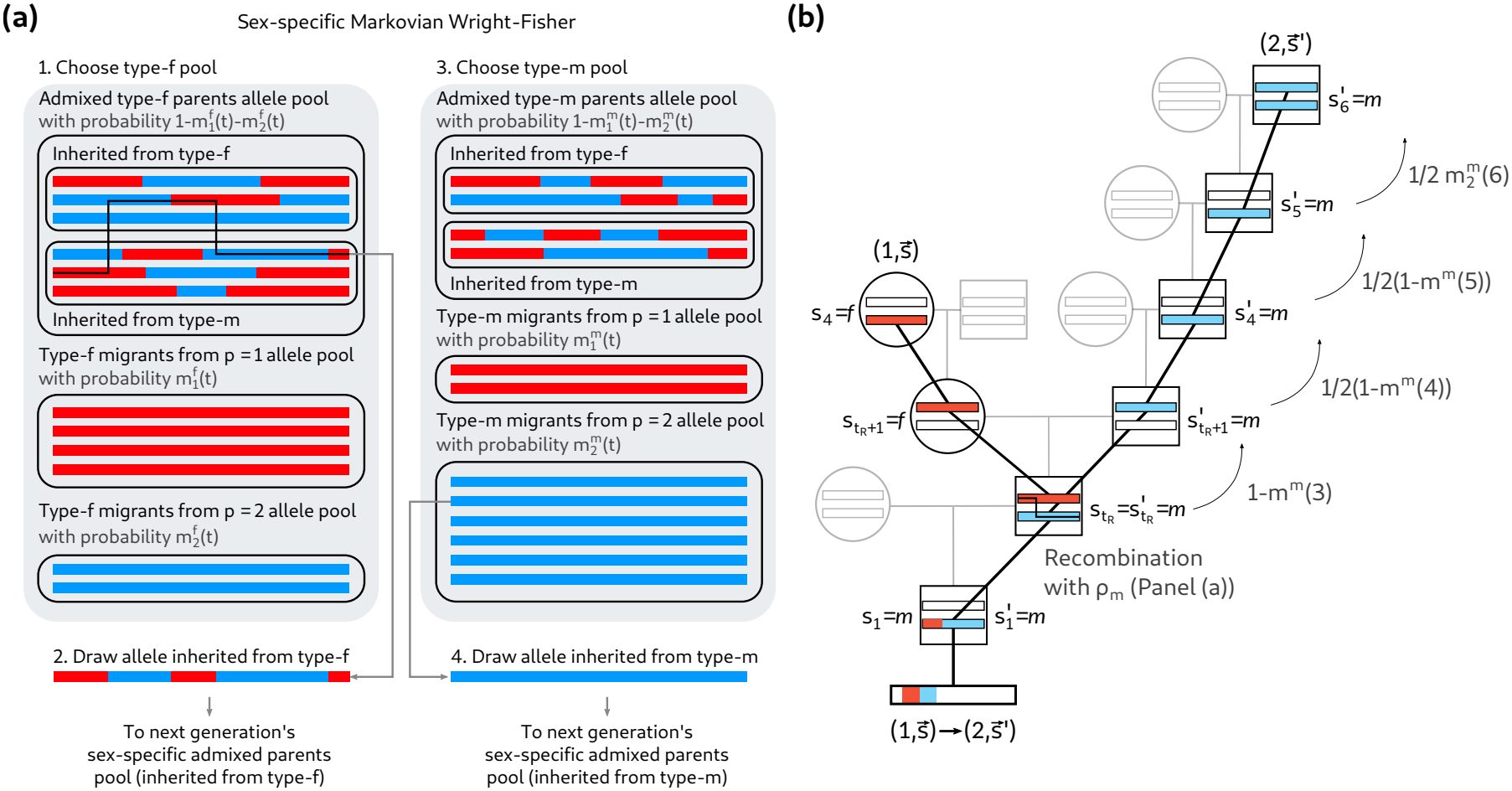
(a): Gamete formation in the sex-specific Markovian Wright–Fisher model, where gametes are generated by following a Markovian path across the sex-specific parental allele pool, or drawn from the type-*δ* migrant populations with fixed probabilities. (b): Schematic representation of a transition 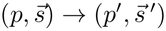 in the DF model.

Because they are inherited independently, we build distinct models for paternally-inherited and maternally-inherited proband ploids, labeled with the hyper-parameter *ξ* ∈ {*m, f*}, respectively. We denote these sub-models by DF(*ξ*). The explicit expression of the state space under DF(*ξ*) is given by the set:

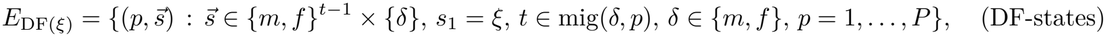

where {*m, f*}^*k*^ denotes the Cartesian product of the set {*m, f*} with itself *k* times, for any positive integer *k*, and mig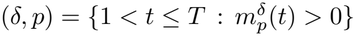. Indeed, the set (DF-states) corresponds to the collection of all individuals in the pedigree with non-zero probability of being migrants.

Under this formulation, the transition probabilities (Anc-rates) illustrated in Figure 3(b) can be adapted as follows. Again, we will say that two states in (DF-states) are *compatible* if (comp-states) is satisfied. For the process to transition from a state 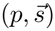 to a compatible state 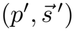 four things need to occur: (*i*) the ancestors of the ploid at generations 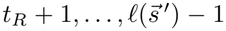 downstream from the recombination have sexes 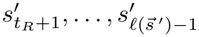 respectively, (*ii*) they are non-migrants, (*iii*) the ancestor of the ploid at generation 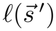 has sex 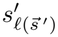 and (*iv*) they are a migrant from population *p*^′^. The probability of each of these events can be easily derived, as illustrated with an example in Figure 4(b). Note that (DF-states) does not include migrations at generation *t* = 1, as these result in disconnected states in the Markov model: no recombination can mediate transitions to or from them. We detail how to account for migrations at the first generation in Appendix G.

If we denote by 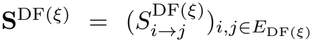 the intensity matrix of the CTMC taking values in (DF-states), the continuous transition rates under DF(*ξ*) are given by:

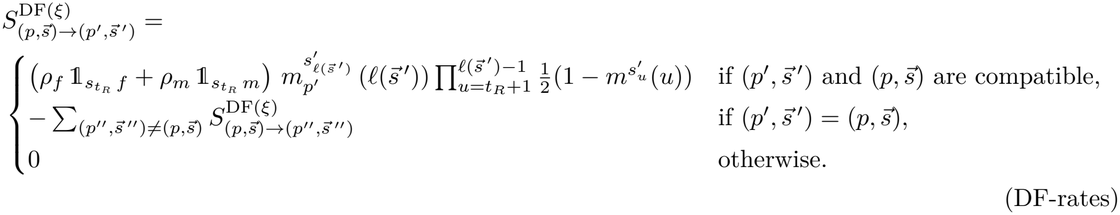

In the previous equations, *t*_*R*_ denotes the generation at which the recombination mediating the transition takes place (see Appendix B.1 for a formal derivation).

Finally, we note that the intensity matrix **S**^DF(ξ)^ can be written as the product of two matrices describing the transition from migrant to recombination breakpoint, and the transition from recombination breakpoint to new migrant [14]. This factorization, presented in Appendix B.1, is useful to efficiently compute **S**^DF(ξ)^ for large state spaces.

The DF model for autosomal admixture can be easily adapted to account for admixture on the X chromosome. To do this, it suffices to adopt the same strategy as the one described in Section 2.2.1, by setting *ρ*_*m*_ = 0 and reweighting the probabilities of drawing type-*δ* individuals at each generation. This yields the X chromosome counterpart of the DF(*ξ*) model, that we denote by DF_X_(*ξ*). Its rigorous formulation is presented in Appendix C.

The second simplification step, which yields the DF model, substantially reduces the number of states. However, as the number of generations increases, the number of distinct states still grows as 2^T^, which can become computationally challenging for large values of *T* . In the following section, we introduce the final approximation step, which defines the *Dioecious-Coarse* (DC) model.

#### 2.2.3 The Dioecious-Coarse (DC) admixture model

The DF model can be further simplified by merging all states that share the same values of 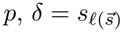, and 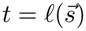. In other words, we can lump together states that share a population of origin, sex, and time of the most recent migrant. This simplification amounts to discarding information about the transmission path and retaining only the identity of the ancestral migrant as the process evolves along the genome. Assuming Markovian transitions between these new macro-states yields the Dioecious-Coarse (DC) model. As in the previous section, we define sub-models DC(*ξ*) for paternally (*ξ* = *m*) and maternally (*ξ* = *f*) inherited ploids.

Keeping the notation of the previous section, the state space of the DC(*ξ*) model is defined as follows:

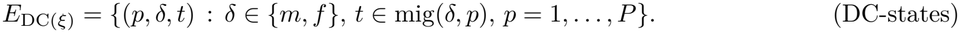

As in the DF(*ξ*) model, migrations at generation *t* = 1 do not define states in (DC-states). We detail how to address them in Appendix G.

Abusing notation, we will write 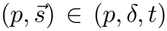 if the state 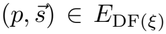 is a *micro-state* of the macro-state (*p, δ, t*) ∈ *E*_DC(*ξ*)_, that is, if 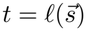 and 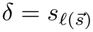. In this setting, a transition between a pair of macro-states can take place if there is a transition between any pair of their respective micro-states. Following the Quotient Markov Chain construction [24], in its continuous-time form, the transition rates in DC(*ξ*) average the rates between micro-states in *E*_DF(*ξ*)_ determined in the previous section, each micro-state being weighted by its stationary probability given its macro-state. If 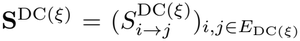 denotes the intensity matrix of the CTMC taking values in (DC-states), its entries are given by

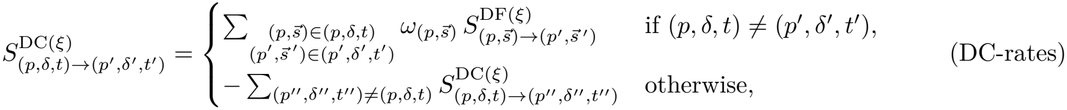

where the weight 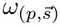, the stationary probability of the micro-state 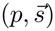 given its macro-state, is

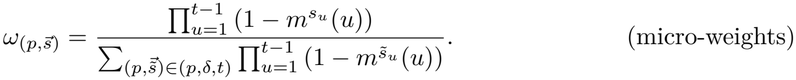

Both (DC-rates) and (micro-weights) are derived in Appendix B.2. There, we also detail how to efficiently write (DC-rates) as a matrix product to ease the computational implementation of the model. In Appendix C, we present the X chromosome counterpart of the DC(*ξ*) model, denoted by DC_X_(*ξ*), derived following the same reasoning as in previous sections.

Figure 2 illustrates the trade-off between accuracy and computational efficiency across the models considered above, as grouping states entails losing information about genetic transmission and migration in the pedigree. We did not consider all the possible ways to group states: a *Monoecious (M)* model similar to that of [13] could further merge male and female migrant states (it is considered in Appendix D). Hybrid models (where the migration configuration includes individuals who are either genetically ancestral, or lived in the very recent past (*T*_*P*_ ≤ *T*)) are presented in Appendix E. By tracking the full migration configuration over the last *T*_*P*_ generations, they reduce the bias of the DF and DC models under recent admixture [20], as shown numerically in Appendix H. Together with the exact treatment of migrations at generation *t* = 1 (Appendix G), which were excluded in `tracts 1.0`, this mitigates the first limitation of `tracts 1.0`, although the Markovian approximation still applies beyond *T*_*P*_ . Hybrid models remain computationally tractable for small *T*_*P*_, and capture some of the long-range correlations along the genome induced by recent migrant ancestors, which the DF and DC models miss.

## 3 Phase-type modeling of tract length distributions

All models introduced in the previous section have a common mathematical form: they are CTMCs where time corresponds to a position along the genome and where each state has a well-defined ancestral value. We are interested in the length of ancestral segments – these correspond to the length of excursions in specific subsets of the Markov state space. Many problems in population genetics take this form, and are usually addressed by custom analytical calculation [13, 27]. Here, we show how to tackle such problems using phase-type formalism.

When the CTMC is connected, as in the Dioecious-Fine, Dioecious-Coarse and Monoecious models, we show that the length of ancestry tracts follows a phase-type distribution. For disconnected state spaces, such as the one defined in the AP model, or the hybrid-pedigree refinements (see Appendix E), the tract length distribution is a phase-type mixture. The corresponding formulation is presented in Appendix F.4. A comparative analysis of the phase-type distributions produced by all the models implemented in `tracts 2.0` is presented in Appendix H.

The strategy to derive the tract length distribution under any CTMC defined on a connected state space is illustrated in Figure 5. In the first step, we choose whether transmission follows an autosomal or sex chromosome model. In the second step, we decide on how finely we model ancestry along the genome. Among the models with a connected state space, `tracts 2.0` implements the Dioecious-Fine, Dioecious-Coarse and Monoecious models. We compute in a third step the transition rates between the corresponding states, derived in the previous section. Finally, in the fourth step, we use phase-type formalism to derive a unified expression for the tract length distribution in finite chromosomes, that we detail below.

**Figure 5:**
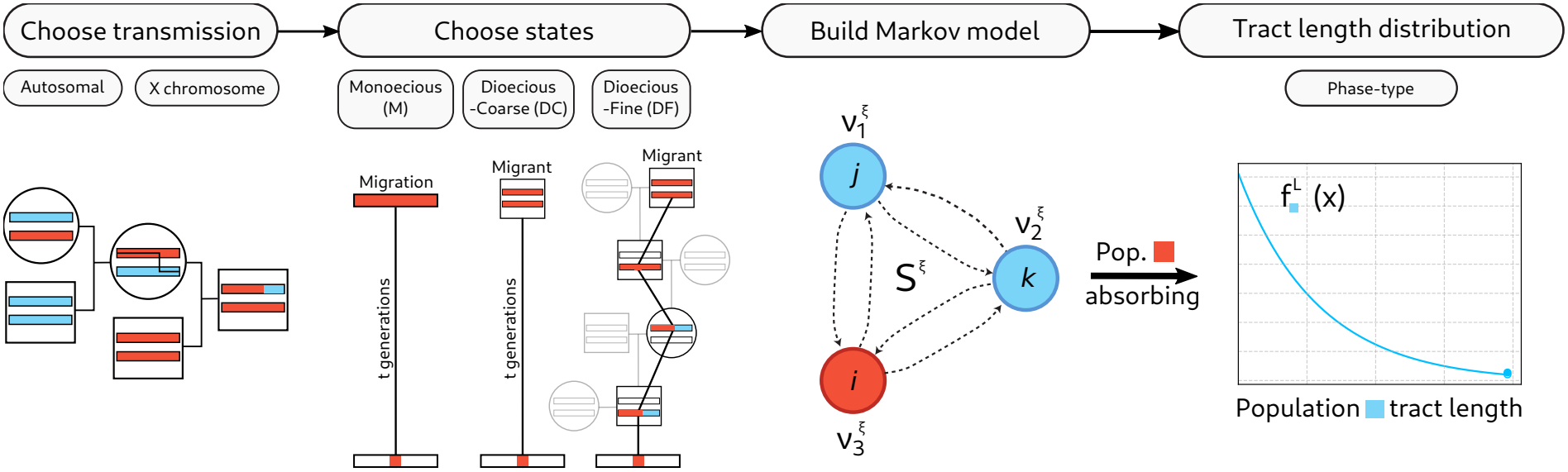
Outline of the mathematical pipeline implemented in `tracts 2.0.` First, the transmission model is chosen and ancestry states are defined with varying levels of approximation. Such states are used to define a Markov model, whose transition rates S^*ξ*^ and stationary distribution ***ν***^*ξ*^ are computed. Finally, the tract length distribution for finite chromosomes is derived using the phase-type formalism.

For *ξ* ∈ {*m, f*}, we will denote by **S**^ξ^ the intensity matrix of the Markov chain, and by *E*_*ξ*_ its corresponding state space. For a migrant population of interest *p* ∈ {1, …, *P*}, let *E*_*ξ,p*_ denote the subspace of states associated to population *p*. Next, 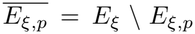 let be the subspace of states associated with all the remaining source populations, where \ denotes the set difference. Then, the distribution of tract lengths for ancestry *p* is the distribution of lengths of non-absorbing excursions in *E*_*ξ,p*_ considering 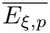as an absorbing (multi-)state.

Let 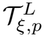 denote the tract length for ancestry *p*, which is a random variable taking values in [0, *L*] ⊂ R for a chromosome of length *L >* 0. For simplicity, let us first assume that *L* = ∞. In that case, 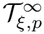 follows the phase-type distribution 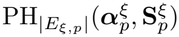, where 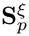 is the submatrix of **S**^ξ^ corresponding to transitions between states in *E*_*ξ,p*_ and |*E*_*ξ,p*_| denotes the number of states in *E*_*ξ,p*_. The initial distribution 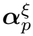 is a vector corresponding to the probabilities of occupying the different states in *E*_*ξ,p*_ when initiating a tract departing from equilibrium. In Appendix F.1, we show how to derive 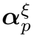 from **S**^ξ^ in detail. As a consequence, the density function of 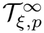 is given by

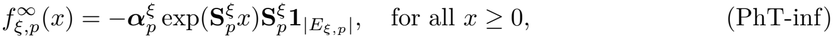

where **1**_|*Eξ,p*|_ is a |*E*_*ξ,p*_|-vector of ones [6, Theorem 3.1.7].

Since data are observed on finite chromosomes, we are interested in the distribution of 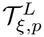 for fixed chromosome length 0 *< L* ≤ ∞. This can be derived by considering the intersection of the infinite chromosome with a finite window of length *L* [13]. In Appendix F.2, we show that the density function of 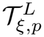 can be expressed as:

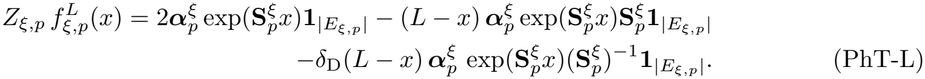

In the previous equation, *δ*_D_ is the Dirac delta function and the normalizing factor is given 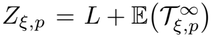, where the expectation has the form:

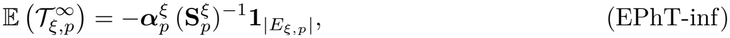

following from [6, Corollary 3.1.18]. Thus, the distribution of excursion lengths can be computed for any CTMC, given its intensity matrix **S**^ξ^. Finally, the densities 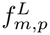 and 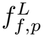 are combined according to the chromosome type and the sex of the proband (Appendix F.3).

## 4 Demographic inference in tracts 2.0

### 4.1 Parametric demographic models

The phase-type formalism introduced in the previous section allows one to derive the autosomal and allosomal tract length distribution from any pair of migration matrices 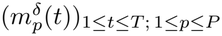, for *δ*∈ {*m, f*}, as defined in Section 2. However, optimizing each matrix coefficient independently leads to overfitting. This can be avoided by considering parametric demographic models D(***θ***) where the female- and male-specific migration matrices are determined by a small set of parameters ***θ***. The idea is to characterize every pair of migration matrices by a set of migration events, each defined by a collection of time, rate and sex-bias parameters. We define the *rate* parameter from source population *p* at generation *t* in the past as the average migration rate:

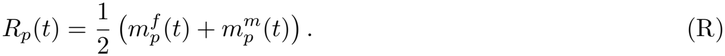

Then, its associated *sex-bias* is given by the departure from the balanced setting 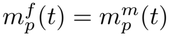:

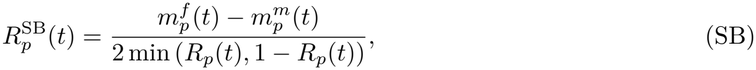

so that the sex-specific migration rates can be directly recovered from the rate and sex-bias parameters as:

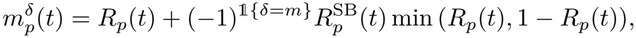

for *δ*∈ {*m, f*}, where 1{·} denotes the indicator function.

A zero sex-bias corresponds to the unbiased setting, and the value 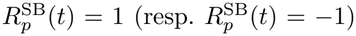 corresponds to the most female-biased (resp. male-biased) migration compatible with the rate *R*_*p*_(*t*): if 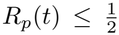, migration is exclusively female (resp. male), 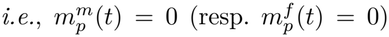, whereas if 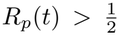, female (resp. male) migration is saturated, 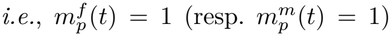. Every demographic model must include a founder event, which induces the following constraints on the rate and sex-bias parameters at generation *T* :

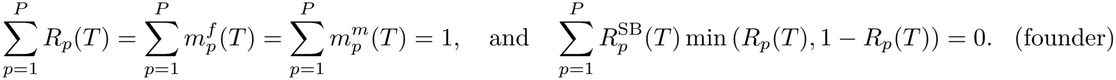

Therefore, only *P* − 1 rate and sex-bias parameters at generation *T* are directly specified for inference, with the remaining parameter being derived from the equations above. We refer to the corresponding population, whose parameters at the founder event are not obtained through optimization but instead derived from the others, as the *implicit population*.

In what follows, we describe the demographic models used in the analyses of Section 5, all of which involve *P* = 3 source populations, labeled EUR, AMR and AFR for *p* = 1, 2, 3, respectively, referring to the continent of residence of ancestors prior to onset of transatlantic colonization. Each model name encodes how each source population contributes to each migration event: *p* denotes a single pulse of migration, *c* denotes continuous migration over a time window, and *x* denotes no contribution. Successive events are separated by underscores and listed from the most ancient to the most recent. A single-pulse event *k* is specified by a time parameter *t*_*k*_ and, for each contributing population *p*, a pair of rate and sex-bias parameters *R*_*p,k*_ = *R*_*p*_(*t*_*k*_) and 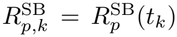, as defined in (R) and (SB), respectively. A continuous-migration event *k*^′^ is specified by two time parameters 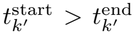, marking the start and end of the migration window, and a pair of rate and sex-bias parameters 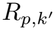 and 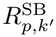 that remain constant over all generations between 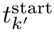 and 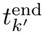.

#### Single pulse (ppp)

In this model, the target population is founded *t*_1_ generations ago by a single pulse of migration from all three source populations, and no further migration takes place afterward. Taking, without loss of generality, *p* = 3 as the implicit population, the model is specified by one time parameter *t*_1_ *>* 0 and two pairs of rate and sex-bias parameters, 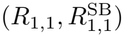 and 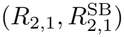. The pair 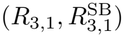 corresponding to the implicit population is derived from (founder).

#### Three pulses (ppx_xxp_pxx)

In the three-pulse model, the target population is founded *t*_1_ generations ago by populations *p* = 1 and *p* = 2. It then receives two further pulses of migrants: one from *p* = 3, *t*_2_ generations ago, and one from *p* = 1, *t*_3_ generations ago, with *t*_1_ *> t*_2_ *> t*_3_ *>* 0. Each pulse has its own rate and sex-bias parameters, so the sex-bias of migration from *p* = 1 can differ between the founding event and the most recent pulse. Taking, without loss of generality, *p* = 2 as the implicit population, the model is specified by the three times *t*_1_, *t*_2_, *t*_3_ and three pairs of rate and sex-bias parameters: 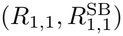for the founding event, 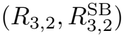 for the pulse at *t*_2_, and 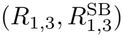 for the pulse at *t*_3_. The pair 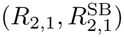 corresponding to the implicit population is derived from (founder).

#### Continuous migration (ccc)

In the continuous migration model, all three source populations contribute migrants at every generation, from the founding of the target population, 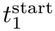 generations ago, until 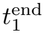 generations ago. Migration from each source population occurs at a constant rate and with a constant sex-bias over this time window. At the founding generation, since no target population exists yet, the contributions of the source populations are rescaled so that they sum to one, separately in males and in females. Because of sex-bias, the scaling factor may differ between males and females: the relative contributions of the source populations are preserved within each sex, but the resulting sex-bias parameters at the founding generation differ from those in subsequent generations. Moreover, since 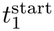 is a continuous parameter whereas migration matrices are defined over discrete generations, the founding event is assigned to generation 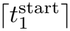, and the migration rates at the following generation are interpolated between the founding values and the continuous migration rates, with weights given by the fractional part of 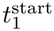. This ensures that the migration matrices, and hence the likelihood, vary continuously with 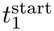, as required by the optimization algorithm. The continuous migration model is therefore specified by two time parameters 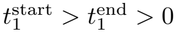 and three pairs of rate and sex-bias parameters,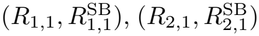 and 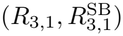. Since (founder) is satisfied by rescaling at the founding generation, no implicit population is needed in this model.

#### Continuous migration with a founding pulse (ccp, cpc and pcc)

This family of models combines the two previous mechanisms. Two of the source populations contribute continuously between 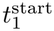and 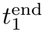, as in the ccc model, whereas the third contributes only through a pulse at the founding of the target population, 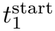 generations ago. The position of the letter *p* in the model name indicates which population contributes through the founding pulse: *p* = 3 in the ccp model, *p* = 2 in the cpc model and *p* = 1 in the pcc model. The founding generation is constructed as in the ccc model: the choice of pulse population only determines which population stops contributing after the founding. Because of the interpolation described for the ccc model, the pulse population contributes not only its founding share but also migrants at rate *R*_*p*,1_ during the generation following the founding, after which its contribution stops. When 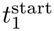 is not an integer, this contribution is spread over the two generations following the founding, with weights given by the fractional part of 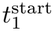. As in the ccc model, no implicit population is defined. The model is therefore specified by two time parameters 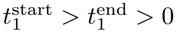 and three pairs of rate and sex-bias parameters,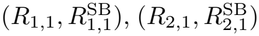 and 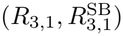, for a total of eight parameters.

### 4.2 Optimization strategies

Given a demographic model *D*(***θ***), the inference process aims at estimating the parameter vector ***θ***^*^ that maximizes the model log-likelihood *ℒ*_*D*_(***θ***) evaluated on the available autosomal and allosomal data. A numerical constrained optimization is performed via the COBYLA algorithm [30], where the feasible region corresponds to the set of well-defined migration matrices with a founder event at generation T . In this section, we provide a general description of the optimization strategy implemented in tracts 2.0. The technical definitions of the log-likelihood functions are provided in Appendix I.1. The parameter fixing features are described in Appendix I.2. Finally, the algorithms used in the optimization pipeline are formally presented in Appendix I.3.

A first strategy to estimate ***θ*** would be to directly maximize *ℒ*_*D*_(***θ***) on all data, choosing the best local maximum among multiple sampled starting parameters. We refer to this approach as the *single-step optimization* (Algorithm 2). Starting parameters are sampled from user-specified intervals (or fixed values), intersected with the feasible region of the problem (Algorithm 1). The user can also specify global parameter bounds to further restrict the default feasible region. This can be useful, for instance, to impose an upper bound on time parameters and thereby avoid unnecessarily long computation times. The single-step optimization can be sufficient if the optimal model does not present a strong sex-bias or if only autosomal data are available. However, jointly considering the autosomal and allosomal likelihoods when the number of X chromosome tracts is substantially lower than its autosomal counterpart may lead to poor estimation of the sex-bias parameters, which are primarily determined by X chromosome admixture. Therefore, we opt to decompose the model log-likelihood into its autosomal and allosomal contributions, 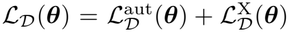, and optimize these components separately to estimate the non-sex-bias and sex-bias parameters, respectively. To that end, let us write ***θ*** = (***θ***_tR_; ***θ***_SB_), where ***θ***_tR_ (resp. ***θ***_SB_) denotes the set of time and rate (resp. sex-bias) parameters of *D*(***θ***). Then, we define the *two-step optimization* as follows: first, we estimate the time and rate parameters as 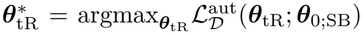, where the sex-bias parameters are held fixed at values ***θ***_0;SB_ derived from their user-specified starting values (***θ***_0;SB_ = **0** by default, see Appendix I.3); then, holding these estimates fixed at their optimal values, we estimate the sex-bias parameters as 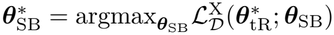. This corresponds to (the default configuration of) Algorithm 3.

However, the two-step optimization should be understood as a heuristic rather than as an ascent method on *ℒ*_*D*_. Step 1 maximizes 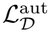 over ***θ***_tR_ with the sex-bias parameters held fixed, and step 2 maximizes 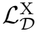 over ***θ***_SB_ with the time and rate parameters held fixed. Neither step maximizes the joint log-likelihood 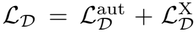 over its own block. Consequently, a two-step pass is not guaranteed to increase *ℒ*_*D*_, and its result need not be a stationary point of *ℒ*_*D*_. Moreover, the step-1 optimum is conditional on the sex-bias values held fixed during that step: once step 2 updates them, the time and rate estimates may no longer be optimal. To mitigate this, we repeat the two-step optimization, each time starting from the latest estimate, until *ℒ*_*D*_ no longer increases by more than a pre-specified tolerance, discarding any repetition that decreases it beyond this tolerance (Algorithm 4). Since each repetition restarts the local optimizer, it can also improve on a previous run that stopped before full convergence, for instance when the maximum number of iterations was reached.

A second difficulty arises at the boundary of the feasible region. Because <monospace>tracts</monospace> uses COBYLA, which handles the feasible region through explicit inequality constraints, the optimization may correctly converge to a sex-bias boundary (*±*1) but then stall at that point. In particular, as the trust region shrinks, COBYLA may be unable to continue moving along the active constraint face toward a point with a higher likelihood, or to move toward a corner where an additional constraint becomes active. To address this issue, we explicitly fix each sex-bias parameter that reaches a boundary and reoptimize the remaining parameters. We repeat this procedure face by face until the likelihood no longer improves or no additional parameter can be fixed, thereby allowing the optimization to progressively explore the boundary of the feasible region and, when appropriate, reach a corner. This corresponds to Algorithm 5. All of the previous steps define the whole optimization strategy implemented in tracts 2.0, which is formalized in Algorithm 6.

## 5 Results

The Quotient Markov Chain approach allowed us to derive, implement, and contrast the different levels of approximation introduced in Section 2 for autosomal data. Overall, the M, DF and DC models yield nearly indistinguishable tract length distributions, unless migration or recombination is strongly sex-biased. For example, consider a population founded 6 generations ago that then receives 10% of migrants at every generation. If neither migration nor recombination is sex-biased, the three models coincide. If all migrants are of the same sex, the expected tract counts under the DF and DC models differ by less than 0.5%, and those under the M model differ from both by about 2%. If the female and male recombination rates also differ by a factor of three, the DF and DC models differ by up to 2%, and the M model differs from both by up to 5% (see Appendix H for a detailed comparison). This justifies the use of the most tractable models in initial parameter optimizations, followed eventually by refinement with slightly more realistic models as needed. For very recent admixture, however, all three models are less accurate: if the population was founded 4 generations ago, their expected tract counts for the founding population differ by 25–29% from those of the Ancestral-Pedigree (AP) model.

In this section, we apply <monospace>tracts</monospace> 2.0 with coarse models to six admixed populations from Phase 3 of the 1000 Genomes Project: ACB, ASW, CLM, MXL, PEL, and PUR, using the local ancestry assignments generated with RFMix [22] as part of the 1000 Genomes Project [33]. We label continental ancestries as AMR (‘American’), AFR (‘African’), and EUR (‘European’), and analyze the 22 autosomes jointly with the X chromosome, accounting for the sex of each sampled individual. Before computing tract length histograms, segments labeled as unknown, centromeric, or miscalled were smoothed over by extending the flanking ancestry tracts up to their midpoint, and, to limit the impact of local ancestry inference errors, tracts shorter than 2 cM were discarded. This exclusion was applied consistently to the data and to the model: since bin counts are modeled as independent Poisson variables, discarding the bins below 2 cM does not bias the contribution of the remaining bins. However, spurious ancestry switches can artificially reduce expected tract lengths, as discussed below for the ASW population. Tract lengths were then binned on a grid of 50 points (Appendix F.3). Throughout this section, the autosomal tract length distribution was computed under the Monoecious (M) model (Appendix D) and the X chromosome distribution under the DC_X_(ξ) model (Appendix C), with equal female and male recombination rates. The M model is cheaper to evaluate than the Dioecious-Coarse (DC) model, which matters because each fit requires many optimizations from different starting points, but it can be biased when migration is strongly sex-biased (Appendix H), as inferred for several populations below. We therefore refitted every model with the DC model for the autosomes, starting from the M optimum. These DC fits are reported in Appendix J.2: they are very similar to the M fits presented in this section, except for the three-pulse model in ASW, so the conclusions below do not depend on the choice of autosomal model.

For each population, we first fitted a single-pulse model (ppp), in which all three ancestries contribute at the founding generation, and then a more complex model chosen to correct the main departures between the observed and predicted tract length distributions: a three-pulse model for ACB and ASW (ppx_xxp_pxx), a continuous-migration model for CLM, and models combining continuous migration with a pulse for MXL (ccp), PEL (pcc) and PUR (cpc) (see Section 4.1). The admixture histories inferred under the best-fitting model of each population are summarized as migration lineage flows, for the autosomes and the X chromosome, in Figure 6 (and in Figure J.9 for the DC fits). Parameters were estimated with the optimization pipeline of tracts 2.0 described in Section 4.2 (Algorithm 6), using the two-step optimization (Algorithm 3). The code and instructions needed to reproduce the examples in this section are available in the example/3pops_sexbiased directory of the tracts 2.0 repository.

**Figure 6:**
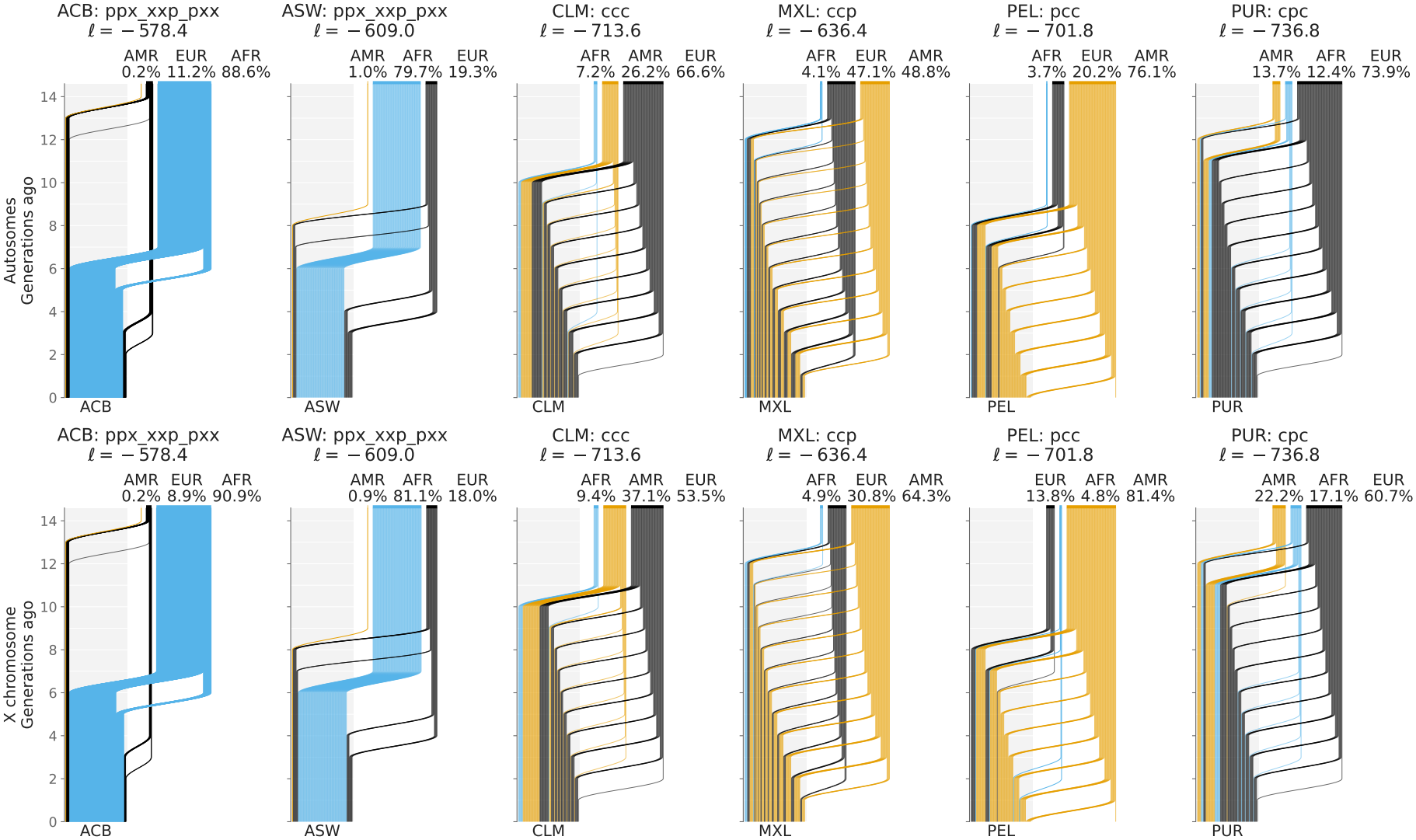
Migration lineage flows inferred for the six populations, under the model with the highest log-likelihood for each population (given in the panel titles), for the autosomes (top row) and the X chromosome (bottom row). In each panel, representative present-day lineages of the target admixed population (left band) are followed back in time, from the present (bottom) to the past (top). At each generation back in time, the expected fraction of lineages leaves the target population for its source population (right bands) and stays there. Lineages are colored by the source population they eventually reach, and the percentages above each panel give the corresponding predicted ancestry proportions. Differences between the two rows reflect sex-biased migration.

### 5.1 African Caribbean in Barbados (ACB)

A single-pulse model fitted to the ACB yielded a log-likelihood of −653, with admixture occurring 5.7 generations ago and a male-biased European component (sex-bias of −0.70; Table J.2). However, this model predicted too few long EUR tracts and too few short AMR tracts (Figure 7(a)). We therefore considered a three-pulse model allowing for earlier AMR and EUR admixture followed by successive AFR and EUR pulses, which improved the log-likelihood to −578. The observed and predicted tract length distributions for both models are presented in Figure 7 for autosomal data and in Figure J.2(a–b) for allosomal data. The three-pulse model inferred parameters are presented in Table 1, and illustrated as migration matrices in Figure J.2(c–d). This model converged to a strong male bias in the EUR contribution and consequently predicted a reduction of EUR ancestry on the X chromosome relative to the autosomes. It correctly predicted the number of tracts of each ancestry on both the X chromosome and the autosomes (Table J.1), but overestimated EUR ancestry on the X chromosome (Table J.3); the model therefore slightly overestimates the average length of EUR tracts on the X chromosome.

**Table 1:** Best-fit parameters for the ACB population, inferred using a three-pulse model (ppx_xxp_pxx) with joint EUR and AMR migration t_1_ generations ago, an AFR pulse at t_2_, and a second EUR pulse at t_3_.

| Pulse 1 |  |  |  |  | Pulse 2 |  |  | Pulse 3 |  |  |  |
| *R*<sub>EUR</sub> | *R*<sub>EUR</sub><sup>SB</sup> | *R*<sub>AMR</sub> | *R*<sub>AMR</sub><sup>SB</sup> | *t*<sub>1</sub> | *R*<sub>AFR</sub> | *R*<sub>AFR</sub><sup>SB</sup> | *t*<sub>2</sub> | *R*<sub>EUR,2</sub> | *R*<sub>EUR,2</sub><sup>SB</sup> | *t*<sub>3</sub> | ℒ<sub>𝒟</sub>(***θ***) |
|---|---|---|---|---|---|---|---|---|---|---|---|
| 0.972 | −0.999 | 0.0279 | 1 | 14 | 0.938 | 0.31 | 6.86 | 0.0545 | −0.999 | 3.8 | −578 |

**Figure 7:**
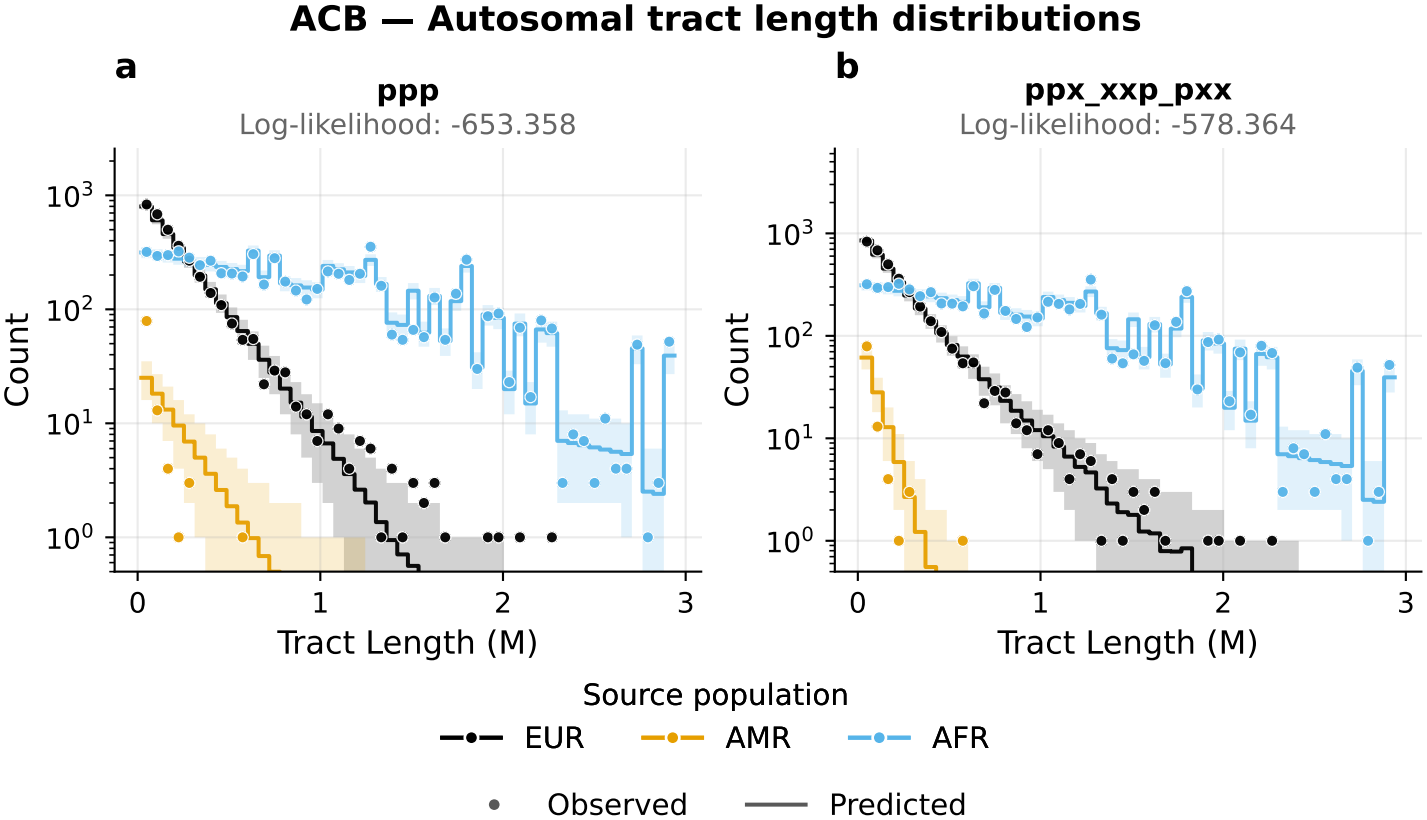
Observed and predicted autosomal tract length distributions for the ACB population, under (a) the single-pulse model (ppp) and (b) the three-pulse model (ppx_xxp_pxx). For each source population, dots show the observed number of ancestry tracts in each length bin, pooled over all individuals and the 22 autosomes. Lines show the expected counts under the maximum-likelihood parameters, and shaded areas the corresponding 95% Poisson prediction intervals.

### 5.2 African Ancestry in Southwest US (ASW)

Of the 66 individuals in the ASW sample, we retained the 61 unrelated ones. A previous analysis highlighted a few ASW individuals with elevated ancestry from the Americas (above 5%) [3]. These individuals also show elevated southern European ancestry relative to northern European ancestry, and relatively limited African ancestry (see Figure S5 in [3]). Such a correlated ancestry pattern suggests either strong population structure within the admixed population or recent immigration from a previously admixed population, neither of which is accounted for by the tracts model. In the United States, elevated ancestry from both the Americas and southern Europe has been documented in individuals who self-identify as both “Black or African American” and “Hispanic” [3]. To reduce violations of the model assumptions, we excluded from the analysis the four individuals with more than 20% inferred ancestry from the Americas: NA19625 (0.21), NA20274 (0.45), NA20299 (0.44) and NA20314 (0.65). The remaining sample can be thought of as approximating a ‘Black non-Hispanic’ demographic group.

The 57 remaining ASW individuals show comparable ancestry proportions along autosomes and the X chromosome (see Table J.3).

A single-pulse model fit to the selected ASW individuals provided a log-likelihood of −658, with a slight underestimation of long European tracts, consistent with [13, 19] (see Figure 8(a)). This single-pulse model features a slight female-bias European gene flow, resulting in an excess predicted EUR ancestry along the X chromosome (0.209) compared to the autosomes (0.187), whereas the real data showed the opposite pattern (0.165 on the X chromosome versus 0.195 on autosomes).

**Figure 8:**
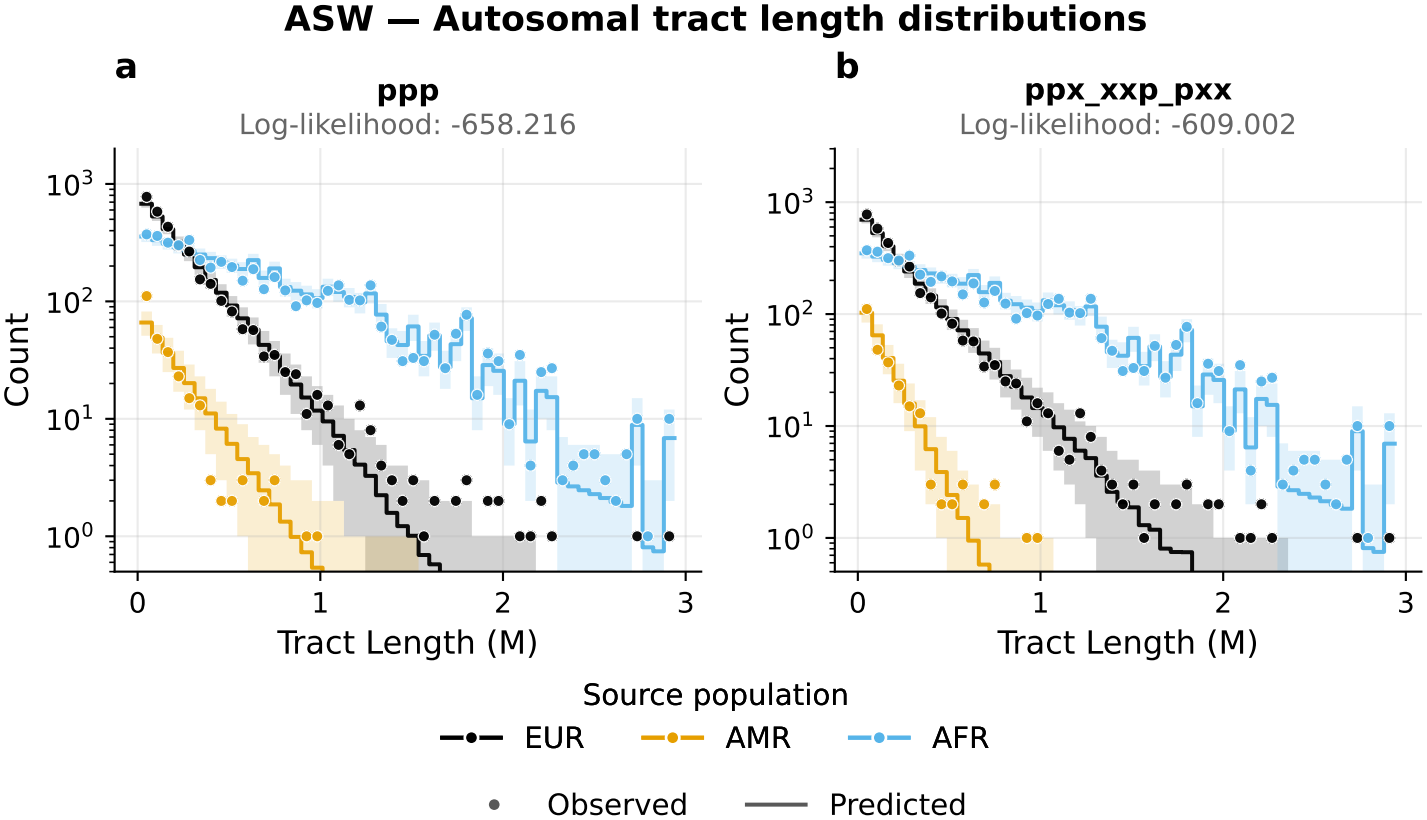
Observed and predicted autosomal tract length distributions for the ASW population, under (a) the single-pulse model (ppp) and (b) the three-pulse model (ppx_xxp_pxx). For each source population, dots show the observed number of ancestry tracts in each length bin, pooled over all individuals and the 22 autosomes. Lines show the expected counts under the maximum-likelihood parameters, and shaded areas the corresponding 95% Poisson prediction intervals.

A three-pulse model, with a founding event involving EUR and AMR followed by successive AFR and EUR pulses, largely resolves this discrepancy, with predicted EUR ancestry of 0.175 on the X and 0.193 on the autosomes. The three-pulse model yielded a log-likelihood of −609. The observed and predicted tract length distributions for both models are displayed in Figure 8 for autosomes and in Figure J.3(a–b) for allosomes. The inferred parameters for the three-pulse model are presented in Table 2, and its corresponding migration matrices are illustrated in Figure J.3(c–d). The ASW three-pulse model is the fit most affected by the choice of autosomal model (Appendix J.2): under the DC model, the founding event is more European (EUR proportion 0.92 instead of 0.86), and the AFR pulse and the second EUR pulse are smaller (0.84 instead of 0.92, and 0.086 instead of 0.13) and more recent (6.3 instead of 7.0, and 3.1 instead of 4.4 generations ago). The sequence of pulses and the direction of every sex-bias are unchanged. The best fit has a sex bias towards EUR females and NAT males, contrary to the typical observations – however, this inference is based on very limited amounts of AMR ancestry (about 1%) along either the X and autosomes.

**Table 2:** Best-fit parameters for the ASW population, inferred using a three-pulse model (ppx_xxp_pxx) with joint EUR and AMR migration t_1_ generations ago, an AFR pulse at t_2_, and a second EUR pulse at t_3_.

| Pulse 1 |  |  |  |  | Pulse 2 |  |  | Pulse 3 |  |  |  |
| *R*<sub>EUR</sub> | *R*<sub>EUR</sub><sup>SB</sup> | *R*<sub>AMR</sub> | *R*<sub>AMR</sub><sup>SB</sup> | *t*<sub>1</sub> | *R*<sub>AFR</sub> | *R*<sub>AFR</sub><sup>SB</sup> | *t*<sub>2</sub> | *R*<sub>EUR,2</sub> | *R*<sub>EUR,2</sub><sup>SB</sup> | *t*<sub>3</sub> | ℒ<sub>𝒟</sub>(***θ***) |
|---|---|---|---|---|---|---|---|---|---|---|---|
| 0.858 | 0.999 | 0.142 | −1 | 8.73 | 0.921 | −0.999 | 7 | 0.129 | −0.999 | 4.43 | −609 |

Estimates of admixture times (Table 2) were considerably more recent than estimates based on overlapping samples [19, 13], but in line with estimates from [3]. This difference can be attributed to differences in local ancestry estimates: [19, 13] used PCAdmix [7], whereas [3] used RFMix, a more extensively validated local ancestry inference tool [22]. Contrasting karyograms for individual NA19700 inferred under PCAdmix (Figure 1 in [13]) with the one obtained using RFMix (Figure J.1), we observe that PCAdmix has an excess of very short ancestry blocks. We interpret these additional short blocks inferred by PCAdmix as likely representing spurious short ancestry mis-assignments.

### 5.3 Colombian in Medellin, Colombia (CLM)

For the CLM population, the single-pulse model yielded a log-likelihood of −904 and underestimated the number of long tracts of all ancestries (Figure 9(a)). The continuous migration model (ccc) improved the log-likelihood to −714. The maximum-likelihood model features a male sex-bias for all ancestries in recent generations (strongest for EUR), and a female sex-bias for AFR and AMR at the founding generation. It provides reasonable agreement with both the autosomal and X chromosome tract length distributions (Figures 9 and J.4(a–b), respectively), as well as with the observed ancestry proportions (Table J.3). The inferred parameters of the continuous model are presented in Table 3, and illustrated as migration matrices in Figure J.4(c–d).

**Table 3:**
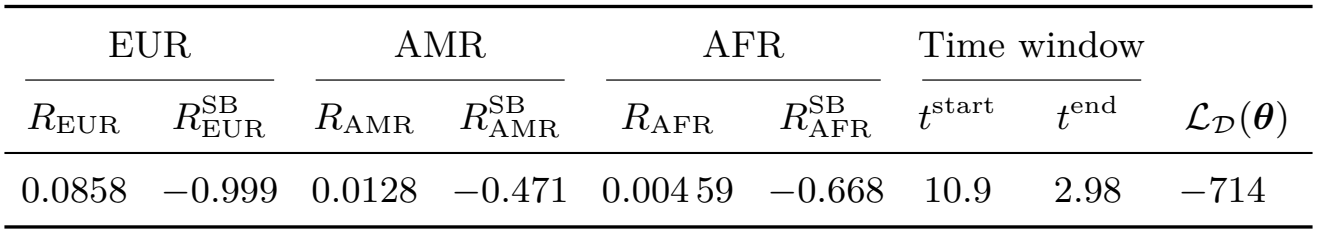
Best-fit parameters for the CLM population, inferred using a continuous-migration model (ccc) in which the three source populations contribute migrants between t^start^ and t^end^ generations ago.

**Figure 9:**
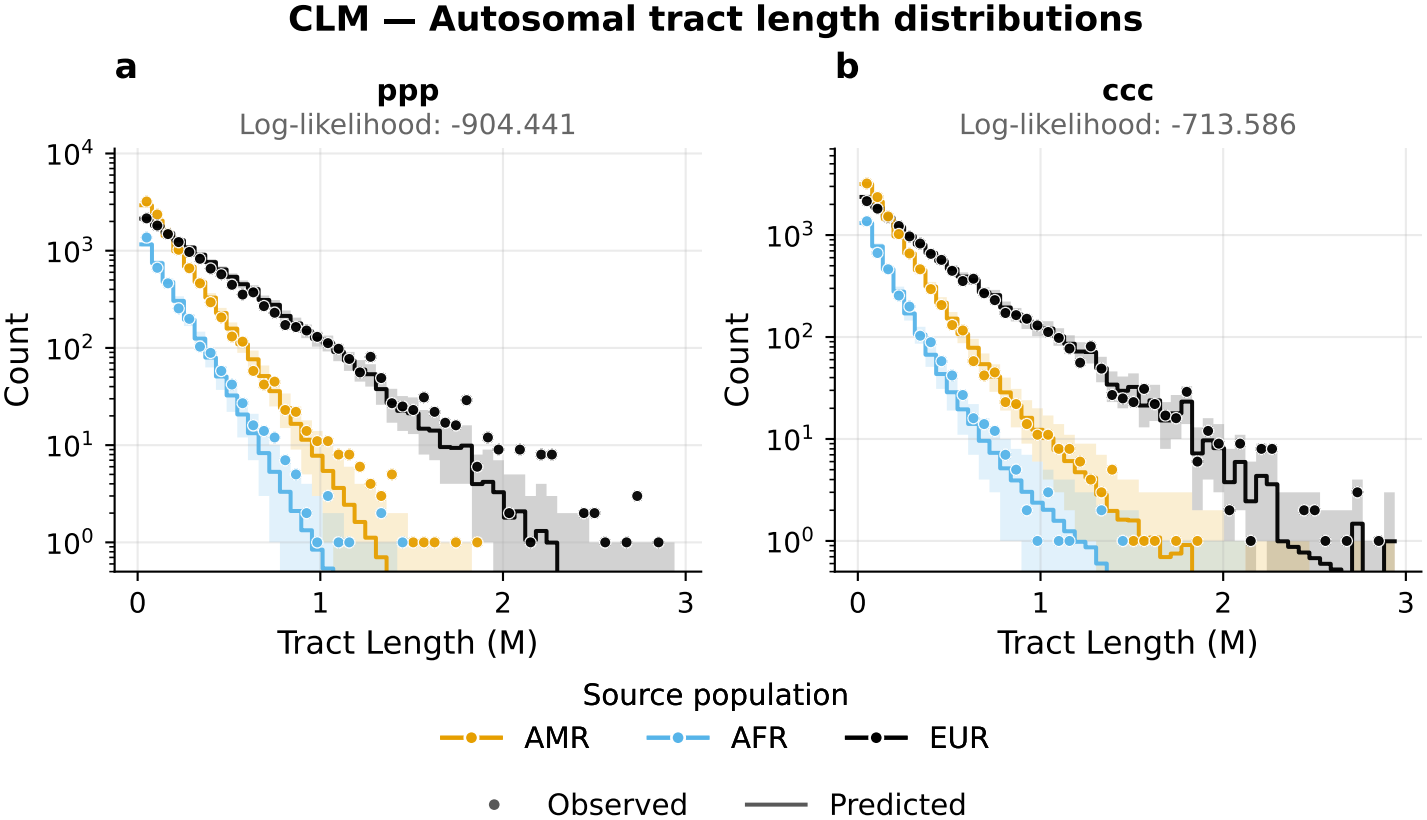
Observed and predicted autosomal tract length distributions for the CLM population, under (a) the single-pulse model (ppp) and (b) the continuous-migration model (ccc). For each source population, dots show the observed number of ancestry tracts in each length bin, pooled over all individuals and the 22 autosomes. Lines show the expected counts under the maximum-likelihood parameters, and shaded areas the corresponding 95% Poisson prediction intervals.

### 5.4 Mexican Ancestry in Los Angeles, California (MXL)

The 64 MXL individuals have predominantly EUR and AMR ancestry (Table J.3). The single-pulse model yielded a log-likelihood of −1198 and underestimated the number of long EUR and AMR tracts (Figure 10(a)). A model with continuous migration from these two source populations and a single AFR pulse (ccp) improved the log-likelihood to −636. The maximum-likelihood model features a very strong male sex-bias for EUR and a very strong female sex-bias for AMR, together with a strong female sex-bias for AFR (see Table 4 and Figure J.5(c–d)). The observed and predicted tract length distributions for both models are presented in Figure 10 (resp. Figure J.5(a–b)) for autosomal (resp. allosomal) data.

**Table 4:** Best-fit parameters for the MXL population, inferred using a continuous-migration with a founding pulse model (ccp), with a founding AFR pulse *t*^start^ generations ago and continuous EUR and AMR migration between *t*^start^ and *t*^end^ generations ago.

| Continuous migration |  |  |  | Founding pulse |  | Time window |  |  |
| *R*<sub>EUR</sub> | *R*<sub>EUR</sub><sup>SB</sup> | *R*<sub>AMR</sub> | *R*<sub>AMR</sub><sup>SB</sup> | *R*<sub>AFR</sub> | *R*<sub>AFR</sub><sup>SB</sup> | *t*<sup>start</sup> | *t*<sup>end</sup> | ℒ<sub>𝒟</sub>(***θ***) |
|---|---|---|---|---|---|---|---|---|
| 0.0771 | −0.988 | 0.0848 | 0.988 | 0.0518 | 0.836 | 13 | 2.54 | −636 |

**Figure 10.**
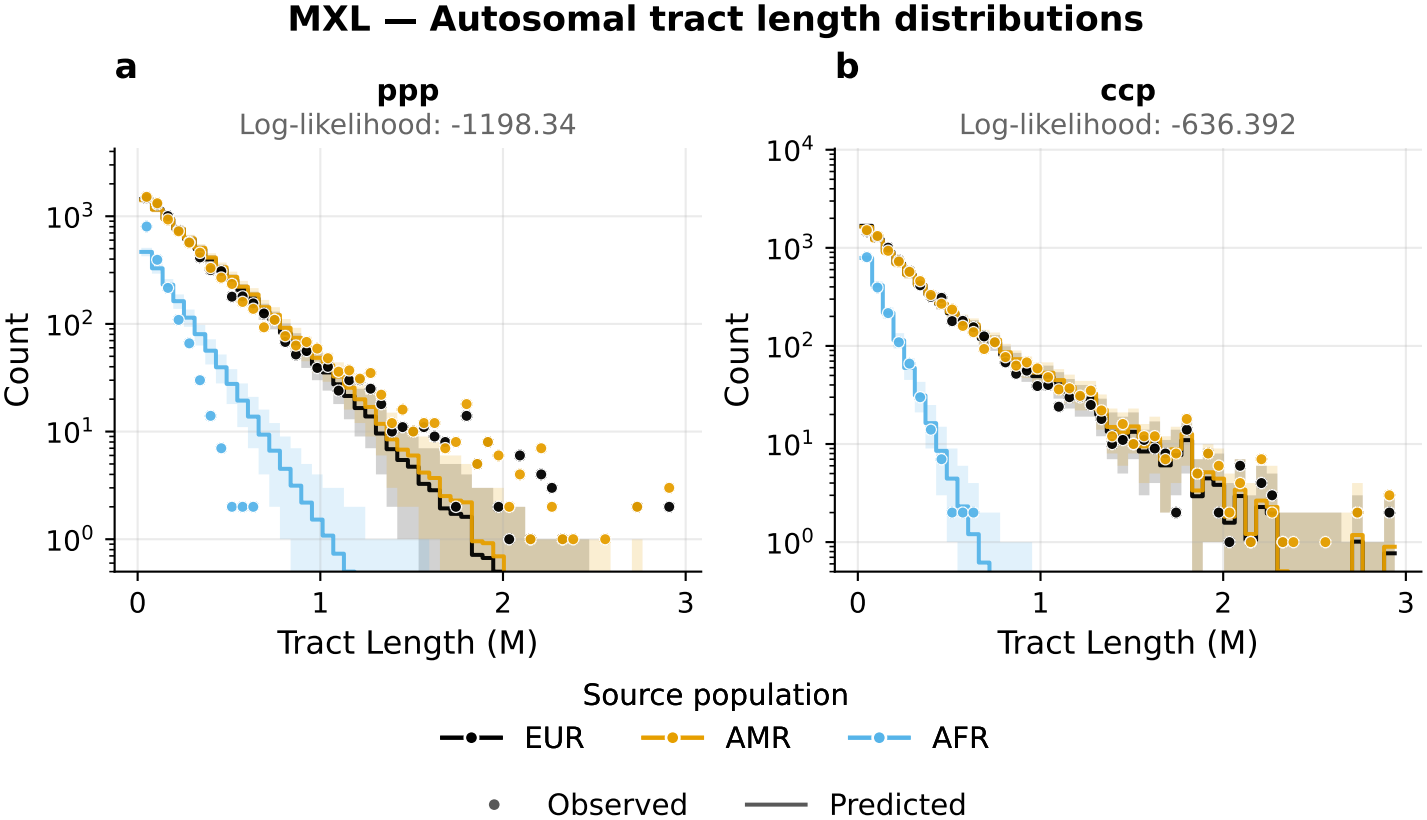
Observed and predicted autosomal tract length distributions for the MXL population, under (a) the single-pulse model (ppp) and (b) the continuous-migration with a founding pulse model (ccp). For each source population, dots show the observed number of ancestry tracts in each length bin, pooled over all individuals and the 22 autosomes. Lines show the expected counts under the maximum-likelihood parameters, and shaded areas the corresponding 95% Poisson prediction intervals.

### 5.5 Peruvian in Lima, Peru (PEL)

For the PEL population, the single-pulse model inferred an admixture time of 7.2 generations ago and a log-likelihood of −946, with strong sex-bias toward EUR males and AFR females, and slightly less strong bias toward AMR females (Table J.2). This model underestimates long tracts of all ancestries (Figure 11(a)). Allowing continuous migrations for AMR and AFR (pcc) improved the log-likelihood to −702 with admixture starting 8.7 generations ago and ongoing from AFR and AMR sources until 1.3 generations ago. The resulting model also showed strong sex-bias toward EUR males and AFR females, and weak sex-bias toward AMR females. The pcc model best-fit parameters are presented in Table 5, and the observed and predicted tract length distributions for both models are presented in Figure 11 (resp. Figure J.6(a–b)) for autosomal (resp. allosomal) data.

**Table 5:** Best-fit parameters for the PEL population, inferred using a continuous-migration with a founding pulse model (pcc), with a founding EUR pulse *t*^start^ generations ago and continuous AMR and AFR migration between *t*^start^ and *t*^end^ generations ago.

| Continuous migration |  |  |  | Founding pulse |  | Time window |  |  |
| *R*<sub>AMR</sub> | *R*<sub>AMR</sub><sup>SB</sup> | *R*<sub>AFR</sub> | *R*<sub>AFR</sub><sup>SB</sup> | *R*<sub>EUR</sub> | *R*<sub>EUR</sub><sup>SB</sup> | *t*<sup>start</sup> | *t*<sup>end</sup> | ℒ<sub>𝒟</sub>(***θ***) |
|---|---|---|---|---|---|---|---|---|
| 0.103 | 0.175 | 0.004 54 | 0.999 | 0.133 | −0.999 | 8.71 | 1.27 | −702 |

**Figure 11.**
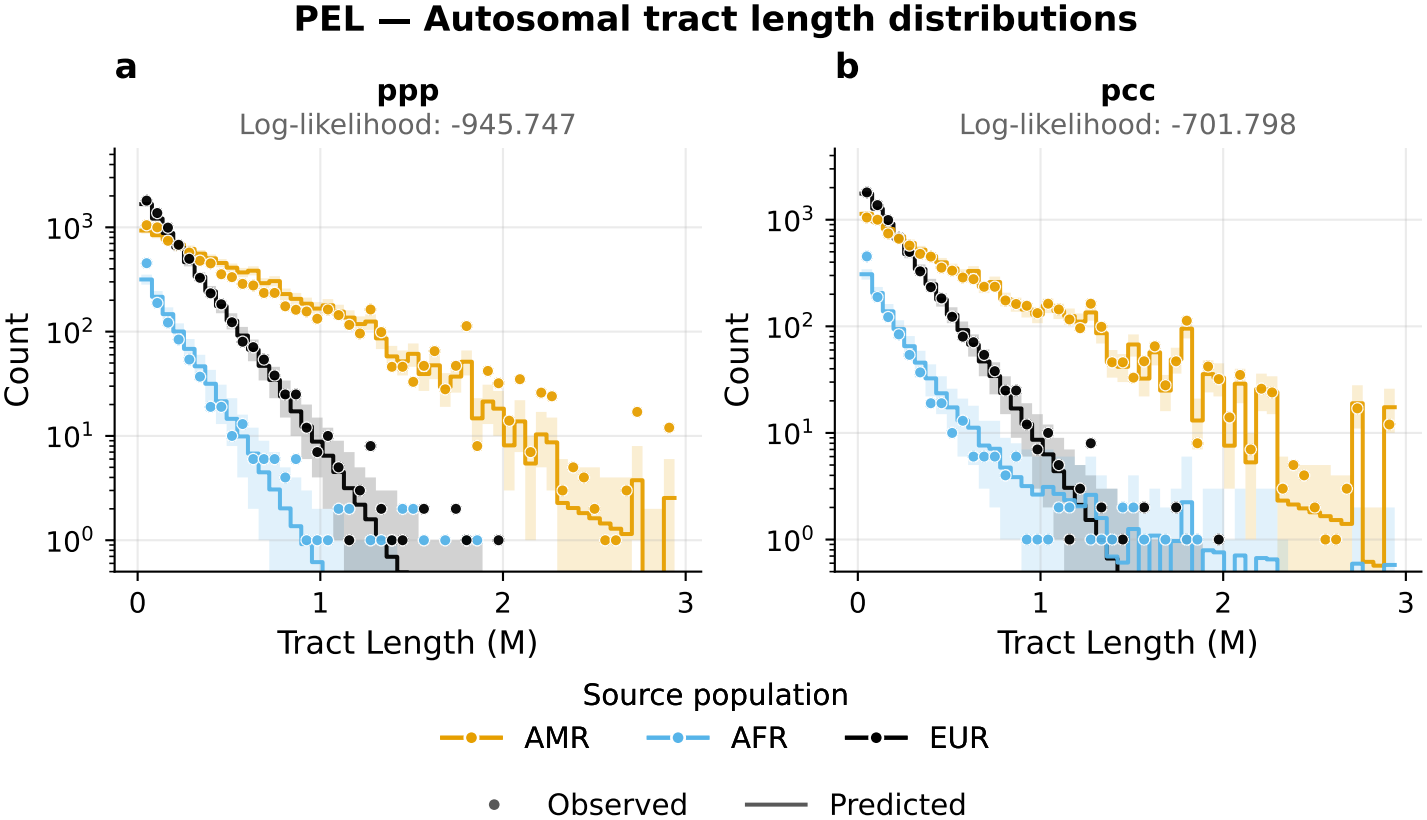
Observed and predicted autosomal tract length distributions for the PEL population, under (a) the single-pulse model (ppp) and (b) the continuous-migration with a founding pulse model (pcc). For each source population, dots show the observed number of ancestry tracts in each length bin, pooled over all individuals and the 22 autosomes. Lines show the expected counts under the maximum-likelihood parameters, and shaded areas the corresponding 95% Poisson prediction intervals.

### 5.6 Puerto Rican in Puerto Rico (PUR)

Finally, for the PUR population, the single-pulse model yielded a log-likelihood of −1129, with admixture occurring 9.9 generations ago and extreme sex-biases: male-biased for EUR (−1) and female-biased for AFR and AMR (+1). The corresponding model parameters are presented in Table J.2. This model underestimated the number of long EUR and AFR tracts (Figure 12(a)). We therefore considered a model with continuous migration from these two source populations and a single AMR pulse (cpc). This model improved the log-likelihood to −737, with continuous EUR and AFR migration between 12.3 and 3.0 generations ago, and an AMR pulse 12.3 generations ago, at the founding of the population (Table 6). As for the CLM, the model parameters indicate male biases for all three ancestries. In the founding generation, there can be no overall sex-bias: the stronger bias parameter for EUR means that the migration matrices are strongly biased towards EUR males and NAT and AFR females. Subsequent generations feature a bias towards AFR and EUR males, and towards females from the target population. The observed and predicted tract length distributions for both models are presented in Figure 12 (resp. Figure J.7(a–b)) for autosomal (resp. allosomal) data.

**Table 6:**
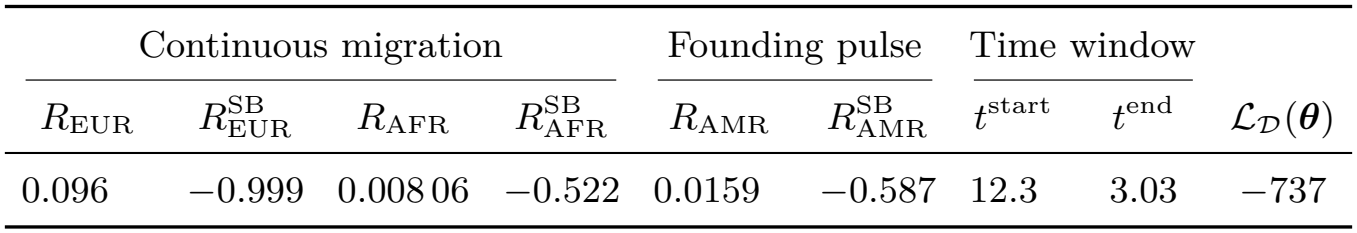
Best-fit parameters for the PUR population, inferred using a continuous-migration with a founding pulse model (cpc), with a founding AMR pulse *t*^start^ generations ago and continuous EUR and AFR migration between *t*^start^ and *t*^end^ generations ago.

**Figure 12.**
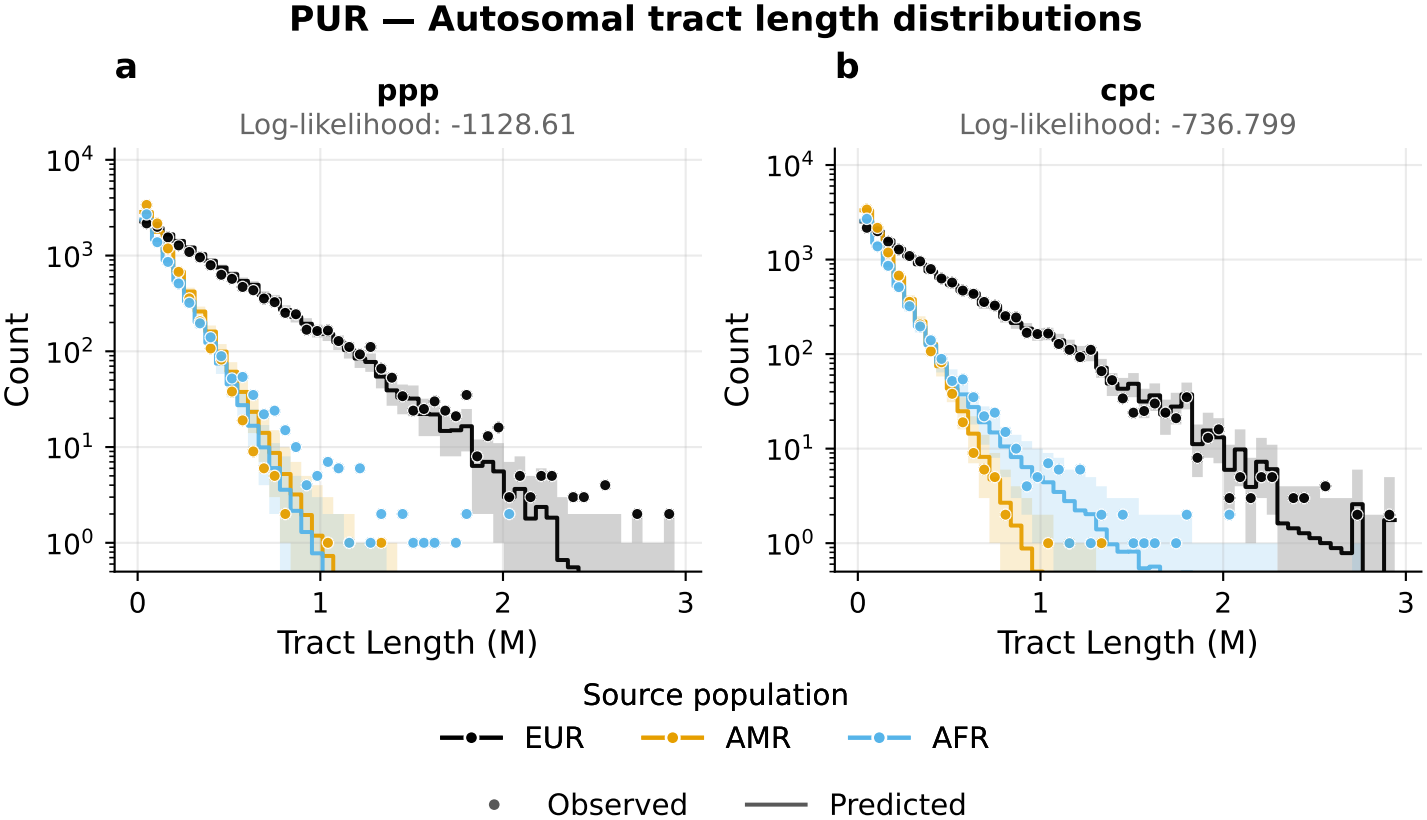
Observed and predicted autosomal tract length distributions for the PUR population, under (a) the single-pulse model (ppp) and (b) the continuous-migration with a founding pulse model (cpc). For each source population, dots show the observed number of ancestry tracts in each length bin, pooled over all individuals and the 22 autosomes. Lines show the expected counts under the maximum-likelihood parameters, and shaded areas the corresponding 95% Poisson prediction intervals.

### 5.7 Computing time

The results on real data were generated in a few hours. Table 7 reports resource used to generate all data analysis results on a single desktop Mac Studio computer with an Apple M4 Max chip and 36 GB of memory (the results reported in the text were obtained by running almost identical code on a linux cluster). The initial optimization and DC refinement took comparable times, and memory usage was modest in all cases. Variation in CPU usage is determined by the number of iterations needed (more complex models generally need more evaluations), by the depth of the model in generations (models with continuous ancestry tend to reach further back in time, requiring more states and therefore larger transition matrices), and by the type of model used (the DC model is more computationally intensive per iteration than the M model).

**Table 7:** Computational cost of each fit presented in the Results section, measured with /usr/bin/time -l on macOS: CPU time (user + system) for the M and DC fits, and peak memory (maximum resident set size, larger of the two runs).

|  |  | CPU time (min) |  |  |
| Population | Model | M fit | DC fit | Peak memory (GB) |
|---|---|---|---|---|
| ACB | Single pulse (ppp) | 9.1 | 5.1 | 0.41 |
|  | Three pulses (ppx_xxp_pxx) | 148.1 | 145.2 | 0.74 |
| ASW | Single pulse (ppp) | 13.5 | 2.1 | 0.40 |
|  | Three pulses (ppx_xxp_pxx) | 30.3 | 12.9 | 0.39 |
| CLM | Single pulse (ppp) | 3.9 | 1.3 | 0.44 |
|  | Continuous migration (ccc) | 140.9 | 43.8 | 0.45 |
| MXL | Single pulse (ppp) | 41.8 | 2.0 | 0.41 |
|  | Continuous with founding pulse (ccp) | 31.5 | 59.1 | 0.62 |
| PEL | Single pulse (ppp) | 16.6 | 1.4 | 0.44 |
|  | Continuous with founding pulse (pcc) | 58.4 | 17.7 | 0.41 |
| PUR | Single pulse (ppp) | 12.9 | 2.3 | 0.41 |
|  | Continuous with founding pulse (cpc) | 259.3 | 96.9 | 0.66 |

## 6 Software

We have implemented `tracts 2.0` as a Python library, available at https://github.com/gravelLab/tracts/, together with documentation at https://gravellab.github.io/tracts/.

## 7 Discussion

In population genetic studies, sex-biased gene flow is often studied by contrasting ancestry proportions on the X and autosomes, typically assuming a single pulse of admixture [9, 21]. In [10], the authors highlighted limitations of this assumption under more complex migration scenarios, suggesting that statistics such as ancestry tract lengths could help resolve time dependence. However, existing predictions for these statistics were only available under sex-averaged models. We were interested in a unified model of admixture along the genome capturing both ongoing migration and sex-bias patterns. To do so, we generalized the `tracts` software.

On the software engineering side, model specification in `tracts 2.0` now uses a parameterized Demes-like YAML file. While Demes has become a standard to specify known demographic models [12], different inference programs use different approaches to encode unknown parameters. `In tracts 2.0`, parameterized models are specified simply by using variable names in place of numerical values in a Demes-like model. A separate driver YAML file specifies the variables to be optimized and other details of the optimization process (such as the location of the input files, parameter starting values and allowed ranges, and the optimization strategy). This provides a more reproducible and portable pipeline [31] than, e.g., `tracts 1.0`, which required the user to hand-code a demographic model in Python. We also took advantage of the code rewrite to improve documentation, unit testing, and optimization routines.

On the theoretical side, we generalize the local ancestry model of [13]. The original `tracts` model assumed Markovian transitions between states defined by the time of the last migration event and the population of origin. This is equivalent to the Sequentially Markov Coalescent [23] if lineages are traced back only to the last migration event. In this work, we generalized the model to sex-biased migration and X chromosome admixture, which required a more complex state space that tracks the sex of ancestors. This generalization is presented as a family of successive approximations to the Pedigree-wide model, each simplification step corresponding to a set of biological assumptions. When only autosomal data are considered and sex-bias is weak, the standard Monoecious approximation, implemented in `tracts 1.0` [13], performs well. The Monoecious model, however, is inadequate for X chromosome analysis and is slightly biased under strongly sex-biased admixture (see Appendix H). In practice, a computationally efficient strategy is to fit the Monoecious model first, and then to refine the fit under the Dioecious-Coarse model starting from the Monoecious optimum. In our application, this refinement did not substantially change the inferred demographic histories on autosomal data, but it did enable us to account for X chromosome data. All Dioecious models and their hybrid-pedigree refinements are implemented in `tracts` 2.0.

Phase-type formalism was critical in developing the model predictions. Phase-type distributions describe properties of excursions of a Markov process before absorption. In the context of admixture, they describe the length of ancestry tracts, seen as excursions in ancestral states sharing an ancestry. Phase-type distributions were only recently introduced to population genetics, where they have been used to study coalescent models as Markov processes backward in time [17, 16]. Here, we apply them to Markov transitions along the genome. Although we focused on ancestry tracts, other properties of ancestral recombination graphs that can be expressed as excursions in a Markov state space, such as identity by descent, clade persistence, or incomplete lineage sorting, would likely also benefit from this approach.

We have used `tracts 2.0` to infer the sex-biased admixture histories of six populations from the 1000 Genomes Project. Autosomal results broadly recapitulated previous work, with ongoing or multi-pulse admixture models outperforming single-pulse models. The incorporation of X chromosomes revealed sex-biased patterns broadly in line with previous work [9, 26, 8, 32], with European ancestry tending to be overrepresented among male contributors. For the Colombian sample (CLM), the best-fitting model featured a founding generation with a male bias among EUR contributors and a female bias among AFR and AMR contributors, followed by male-biased gene flow from all three source populations. This implies that females from the population receiving male gene flow were more likely than males to reproduce – a pattern having to do with overall biased sex ratios rather than admixture per se. In terms of the tracts coalescent models, X chromosomes present in the population were more likely to derive from the earlier waves of migration, and had slightly more time to recombine than under a single-pulse model. In all populations and ancestries, the mean time-to-gene-flow of the X chromosome was equal to or older than the autosomal time. The difference was never more than about one generation, and was most pronounced in the ACB, ASW, CLM and PUR ‘EUR’ ancestry segments, reflecting later inferred male-biased gene flow in these populations, and in the PUR and CLM ‘AFR’ ancestry component, reflecting inferred subsequent male-biased gene flow. Only the CLM showed older time-to-gene-flow along ‘AMR’ segments.

The X chromosome data available in the 1000 Genomes Project are limited, and the model likelihood was largely dominated by the autosomes. Under joint fitting, sex-bias parameters were sometimes driven to extreme values to improve the fit to the autosomal data, at the cost of a poor fit to the X chromosome data. We used a two-step optimization procedure to overcome this issue (Appendix I), but inference of sex-bias parameters remains sensitive to the overall model specification. More generally, optimization in these highly parameterized models proved challenging in practice: the optimizer often got stuck in local optima, frequently on the boundary of the parameter space (e.g., sex-bias parameters close to ±1). For the more complex models, multiple optimizations from different starting points, sometimes hundreds of restarts, were required to reliably find an optimum. Despite these challenges, the entire data analysis pipeline presented in this paper, from data download and processing to inference and plot generation, ran in a few hours on a desktop computer (see Table 7), and is available as an example application in the `tracts` repository.

Three further limitations of the model are worth highlighting. First, the Dioecious-Fine Markovian assumption itself is an approximation [20], and under recent admixture, observed tract lengths may depart from the model’s predictions. The hybrid-pedigree refinement (Figures H.3 and H.4) and the exact treatment of first-generation migrants mitigate this bias, but do not remove it, since the approximation still applies beyond the most recent generations. Second, `tracts` assumes random mating within the target population. This is a coarse approximation, and departures from it lead to model misspecification. In principle, phase-type models could capture tract lengths in a structured population, but we did not find a way to do so while maintaining tractability. Finally, the computation time of the sex-specific models grows rapidly with the number of generations since the onset of admixture, and becomes prohibitive in the current implementation when admixture began more than 15 generations ago. Despite these limitations, `tracts 2.0` substantially broadens the range of demographic scenarios that can be inferred from local ancestry data. In particular, incorporating the X chromosome makes it possible to infer sex-biased admixture histories, yielding a more realistic picture of admixture than sex-averaged models.

## Acknowledgements

We thank Asger Hobolth and Santiago Medina-Muñoz for useful conversations. This research was supported by the Canadian Institute for Health Research (CIHR; https://cihr-irsc.gc.ca/e/193.html) project grant 437576, Natural Sciences and Engineering Research Council of Canada (NSERC; https://www.nserc-crsng.gc.ca/) grant RGPIN-2017-04816, the Canada Research Chair program (https://www.chairs-chaires.gc.ca/home-accueil-eng.aspx), the Canada Foundation for Innovation (https://www.innovation.ca/) and the Allocation d’Installation Scientifique (AIS 2025) from Rennes Métropole (https://numerique-recherche.metropole.rennes.fr/fiches-dinformations/les-aides-a-la-recherche/).

## Data availability

This study did not generate new data. All analyses use the local ancestry calls inferred with RFMix by the 1000 Genomes Project for the six admixed Phase 3 populations ACB, ASW, CLM, MXL, PEL and PUR [33], which are publicly available at https://ftp.1000genomes.ebi.ac.uk/vol1/ftp/technical/working/20140818_ancestry_deconvolution/. Sample sex and population labels were taken from the Phase 3 sample panel (`integrated_call_samples_v3.20130502.ALL.panel`) and related individuals were identified from `20140625_related_individuals.txt`, both available at https://ftp.1000genomes.ebi.ac.uk/vol1/ftp/release/20130502/. For each population, the identifiers of the individuals included in the analyses, and of the males among them, are listed in the driver files `<POP>/<POP>_<model>.yaml` of the `example/3pops_sexbiased` directory of the `tracts 2.0` repository (see below).

The methods are implemented in `tracts 2.0`, a Python library distributed under the GNU General Public License v2.0 at https://github.com/gravelLab/tracts/, with documentation at https://gravellab.github.io/tracts/. The version used in this work is release `v2.0.0` (https://github.com/gravelLab/tracts/tree/v2.0.0). The example/3pops_sexbiased directory of this release contains the scripts to download the data, the demographic models, the driver files and the scripts to reproduce all results, tables and figures of Section 5 and Appendix J. The `example/model_comparison` directory contains the script to reproduce the model comparison of Appendix H.

## A The Pedigree-wide admixture model

The Pedigree-wide (PW) admixture model can be formalized as a continuous-time Markov chain (CTMC) evolving along genomic coordinates. At each locus *l* ≥ 0, the process, denoted by 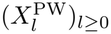, occupies a state defined by the combination of all copying states at each transmission event, along with the configuration of migrants within the pedigree (Figure A.1(a)). Since migration statuses are unknown, all possible migrant configurations must be considered simultaneously, resulting in a disconnected state space in which each subspace corresponds to a distinct configuration of migrants in the pedigree.

As described in Section 2.2.1, we represent a migration configuration by a vector 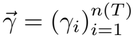, whose entries *γ*_*i*_ ∈ {0, 1 …, *P*} indicate the source population of the *i*-th individual, if they are migrant, and *γ*_*i*_ = 0 if they belong to the target population. The length of this vector is given by the number of individuals in the pedigree *n*(*T*) = 2^T^ − 1. We require that no individual at generation *T* is assigned to the target population. Furthermore, 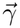 must be consistent with the pedigree structure: if an individual is assigned to population *p*, then all of their ancestors must also be assigned to population *p*. We also consider 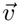 to be the binary transmission decisions of all meioses in the pedigree: at a given locus, *v*_*i*_ ∈ {*m, f*} indicates the sex of the parent from whom the *i*-th individual inherited the allele that they transmit, that is, which of their two ploids is copied at that locus. Since the ancestors of migrants are not modeled, we set *v*_*i*_ = *δ*(*i*) for every migrant individual (*γ*_*i*_ ≠ 0), where *δ*(*i*) ∈ {*m, f*} is the sex of the *i*-th individual in the pedigree. Consequently, the Pedigree-wide state space can be represented as the set

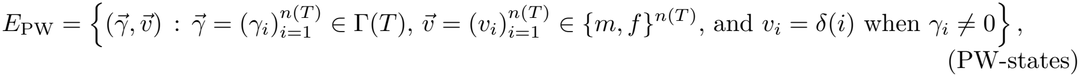

where Γ(*T*) is the set of all possible migrant configurations in a pedigree up to *T* generations, and {*m, f*}^*n*(*T*)^ denotes the Cartesian product of the set {*m, f*} with itself *n*(*T*) times. In other words, 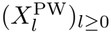 can be conceived as the Cartesian product of all the independent CTMC describing meioses and a collection of single-state CTMCs describing the migration configuration in the pedigree.

A visual representation of the states in (PW-states) and the transitions between them is shown in Figure A.1(b). Note that a transition between two states 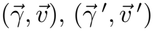 in (PW-states) can occur only if the states differ exclusively in the copying state of a non-migrant individual, that is, if

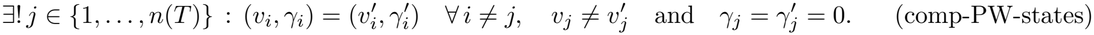

If (comp-PW-states) is satisfied, we will say that both states 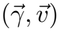 and 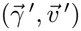 are *compatible*. In that case, the transition will be mediated by a recombination event in the *j*-th individual, with sex denoted by *δ*(*j*). Consequently, the continuous transition rate between two states in (PW-states) is given by

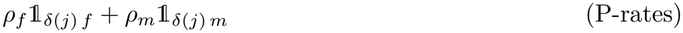

if both states are compatible, and 0 otherwise, where *ρ*_*f*_, *ρ*_*m*_ are the sex-specific recombination rates.

**Figure A.1:**
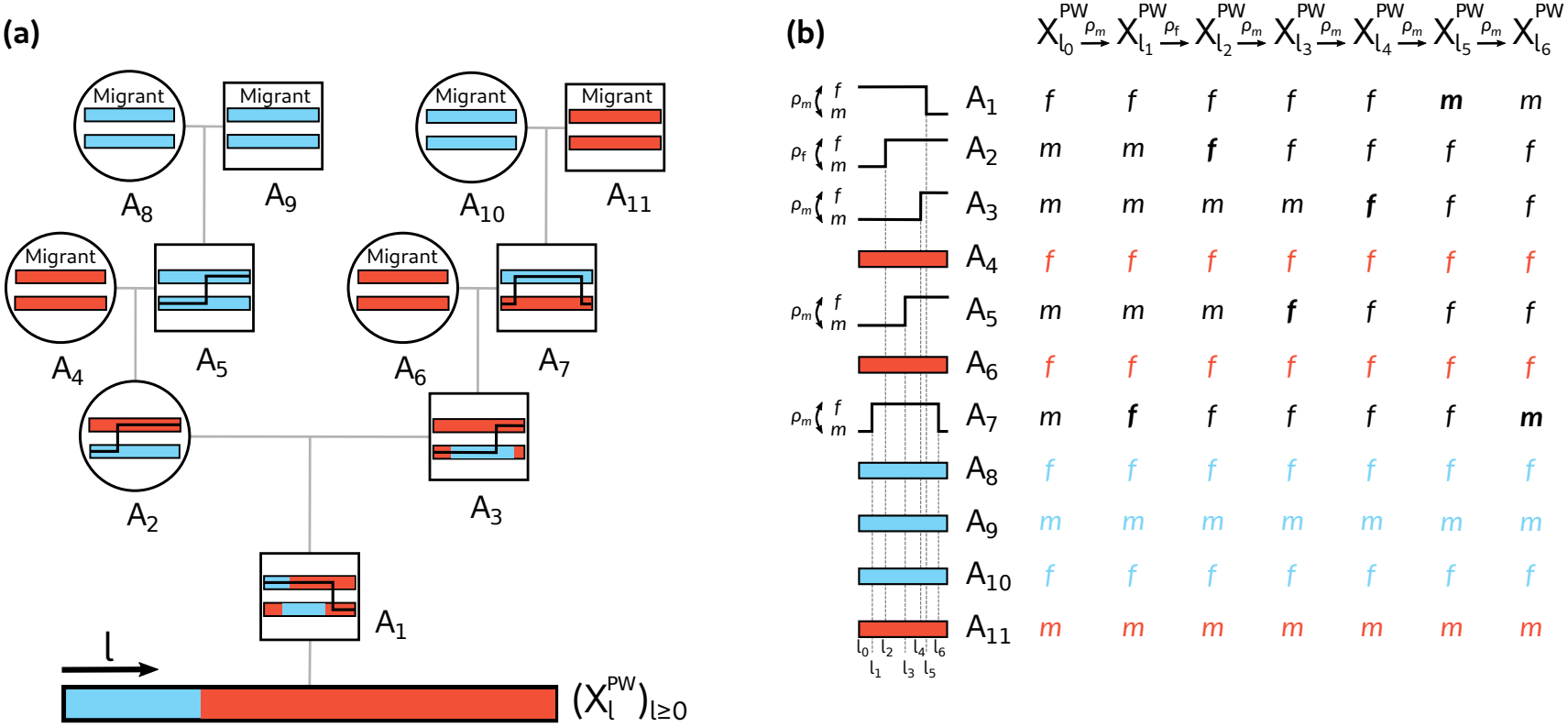
(a) Illustration of the CTMC defined by the Pedigree-wide admixture model. (b) The path traversed by the process 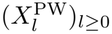 through the states in (PW-states) that corresponds to the ancestry tract shown in panel (a).

## B Derivation of intensity matrices for the DF and DC admixture models

### B.1 Transition rates in the DF(*ξ*) model

#### B.1.1 *Proof of* (DF-rates)

Let 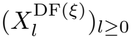 denote the CTMC taking values in (DF-states) and 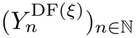 its embedded Markov chain. We start by computing the discrete transition probabilities of 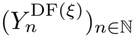. For any 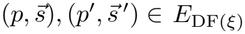, let *T*_*R*_ be the time of the recombination event mediating the transition 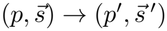, which is a random variable taking values in 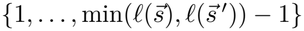. Then, we first have

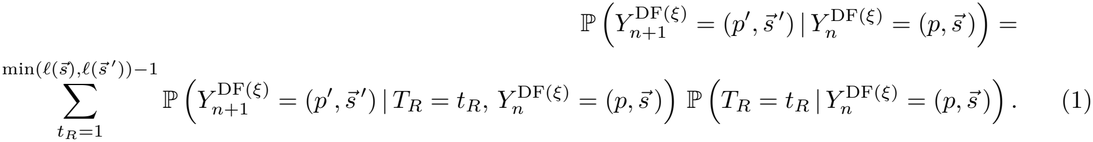

The first term of the sum in (1) is the probability that the locus downstream of the recombination has non-migrant ancestors within generations 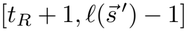 and was introduced by a type-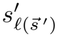 migrant ancestor from population *p*^′^ at generation 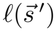 in the past. As we are conditioning on the value of 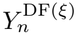, the states 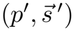 and 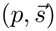 need to be compatible, that is, satisfy (comp-states) (recall also Figure 4). For every 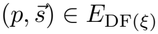, we define:

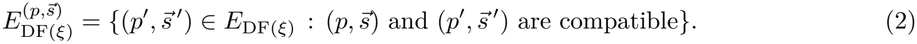

This yields

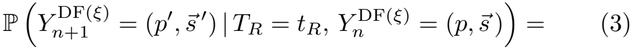

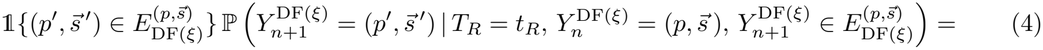

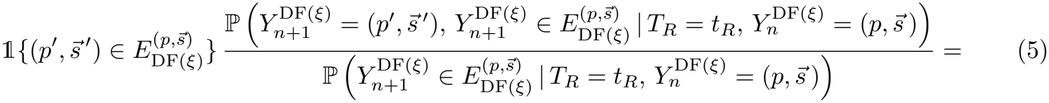

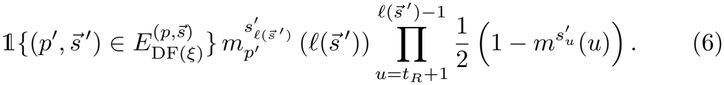

The denominator in (5) is the probability of transitioning to any compatible state given that the system exits the current state: this equals one. The factor 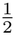 in (6) is the probability that the individual at generation *u* ≥ *t*_*R*_ + 1 in the past has a parent of type 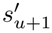. Indeed, the sexes of individuals at generations *u* ≤ *t*_*R*_ + 1 are fixed by the constraints in (comp-states), whereas the sex of their parents at generation *t*_*R*_ + 2 onward is drawn at random. Then, 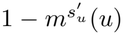 is the probability for that type-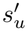 individual of belonging to the target population, that is, of being non-migrant. Finally, as no more than one recombination time is admissible for every pair of compatible states, the sum in (1) yields the only term present in (DF-rates).

The second term of the sum in (1) is the probability that a recombination event takes place at generation *t*_*R*_ in the past given that the embedded chain occupies the state 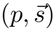. If *ρ*_*m*_ = *ρ*_*f*_, the recombination time is uniformly distributed in 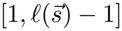. More generally,

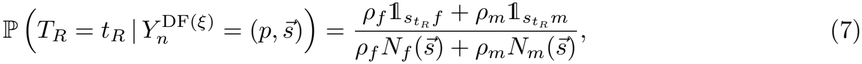

where 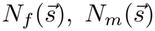 are the number of non-migrant female and male ancestors of the locus at 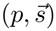 respectively, that is,

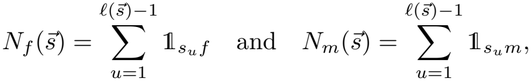

With 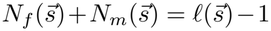. Finally, the transition rates of 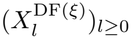 are given by the product of (1) and the continuous overall transition rate of 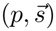, that is, 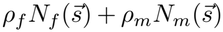. This proves (DF-rates).

#### B.1.2 *Efficient factorization of* (DF-rates)

We conclude by deriving the factorization of (DF-rates) as the product of two sparse matrices, as described in Section 2.2.2. If the process occupies a state 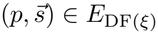 a transition to a new 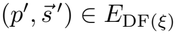 can happen at any generation 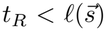 if 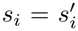 for all 1 ≤ *i* ≤ *t*_*R*_ and 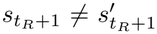. Consequently, the admissibility of the recombination event is determined not only by its time, but by a sex sub-vector of length *t*_*R*_ + 1. If 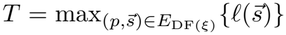 denotes the most ancient generation when a migration took place, we consider the set

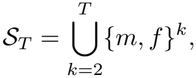

of all the possible sex sub-vectors mediating a recombination, with size |*S*_*T*_ | = 2(2^T^ − 2). Then, we have

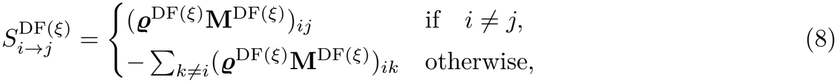

where 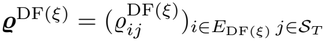 is a |*E*_DF(*ξ*)_| × 2(2^T^ − 2) matrix describing the transitions between a state 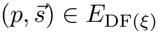 and a sex sub-vector 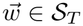 with 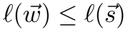, and 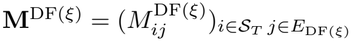 is a 2(2^T^ − 2) × |*E*_DF(*ξ*)_| matrix encoding the transitions between a sex sub-vector 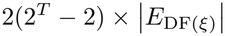 and a subsequent state 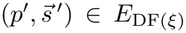 with 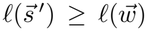. More precisely, ***ϱ***^DF(*ξ*)^ is a linear combination of the two zero-one matrices 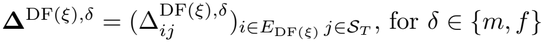 that is,

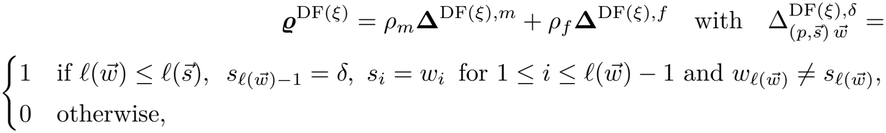

for *δ* ∈ {*m, f*}. Finally, the entries of **M**^DF(ξ)^ are given by:

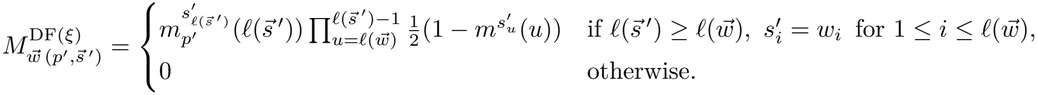

Note that both matrices ***ϱ***^DF(*ξ*)^ and **M**^DF(ξ)^ are highly sparse, which contributes to a better computational efficiency when using (8) to compute transition rates under this model.

### B.2 Transition rates in the DC(*ξ*) model

#### B.2.1 *Derivation of* (DC-rates)

Let 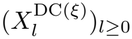 denote the CTMC taking values in (DC-states), (*p, δ, t*) ≠ (*p*^′^, *δ*^′^, *t*^′^) a pair of different states in (DC-states) and **S**^DC(*ξ*)^ the intensity matrix of 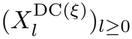. Since we have defined the macro-states in (DC-states) as collections of the micro-states in (DF-states), the CTMC of DC(*ξ*) can be written in terms of that of DF(*ξ*). Recall from Section 2.2.3 that the DC(*ξ*) model is obtained by assuming that transitions between macro-states are Markovian. Using a simple formulation, for any *l* ≥ 0, we have that

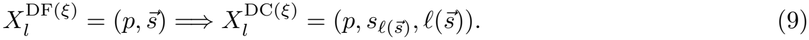

Keeping the notation of Section 2.2.3, we will write 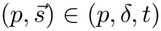 if and only if 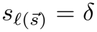 and 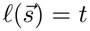. Then, for any *h >* 0, following from [6, Corollary 1.3.10] we have:

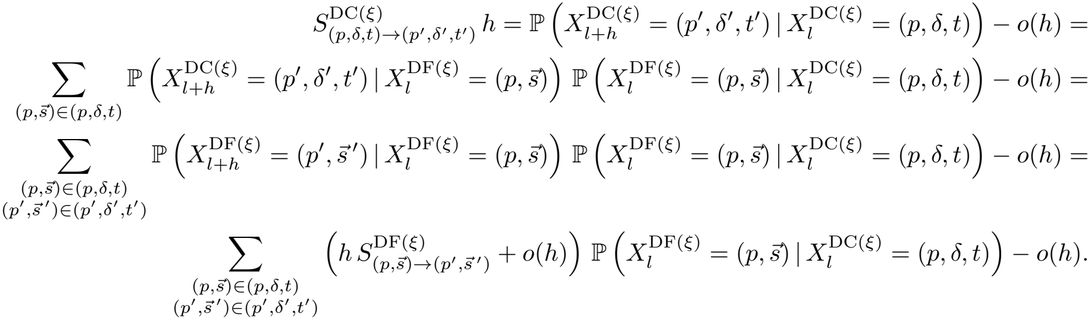

Thus, we can write:

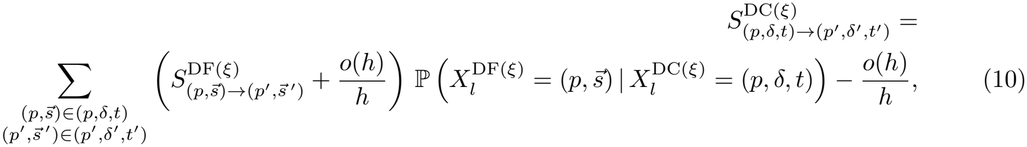

which, taking the limit *h* → 0 at both sides, yields

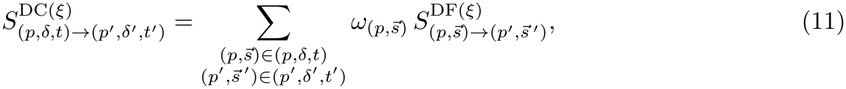

where

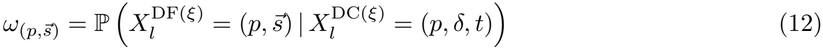

corresponds to the probability that the CTMC occupies a micro-state determined by the sex vector 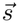 given its macro-state, that is, the stationary distribution of the DF(*ξ*) chain conditioned on the macro-state. Let us formally compute this quantity to show (micro-weights). To do so, we define the random vectors 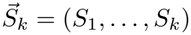 and 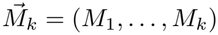, for any fixed positive integer *k*, such that *S*_*i*_ is the sex of the ancestor at generation *i* in the past, and *M*_*i*_ equals *p* if this individual is a migrant from population *p* and zero otherwise. Therefore, we can rewrite the probability in (12) as follows

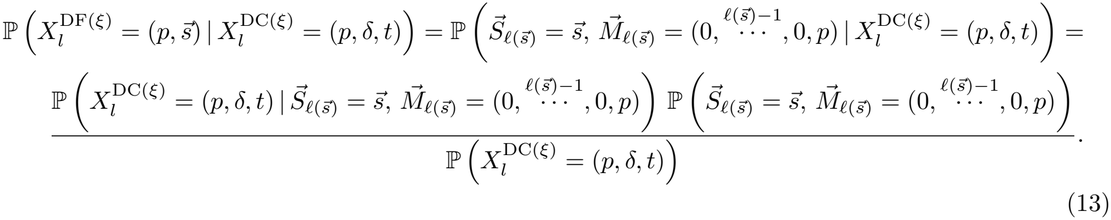

The probability in the left-hand side of the numerator in (13) equals one as we are considering compatible micro and macro-states in the sum (11). Therefore, we can write

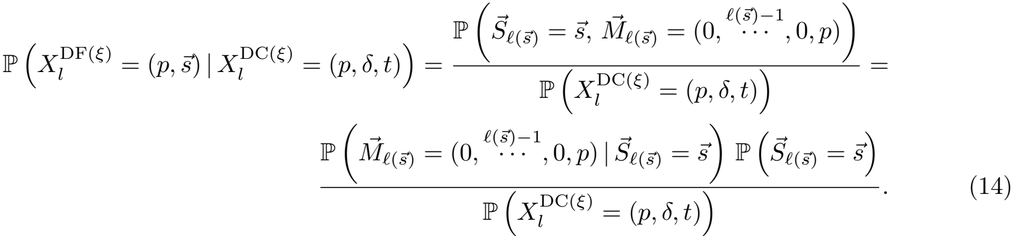

The probabilities in the numerator are given by:

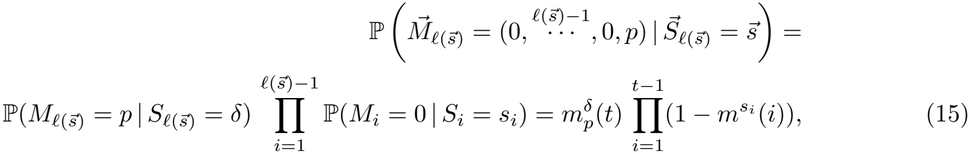

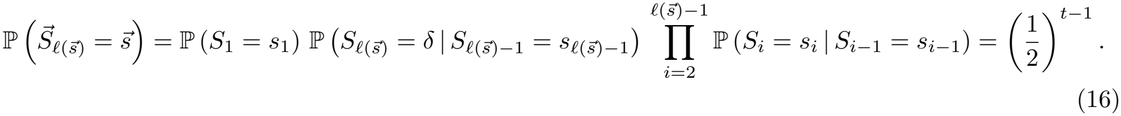

Consequently, the denominator can be written as follows:

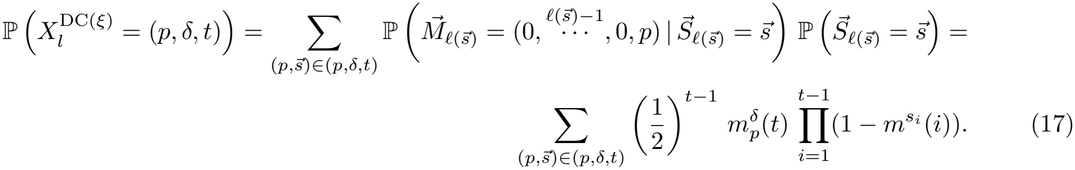

Since the terms 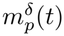 and (1*/*2)^t−1^ cancel out in (14), we have (micro-weights).

#### B.2.2 *Efficient factorization of* (DC-rates)

From (DC-rates), we can write the off-diagonal entries of **S**^DC(ξ)^ as the off-diagonal entries of a matrix product. For the sake of a clearer notation, we will use *e* ∈ *E*_DF(*ξ*)_ and *c* ∈ *E*_DC(*ξ*)_ to denote the micro- and macro-states, respectively, and 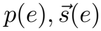 (resp. *p*(*c*), *δ*(*c*), *t*(*c*)) to denote the components of a state 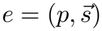 (resp. *c* = (*p, δ, t*)). Then, for a pair of macro-states 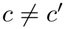, we have:

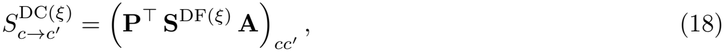

where the matrices 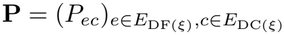 and 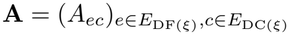 are defined as follows:

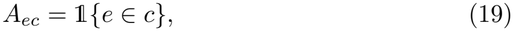

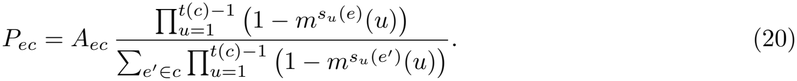

Combining (18) with (8), we finally have:

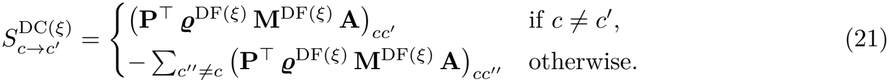

## C Models of admixture on the X chromosome

To formulate DF_X_(*ξ*) and DC_X_(*ξ*) models more rigorously, let us define, for every sex vector 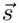, the number of consecutive male coordinates

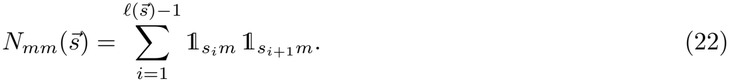

Since the X chromosome of a male individual is always inherited from the mother, a sex vector describes a possible transmission path of the X chromosome if and only if 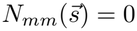. Below, we derive the transition rates for the X chromosome CTMC under the two settings presented in Sections 2.2.2 and 2.2.3. Both matrices can be analogously factorized into a matrix product as described for the autosomal models in the previous section.

### C.1 Transition rates in the DF_X_(*ξ*) model

The DF_X_(*ξ*) model is the counterpart of the DF(*ξ*) model for the X chromosome. Recalling the definition of *N*_*mm*_ in (22), we can easily define the X chromosome counterpart of (DF-states) as the set

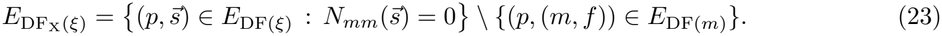

Note that we have removed the states of the form (*p*, (*m, f*)), that is, states corresponding to a non-migrant male individual at generation *t* = 1 having a female migrant ancestor at generation *t* = 2. Indeed, these states do not admit recombination events at the first generation as *ρ*_*m*_ = 0 in this context, so they must be addressed separately. This is detailed in Appendix G.

In this framework, the probability of drawing a type-*δ* individual is no longer 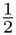 in all cases. At generation *u* in the past, the probability of drawing a type-*f* individual from the entire population if the ancestor of the X chromosome at generation *u* − 1 is a type-*m* individual equals one. Consequently, if we denote by 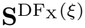 the intensity matrix of the CTMC taking values in (23), its entries can be derived by adapting (DF-rates) as follows:

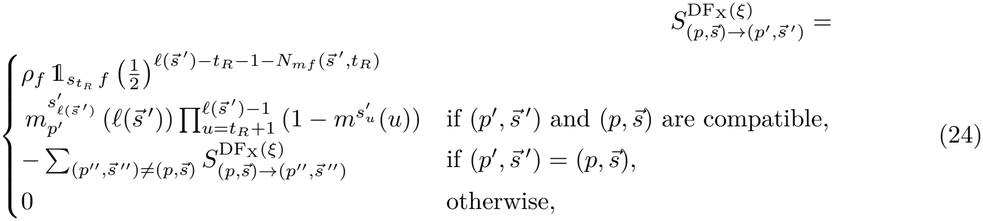

for all 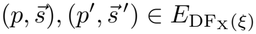. In the previous equation, *t*_*R*_ denotes the time of the recombination event mediating the transition between the pair of compatible states, and 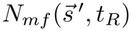 denotes the number of consecutive (*m, f*) coordinates in the vector 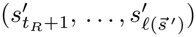.

### C.2 Transition rates in the DC_X_(*ξ*) model

The DC_X_(*ξ*) model is the X chromosome counterpart of DC(*ξ*). The corresponding state space, denoted by 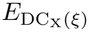, will contain the macro-states (*p, δ, t*) ∈ *E*_DC(*ξ*)_ that have at least one micro-state 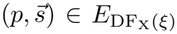. One can easily verify that only the macro-states with *t* = 2 need to be removed from *E*_DC(*ξ*)_ for *ξ* = *m*: (*p, m*, 2) because two consecutive male individuals cannot transmit the X chromosome, and (*p, f*, 2) because its only micro-state (*p*, (*m, f*)) is disconnected and handled separately (see Appendix G). Therefore, we have:

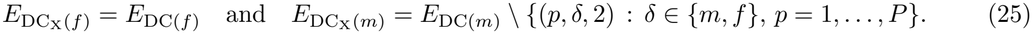

To compute the transition rates, encoded by the intensity matrix 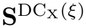, we can follow the same reasoning as in Section B.2 and get:

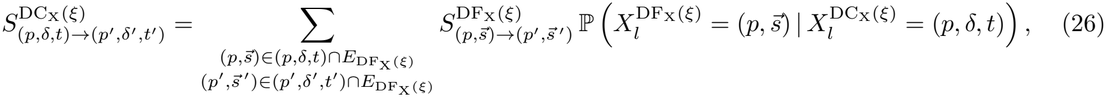

for any pair of distinct states 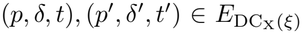. To compute the probability in (26), we just need to adapt the probabilities of the sex vector 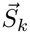 defined in Section B.2. More precisely, Equation (16) becomes:

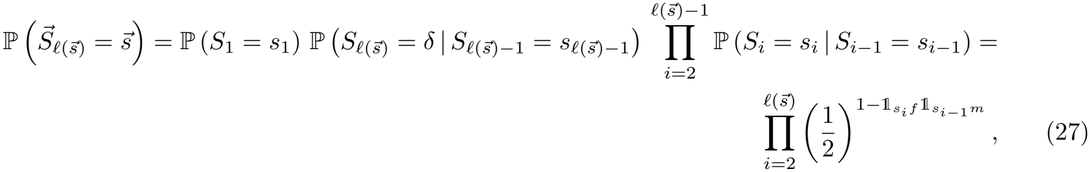

This yields:

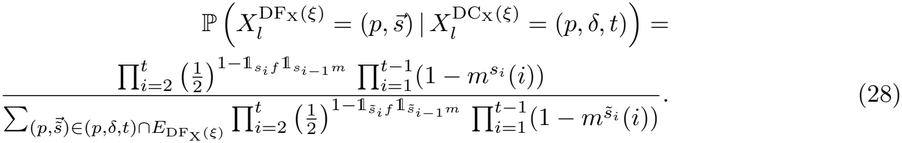

## D The Monoecious (M) admixture model

In [13], the author considered a Markov model in which states are defined by the time and population of origin of the most recent migration event. Considering the overall contributions 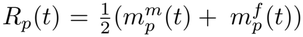, the corresponding state space can be written as the set:

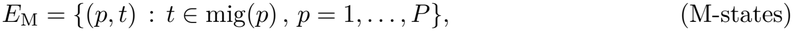

where mig(*p*) = {1 *< t* ≤ *T* : *R*_*p*_(*t*) *>* 0}. Note that (M-states) is built by merging every pair of states (*p, m, t*), (*p, f, t*) in (DC-states). Again, migrations at *t* = 1 are considered separately (see Appendix G). Besides, transitions were computed by ignoring the sexes of all the individuals in the pedigree, considering only their random migration statuses. Thus, admixture on a sex chromosome cannot be modeled within this framework. As this model is effectively monoecious, the lengths of tracts inherited from male and female individuals are identically distributed.

If we denote by 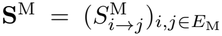 the intensity matrix of the Monoecious (M) model and set 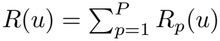, the entries of **S**^M^ are given by:

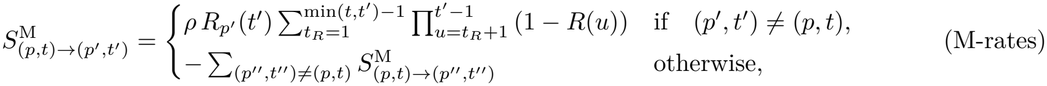

where *ρ* denotes the recombination rate. When female and male recombination rates differ, we use the sex-averaged rate *ρ* = (*ρ*_*f*_ + *ρ*_*m*_)*/*2.

## E The hybrid-pedigree refinement

The Ancestral-Pedigree (AP) model introduced in Section 2.2.1 offers a more accurate representation of admixture tracts than the Dioecious-Fine and Dioecious-Coarse models, as it involves only a single approximation step. However, as discussed in Section 2, working within the AP framework requires handling a large disconnected collection of state subspaces. Indeed, the number of distinct migration configurations, that is, the number of subspaces, increases rapidly with *T*, making this approach computationally challenging. To retain all information about migration in the recent generations while keeping a reasonable number of connected components, we propose to ‘forget’ non-ancestral migrants *only after a fixed generation T*_*P*_ ≤ *T* . This means retaining all possible migration configurations only up to generation *T*_*P*_ . These configurations form the set Γ(*T*_*P*_), of size 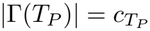, where 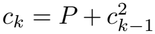 for *k* ≥ 2, with *c*_1_ = *P* + 1 if *T*_*P*_ *< T* (an individual at generation *T*_*P*_ is either a migrant from one of the *P* source populations, or a non-migrant whose ancestry beyond *T*_*P*_ is random), and *c*_1_ = *P* if *T*_*P*_ = *T* (all individuals at generation *T* are migrants). Configurations that assign the same source population, or the non-migrant status, to each of the 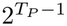 individuals at generation *T*_*P*_ yield the same local ancestry. Hence, only 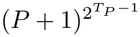 distinct state subspaces (or 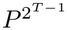 if *T*_*P*_ = *T*) need to be considered, each weighted by the total probability of the corresponding configurations. Although this number grows doubly exponentially with *T*_*P*_, it remains manageable for the small values of *T*_*P*_ considered in practice.

Let us introduce this setting in more detail. We represent the migration configuration of a pedigree up to *T*_*P*_ generations with the vector 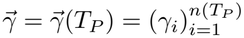 defined in Section 2.2.1. The probability 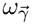 of the pedigree being configured as 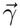 can be computed from the probabilities 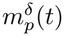 defined in Section 2. Only the most recent migrant of every lineage has to be taken into account, that is, migrant individuals *i* whose immediate descendant *i̲* is admixed. If, as in Appendix A, *δ*(*i*) denotes the sex of the *i*-th individual, and *t*(*i*) its generation, we can write:

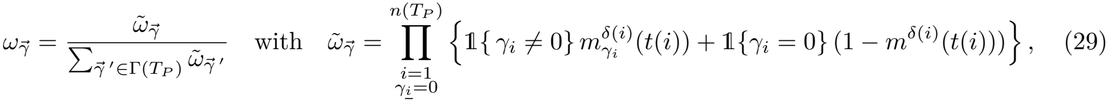

where Γ(*T*_*P*_) denotes the set of all possible 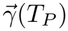 configurations. Note that normalization is needed due to the restrictions on 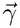 vectors (see Section 2.2.1). The probabilities (29) are required to compute quantities of interest on the full disconnected state space, in particular the distribution of tract lengths.

**Figure E.1:**
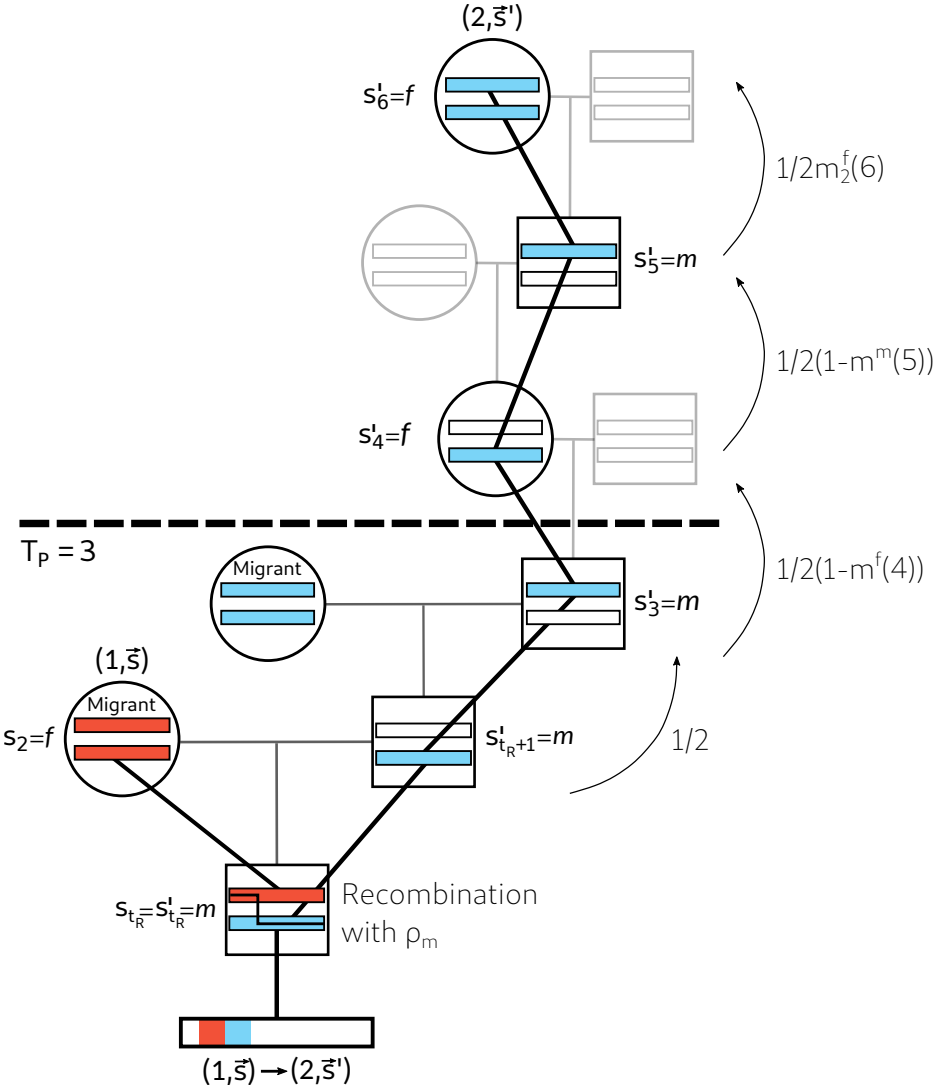
Schematic representation of a transition 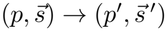 in the hybrid-pedigree refinement of the DF model.

Once 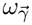 has been computed, the transition rates under 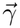 are derived by setting

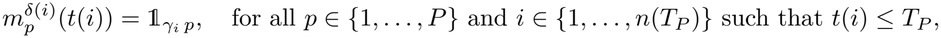

in the state space and transition rates of either the DF or DC model. Thus, the process will account for known migration statuses up to *T*_*P*_, and random ones from *T*_*P*_ + 1 to *T*, as illustrated in Figure E.1. We will refer to this setting as the *hybrid-pedigree refinement* of either the DF or DC model. Naturally, choosing *T*_*P*_ = *T* recovers the AP model, while setting *T*_*P*_ = 1 yields the DF or DC model.

## F Detailed phase-type formulation

### F.1 Derivation of the initial distribution

First, recall that the stationary distribution of a CTMC (*X*_*l*_)_*l*≥0_ taking values on a finite set of cardinality *d* ∈ ℕ is a probability vector ***β*** = (*β*_1_, …, *β*_*d*_) satisfying, for all *j* = 1, …, *d*,

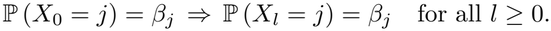

Let ***ν***^*ξ*^ denote the stationary distribution of the CTMC taking values in *E*_*ξ*_ and with intensity matrix **S**^ξ^. Since *E*_*ξ*_ is finite and the chain is irreducible (the state space is connected), this stationary distribution exists, is unique [6, Theorem 1.3.17], and is given by the solution of

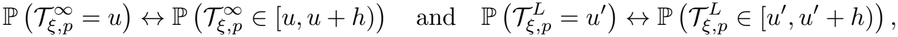

where **1**_|*Eξ*|_ is the |*E*_*ξ*_|-vector of ones. Then, if 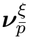 denotes the restriction of ***ν***^*ξ*^ to the states in 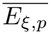, the initial distribution 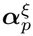 is given by the (normalized) probabilities of occupying the states in *E*_*ξ,p*_ immediately after leaving the equilibrium distribution to start a tract, that is,

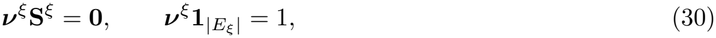

where 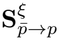 is the submatrix of **S**^ξ^ corresponding to the transitions from the states in 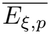 to the states in *E*_*ξ,p*_, and ∥·∥_1_ is the ℓ_1_-norm.

### F.2 Tract length for finite chromosomes

To derive the probability distribution of 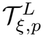, we consider chromosomes and tracts as closed intervals on the real line. First, the infinite length chromosome will be represented by the segment 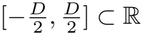, for *D* ≫ *L*. At the end, we will let *D* → ∞ to correctly account for the support of 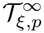. The chromosome of finite length *L* will be represented by the window [0, *L*]. Finally, tracts with lengths drawn from 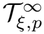 will be represented as closed sub-intervals of 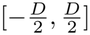, whose intersection with [0, *L*] will correspond to the observed tract in a chromosome of length *L*.

Let us formalize this reasoning. For simplicity, we will first discretize the real line as a grid 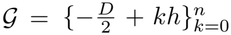, for any *h >* 0 and even *n* ∈ ℕ such that *D* = *nh* and *L/h* ∈ ℕ. Then, we will consider that 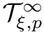 and 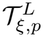 are discrete random variables supported on 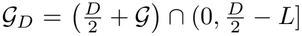 and *G*_*L*_ = *G* ∩ (0, *L*], respectively. The continuous formulation (PhT-L) will follow by taking the limits *h* → 0 and *n* → ∞ at the end. After drawing a realization 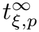 of 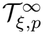 we place a tract of length 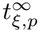 uniformly at random on the chromosome. More precisely, we define the tract as the closed interval

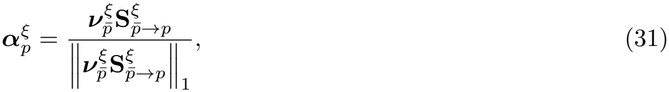

where 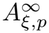 is the position of the start of the tract, that follows a discrete uniform distribution on the grid 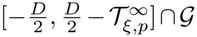. As we previously stated, the tract observed in a chromosome of length *L* will be given by the interval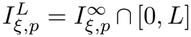. This is illustrated in Figure F.1(a) for one realization, in which a tract of length 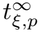 starting at 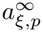 is observed on [0, *L*] as a tract of length 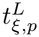. Note that we are interested in the distribution of tract lengths that we do observe on a finite length chromosome. Therefore, only tracts with lengths drawn from 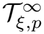 that do intersect with [0, *L*] on an interval of positive length have to be considered. More technically, if *µ*(*I*) denotes the length of the real interval *I* (formally *µ* is the Lebesgue measure in ℝ), the distribution of 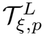 is given by

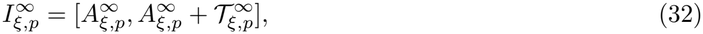

**Figure F.1:**
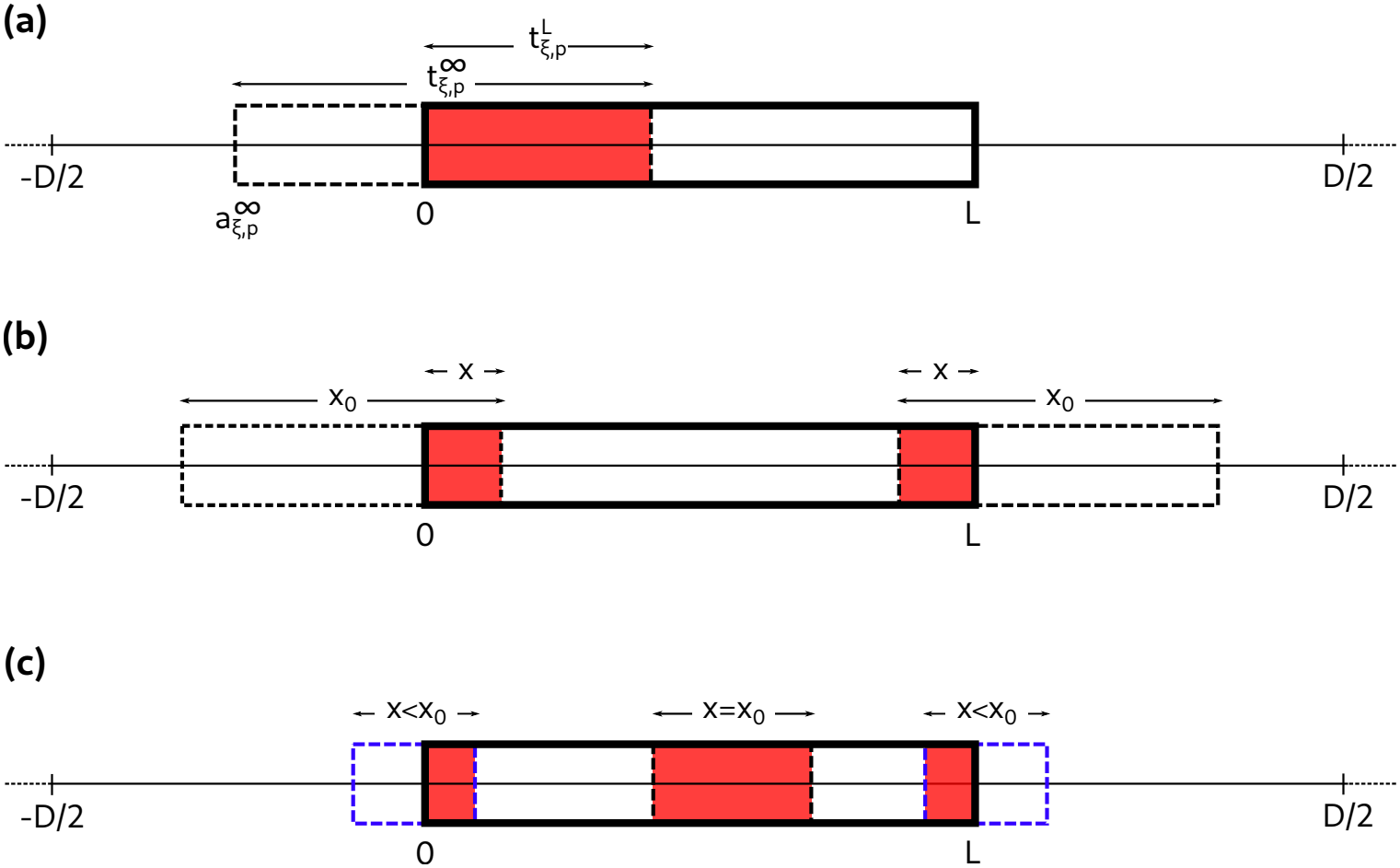
Representation of chromosomes and tracts as closed intervals on the real line. The infinite chromosome is approximated by the interval 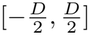, for *D* ≫ *L*, with *L >* 0 being the length of a finite chromosome depicted as a rectangle on the interval [0, *L*]. In every panel, dashed rectangles represent tracts with lengths drawn from 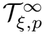, whose intersection with [0, *L*] – marked in red – corresponds to the observed tract in the finite chromosome.

Now, we can derive the probability function of 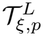 in terms of the one of 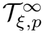. First, from (33) and the law of total probability we can write

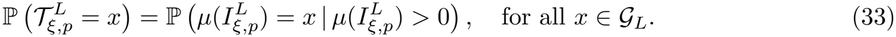

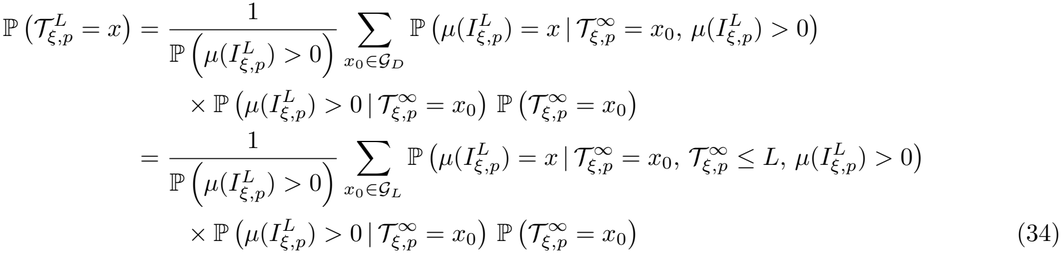

The probability that the tract 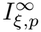 intersects with the window [0, *L*] given that it has length *x*_0_ follows from the fact that 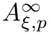 is uniformly distributed on 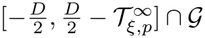. As 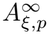 can take (*D* −*x*_0_)*/h* + 1 values (recall that we are assuming discrete distributions) and only the (*L* + *x*_0_)*/h* −1 values in (−*x*_0_, *L*) yield 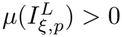 (they are all admissible since 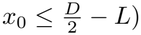, we have

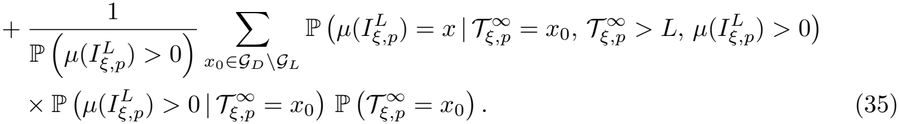

We follow the same reasoning to derive the remaining unknown probabilities in (34) and (35). First, for *x*_0_ ≤ *L*, the left term in (34) is given by the number of outcomes of 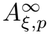 that yield 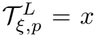 given that the tract of length 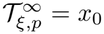 intersects with [0, *L*]. If *x*_0_ *> x*, they correspond to the two instances depicted in Figure F.1(b), where we have 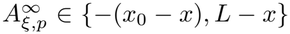. If we have *x*_0_ = *x*, every position 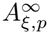 ensuring 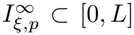 yields 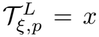. Thus, we need to subtract the 2(*x*_0_ −*h*)*/h* values of 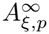 that yield 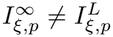, illustrated in blue in Figure F.1(c). Consequently, recalling that there are exactly (*x*_0_ + *L*)*/h* −1 values of 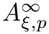 that ensure 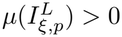, we have:

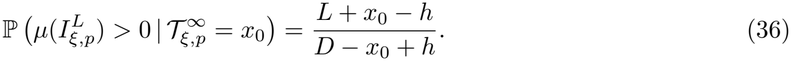

To derive the counterpart of (37) in (35), we can permute *x*_0_ and *L* in (37) and get, for *x*_0_ *> L*,

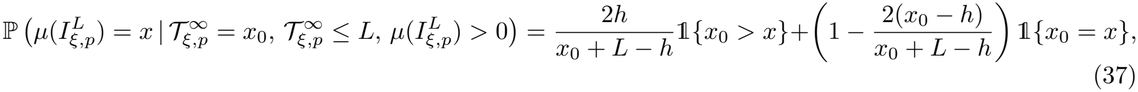

Next, following the law of total probability and (36), we have

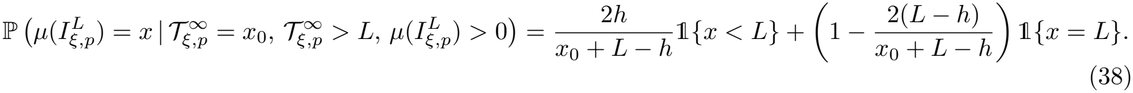

where we have defined 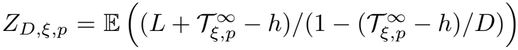 for the sake of simplicity. Then, by plugging (36), (37), (38) and (39) in (34) and (35), we have

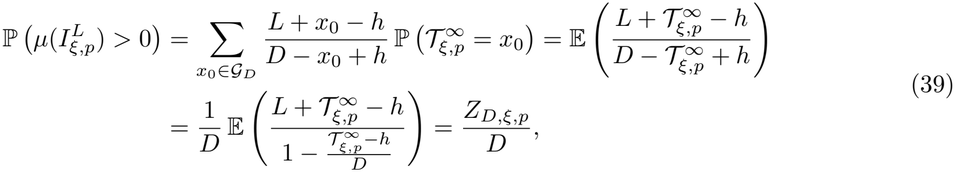

We continue by taking the limits *n* → ∞, *h* → 0 in the last equation divided by *h* to derive its continuous formulation. To do so, we first replace the discrete probabilities in (40) by their continuous counterparts, that is,

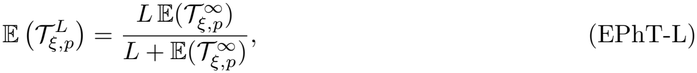

for any *u* ∈ G_*D*_, *u*^′^ ∈ G_*L*_. Now, let *n*_*x*_ ∈ ℕ such that *n*_*x*_*h* = *x* for every *x* ∈ G_*L*_ (in particular, *n*_*L*_*h* = *L*), and *n*_*D*_ ∈ ℕ such that 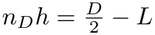. Then, for each of the terms in (40) divided by *h* we have

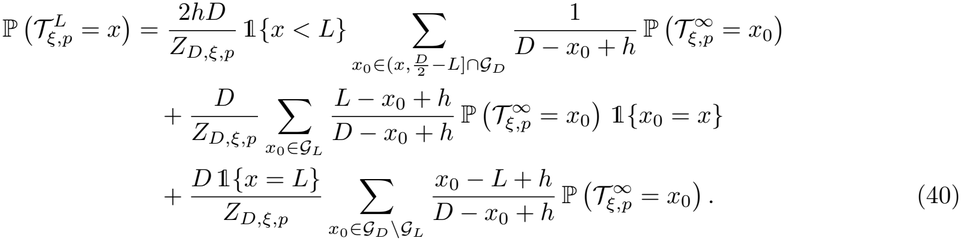

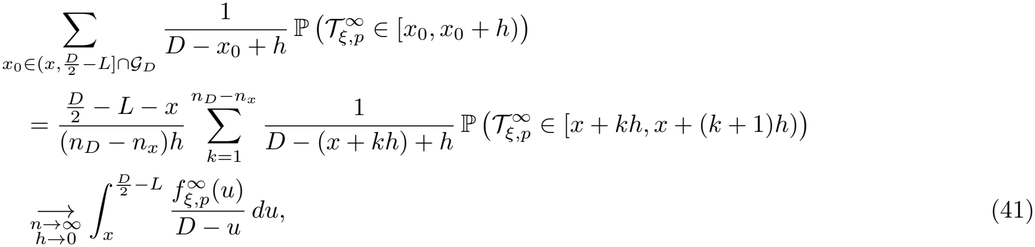

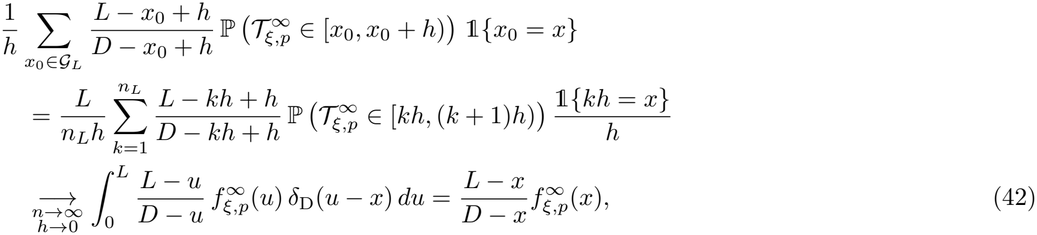

Following the same reasoning for the left side of (40), we can write

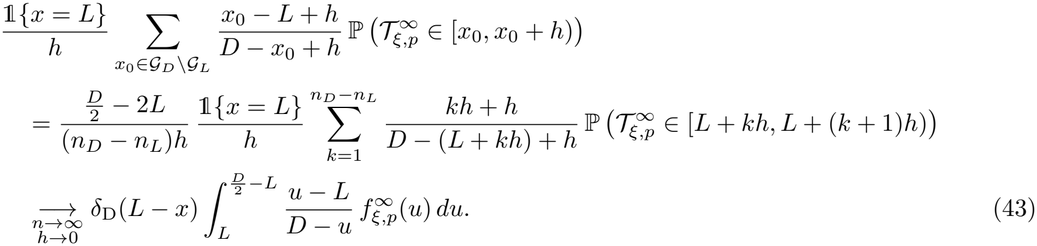

Replacing limits (41), (42), (43) and (44) in (40) divided by *h* and taking the limit *D* → ∞ (by dominated convergence, since *D/*(*D* −*u*) ≤ 2 for 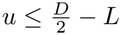, so that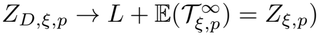, we have

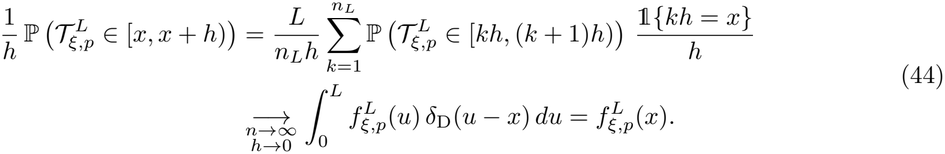

where the normalizing factor is given by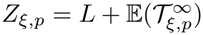.

To solve the integrals in (45), we recall that for any finite-dimensional and non-singular square matrix **A**, its matrix exponential satisfies

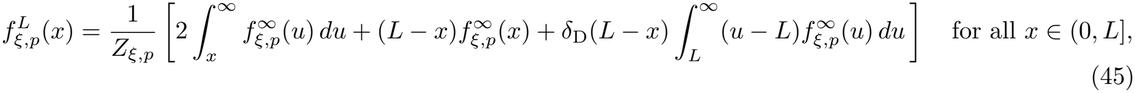

for any *a, b* ∈ ℝ with *a < b*. As a consequence, using integration by parts, we also have

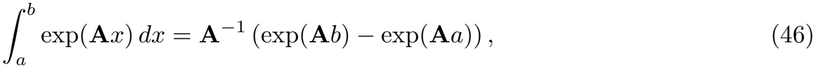

Additionally, following from [6, Theorem 1.3.9] and [18, Theorem 3.1.1], it holds

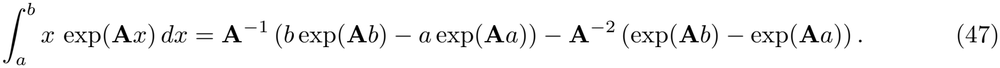

Using the previous expressions on (45), together with (PhT-inf), yields (PhT-L).

We conclude by computing the expectation 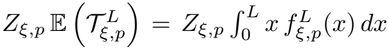 term by term. For the first term in (45), we have:

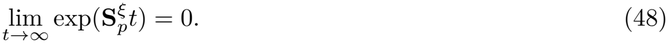

where we have used (46), (47) and (48). For the second term, it holds:

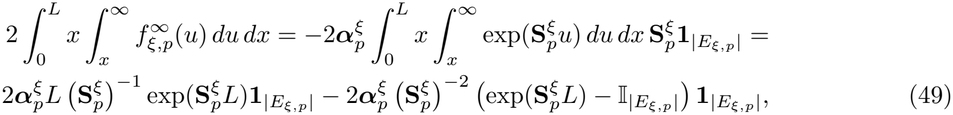

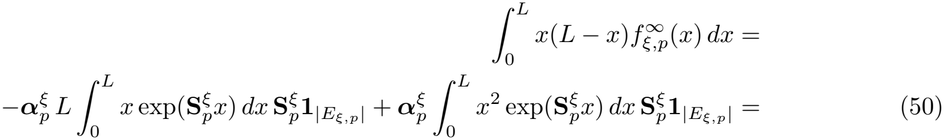

where I_*d*_ denotes the *d*-dimensional identity matrix and the last term in (50) is derived using integration by parts and (47). Finally, for the last term in (45) we have

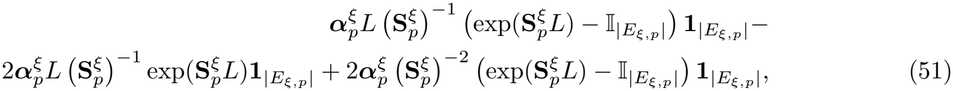

where we have used (46), (47) and (48) again. Summing up (49), (51), and (52) yields:

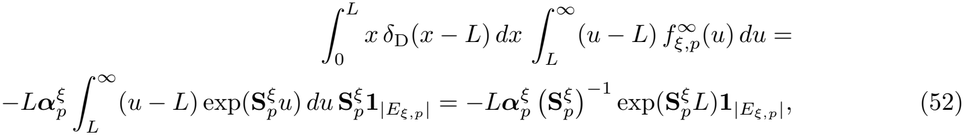

which concludes the proof.

### F.3 Expected tract lengths within a discretization

To facilitate comparison with real data, the density function (PhT-L) can be transformed into a histogram defined on a predetermined grid. Let 0 = *x*_0_ *< x*_1_ *<* · · · *< x*_*n*−1_ *< x*_*n*_ = *L* be the grid points. For any *i* ∈ {0, …, *n−* 1}, let 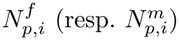 be the number of maternally- (resp. paternally-) inherited tracts whose length falls in the interval (*x*_*i*_, *x*_*i*+1_]. For *ξ* ∈ {*m, f*}, if we assume that the length of the chromosome is large enough to consider the tract lengths as independent, 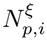 follows a Poisson distribution with an expected value given by:

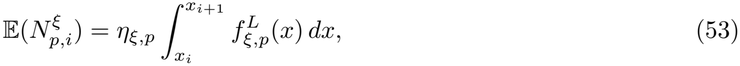

where *η*_*ξ,p*_ is the expected number of tracts from ancestry *p* of any length inherited from a type-*ξ* individual, that is,

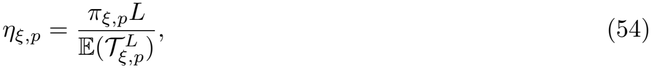

where *π*_*ξ,p*_ is the ancestry proportion in the present population from ancestry *p* among all the haploid copies inherited from a type-*ξ* parent. For autosomes, a non-migrant type-*ξ* parent transmits a copy inherited with equal probabilities from either of their own parents, so that only the first generation is sex-specific. Consequently, we have:

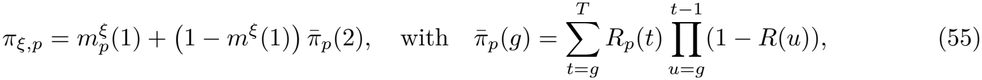

where 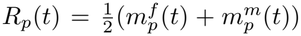 and 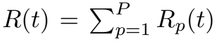 for any *t* ∈ {1, …, *T* }. Note that 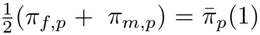, and *π*_*f,p*_ = *π*_*m,p*_ whenever migration at the first generation is not sex-biased. For the X chromosome, the ancestry proportions can vary across sexes, and can be obtained recursively. Let 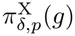 be the ancestry proportion among type-*δ* individuals at generation *g* along the X chromosome. Then, for *g* ∈ {1, …, *T−* 1},

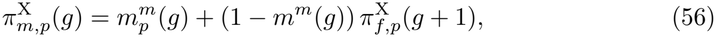

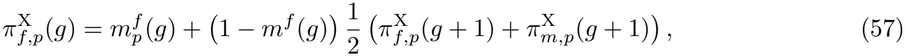

With 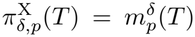, for *δ* ∈ {*m, f*}. Therefore, we have 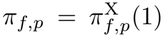 and 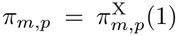 for the X chromosome. Finally, to compute the expected total number of tracts per length bin, that is, 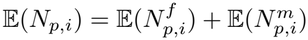, we have:

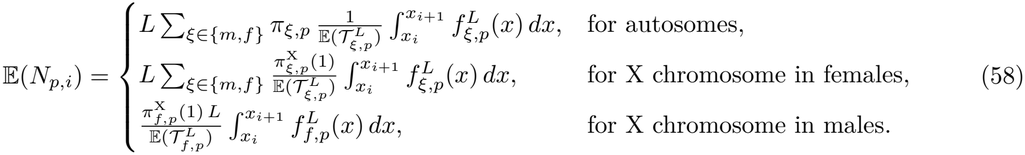

The expected counts in (58) refer to a single chromosome of length *L* carried by a single individual, that is, both haploid copies for autosomes and for the X chromosome in females, and the maternal copy for the X chromosome in males. Observed tracts are pooled over chromosomes and individuals, and so are the expected counts. The same grid is used for all chromosomes, a chromosome of length *L* contributing only to the bins below *L* and, through full-length tracts, to the bin containing *L*. Let E(*N*_*p,i*_; *L*) denote (58) evaluated for a chromosome of length *L, n*_*f*_ (resp. *n*_*m*_) the number of female (resp. male) individuals. Then, the expected number of tracts in bin *i* is 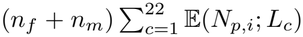 for the autosomes, *n*_*f*_ E(*N*_*p,i*_; *L*_X_) for the X chromosome in females, and *n*_*m*_ E(*N*_*p,i*_; *L*_X_) for the X chromosome in males, where *L*_*c*_ and *L*_X_ denote the genetic lengths of autosome *c* and of the X chromosome, respectively.

The expectations in the previous equations are derived in (EPhT-L). To compute the integrals, we will use 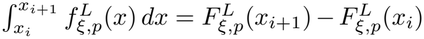 and evaluate the cumulative distribution function (CDF) 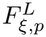 of 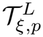 along the grid points. Using (46) and (47), the CDF can be straightforwardly derived as:

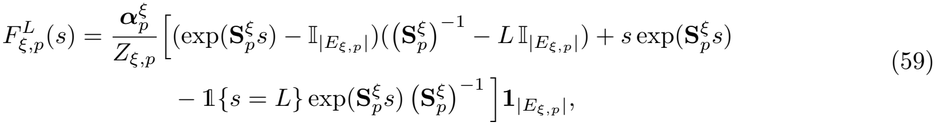

for any *s* ∈ [0, *L*].

### F.4 Phase-type mixture on a disconnected state space

The AP model, as well as the hybrid-pedigree refinement of the DF or DC models, provide more accurate representations of transmission and migration within the pedigree. However, they are defined over disconnected state spaces. This requires treating each subspace separately by conditioning on the corresponding component and computing a tract length distribution within each subspace. The linear combination of these distributions yields a mixture of phase-type distributions that characterizes tract length. In tracts 2.0, we implement the hybrid-pedigree refinement of the DF and DC models, which includes the AP model and the DF/DC models as limiting cases (see Appendix E).

Keeping the notation of Appendix E, let *T*_*P*_ ≤ *T* and Γ(*T*_*P*_) be the collection of connected components of the hybrid-pedigree state space. Note that the components 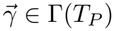 also correspond to the migration configurations of the AP model defined in Section 2.2.1. For each 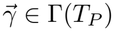, the tract length distribution *conditioned on the configuration* 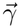 is computed as described in Section 3. Its density function will be denoted by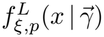, for *x* ≥ 0. Then, the tract length distribution is a mixture of |Γ(*T*_*P*_)| phase-type distributions, each corresponding to one configuration in Γ(*T*_*P*_). More precisely, we have:

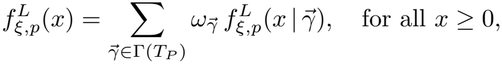

where 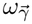, that is, the probability that the process occupies the component 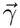, is defined in (29). This mixture is the density of the length of a tract obtained by first drawing a configuration 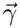 with probability 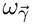, and then a tract of ancestry *p* within that configuration. It differs in general from the length distribution of tracts pooled over configurations, since different configurations carry different expected numbers of tracts from ancestry *p*. The expected tract counts used for inference account for this difference: each configuration contributes 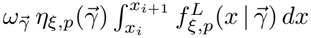 to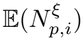, where 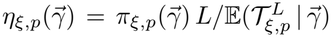 is defined as in (54) with the ancestry proportion 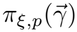 under configuration 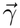. In particular, configurations without migrants from *p* contribute no tracts. This framework is illustrated in Figure F.2. By retaining the full migration configuration over the most recent *T*_*P*_ generations, it mitigates the bias of the DF and DC models in predicting the tract length distribution under recent admixture [20], at a moderate computational cost (see Appendix H for a comparison with the other models).

**Figure F.2:**
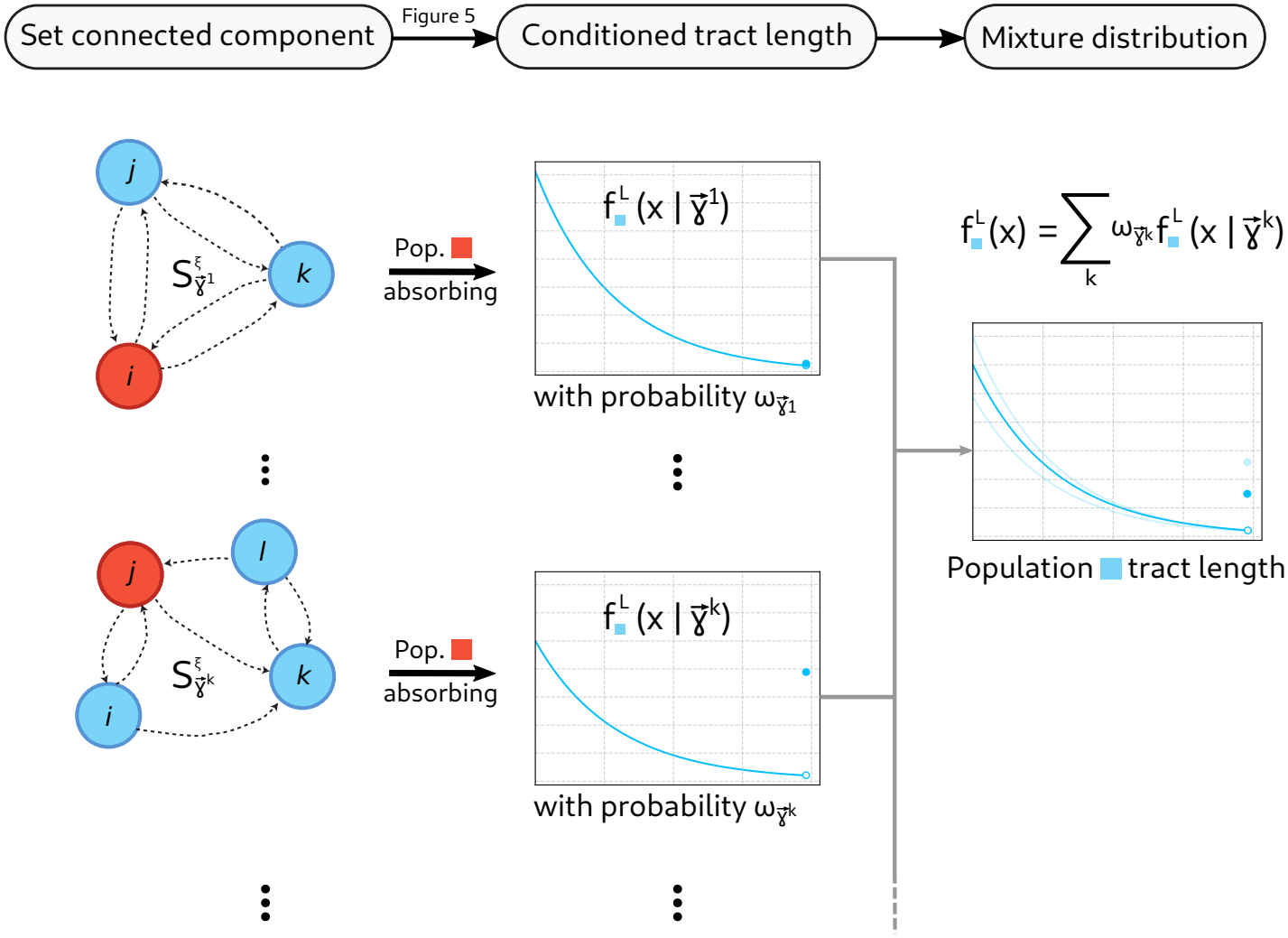
Outline of the pipeline implemented in `tracts 2.0` to compute a mixture of phase-type distributions from a disconnected CTMC.

## G Disconnected states

### G.1 Autosomal admixture

In the models presented in Sections 2.2.2 and 2.2.3 for autosomal admixture, a migration at generation *t* = 1 cannot lead to a recombination, and therefore the CTMC will neither be able to enter nor exit the corresponding state, which will remain disconnected. Such a process cannot include this type of state, which must be handled separately. The strategy will be to model the tract length distribution as a mixture of two distributions, distinguishing whether a migration from the population of interest occurs at *t* = 1 or not.

As in Section 3, we use *E*_*ξ*_ to denote any of the state spaces (DF-states), (DC-states) or (M-states). Recall that these spaces do not account for migrations at generation *t* = 1. We denote by 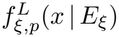 the density function (PhT-L) derived from *E*_*ξ*_, for *x* ≥ 0. If no migration events from population *p* take place at the first generation, we will have 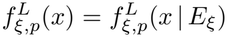. If there is a migration event from population *p* at *t* = 1, this will yield a full tract of length *L*. Consequently, we can write:

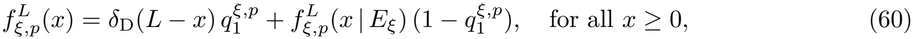

where 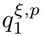 is the probability that the observed tract has been inherited from a type-*ξ* migrant from *p* at the first generation, that is:

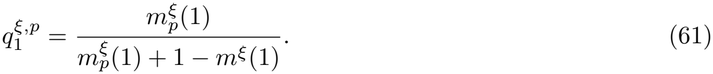

### G.2 Admixture on the X chromosome

In addition to states corresponding to migrations at the first generation, the states of the form 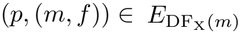 become disconnected under admixture on the X chromosome. We proceed analogously as in the previous section to deal with these disconnected states. Again, we denote by *E*_*ξ*_ any of the state spaces (23) or (25) and by 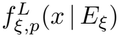 their associated phase-type density for a population of interest *p*, computed as described in Section 3. If there is a migration from the population of interest at the first generation, or a migration at generation *t* = 2 with *ξ* = *m*, then a full tract of length *L* is observed. Consequently, we can write:

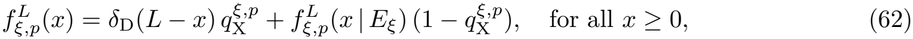

where 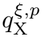 is the probability that the observed tract has been inherited from a type-*ξ* migrant from *p* at the first generation, or from a male non-migrant at the first generation and a female migrant from *p* at the second generation, that is,

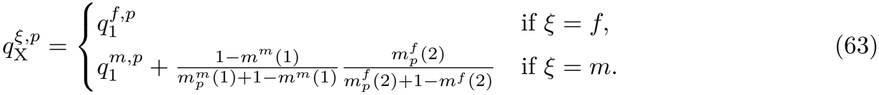

In both (63) and (61), the normalization factor accounts for migrations from source populations other than *p*, which would result in (ill-defined) zero-length tracts. Since such tracts are unobservable, these migration events have zero probability when conditioned on observing a complete tract from *p*.

The mixtures above are the densities of the length of a tract obtained by first drawing a haploid copy, and then a tract of ancestry *p* on that copy. They differ in general from the length distribution of tracts pooled over copies, since a copy inherited from a migrant from *p* at the first generation (or, for *ξ* = *m* on the X chromosome, at the second generation) carries exactly one tract, whereas a copy described by *E*_*ξ*_ carries 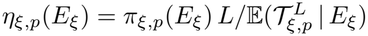 tracts on average, where *π*_*ξ,p*_(*E*_*ξ*_) is the ancestry proportion on such a copy, which follows from (55) and (56) (for instance, 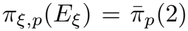 for autosomes). The expected tract counts used for inference account for this difference:

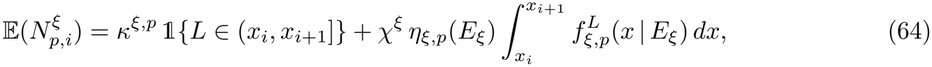

where *κ*^*ξ,p*^ and *χ*^*ξ*^ are the probabilities that the copy is inherited from such a migrant from *p* and that it is described by *E*_*ξ*_, respectively. That is, 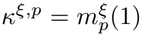 and *χ*^*ξ*^ = 1− *m*^*ξ*^(1) for autosomes and for *ξ* = *f* on the X chromosome, and 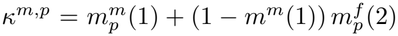 and *χ*^*m*^ = (1− *m*^*m*^(1))(1− *m*^*f*^ (2)) for *ξ* = *m* on the X chromosome. In particular, copies inherited from migrants from other source populations contribute no tracts.

## H Comparative analysis of the admixture models

In this section, we present a numerical comparison of the different models implemented in `tracts 2.0.` To do so, we consider the case of a continuous migration over *T* generations. A first population *p* = 1 replaces the entire target population at generation *T* in the past, that is, 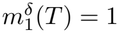 for *δ* ∈ {*m, f*}. For the remaining generations 1 ≤ *t < T*, we have 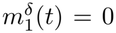 for *δ* ∈ {*m, f*}. We will refer to population *p* = 1 as the *ancestral* population. During generations 1, …, *T−* 1, a second population *p* = 2 replaces a fraction *µ* of the target population. We will refer to *p* = 2 as the *migrant* population. To evaluate the effect of sex-specific migration, we consider *ϕ* the proportion of female migrant individuals. Thus, we have 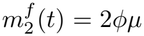 and 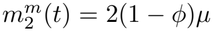 for all 1 ≤ *t < T*, and 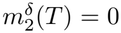 for *δ* ∈ {*m, f*}. Setting *µ* = 0.1, we start by computing the expected number of tracts per Morgan (Appendix F.3) as a function of tract length on the second chromosome, for *ϕ* ∈ {0, 0.5, 1}. To evaluate the effect of different sex-specific recombination rates, we choose *ρ*_*f*_ */ρ*_*m*_ ∈ {1*/*3, 1, 3} (the Monoecious model then uses the sex-averaged rate, see Appendix D). We set *T* = 6 and *T*_*P*_ = 2 (for the hybrid-pedigree refinements), to ensure the computational efficiency of all models. Results for the tracts of the ancestral and the migrant population are presented in Figure H.1.

Figure H.1 shows that the expected tract counts of all models are nearly indistinguishable for most combinations of *ρ*_*f*_ */ρ*_*m*_ and *ϕ*. More specifically, only slight differences are observed when there is a strong asymmetry either in the proportion of female and male migrants or in the sex-specific recombination rates. In such cases, we observe that the Monoecious model originally introduced in [13] differs from the new models presented here. Note also that deviations between the Dioecious-Fine and Dioecious-Coarse models appear in that setting, highlighting the usefulness of finer approximations when sex-bias is large. The Monoecious model remains a useful first approximation, for instance to find good starting points for the Dioecious-Coarse optimization, as done in Appendix J.2.

We repeat the analysis for admixture on the X chromosome. This time, we vary only the proportion of female migrants, *ϕ* ∈ {0, 0.5, 1}. In Figure H.2, we present the corresponding expected tract counts for female (first row) and male (second row) individuals, for tracts from the ancestral and migrant populations. Once again, the curves are nearly indistinguishable, with only slight differences appearing when the asymmetry in *ϕ* is high (first column in Figure H.2(a) and third column in Figure H.2(b)).

To assess whether the hybrid-pedigree refinements reduce the bias of the DF and DC models, we repeat the autosomal analysis for *T* = 4, where the Ancestral-Pedigree (AP) model is still computationally tractable and can be used as a reference. Figure H.3 shows that, for ancestral tracts, the refinements with *T*_*P*_ = 2 are closer to the reference than the DF and DC models. To quantify this, we compute half the *L*^1^ distance between the expected tract counts of two models, relative to the total expected number of tracts. For ancestral tracts on autosomes, the distance between the DF and DC models and their refinements is about 1% for *T* = 6, but 7–9% for *T* = 4, so the choice of model matters most when admixture is recent. Across all values of *ϕ* and *ρ*_*f*_ */ρ*_*m*_, the distance to the reference decreases from 25– 28% for the DF and DC models to 17–20% for their refinements for ancestral tracts, and from 0.8–3.3% to 0.4–1.8% for migrant tracts. The same holds for the X chromosome (Figure H.4), where the distance decreases from 13–17% to 7–12% for ancestral tracts, and from 0.6–5.4% to 0.3–3.7% for migrant tracts. The refinements therefore reduce the bias with respect to the AP model, but do not remove it when *T*_*P*_ *< T* . In practice, the DC model should generally be used, as its computational efficiency allows for values of *T* ∼ 15 to be reached with acceptable computation times. When admixture is very recent, its hybrid-pedigree refinement should be preferred.

The results in this section can be reproduced with the script `model_comparison.py`, available in the `example/model_comparison` directory of the `tracts 2.0` repository.

## I Optimization pipeline implemented in tracts

### I.1 The Poisson random-field log-likelihood

To evaluate the likelihood of a given demographic model *D*(***θ***) on data, we consider the histogram representation introduced in Appendix F.3. The random variable of interest is therefore *N*_*p,i*_, the number of tracts from population *p* ∈ {1, …, *P*} whose length falls in the *i*-th interval of the predetermined grid. Assuming that tract lengths are independent, we model *N*_*p,i*_ as a Poisson random variable (combining maternally and paternally inherited tracts) whose expectation is given by (64). Such expectation is a function of the phase-type density derived from the CTMC that was chosen to model admixture or, in other words, from the demographic model parameters ***θ***, which determine the former. Consequently, we can write

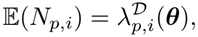

resorting to the classical notation of a Poisson expectation. Tract data will provide a realization *n*_*p,i*_ of *N*_*p,i*_ for each population *p* ∈ {1, …, *P*} and histogram bin *i* ∈ {0, …, *n*−1}. Therefore, the log-likelihood function of *D*(***θ***) will be given by

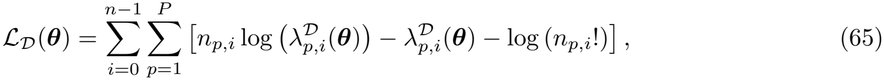

which is to be considered separately for tracts on autosomes, X chromosomes in females and X chromosomes in males, as specified in (58). In what follows, the log-likelihood evaluated on autosomal data will be denoted by 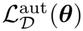. The allosomal log-likelihood, corresponding to the sum of (65) evaluated on allosomal data of female and male individuals, will be denoted by 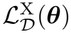.

### I.2 Parameter fixing in optimization

The log-likelihood functions (65) must be optimized over a parameter space whose dimensionality can be large and that increases with the complexity of the demographic model *D*(***θ***). One way to reduce this complexity is to lower the dimensionality of the parameter space by fixing the values of selected parameters during optimization. In `tracts`, we propose two parameter-fixing strategies. The first consists simply of fixing some parameters {*θ*_*k*_}_*k*∈*K*_ at some given values {*θ*_0,*k*_}_*k*∈*K*_ and optimizing the log-likelihood over **Θ** ∩ {*θ*_*k*_ = *θ*_0,*k*_, *k* ∈ *K*}, where **Θ** denotes the feasible region of the problem and *K* a subset of parameter indexes. This is useful, for example, when reoptimizing along a boundary of the feasible region (see Algorithm 5 in Section I.3). The second strategy consists of fixing the values of a subset of parameters so that, at each iteration of COBYLA, the ancestry proportions predicted by the model match those observed in the sample. We describe this strategy in more detail below.

**Figure H.1:**
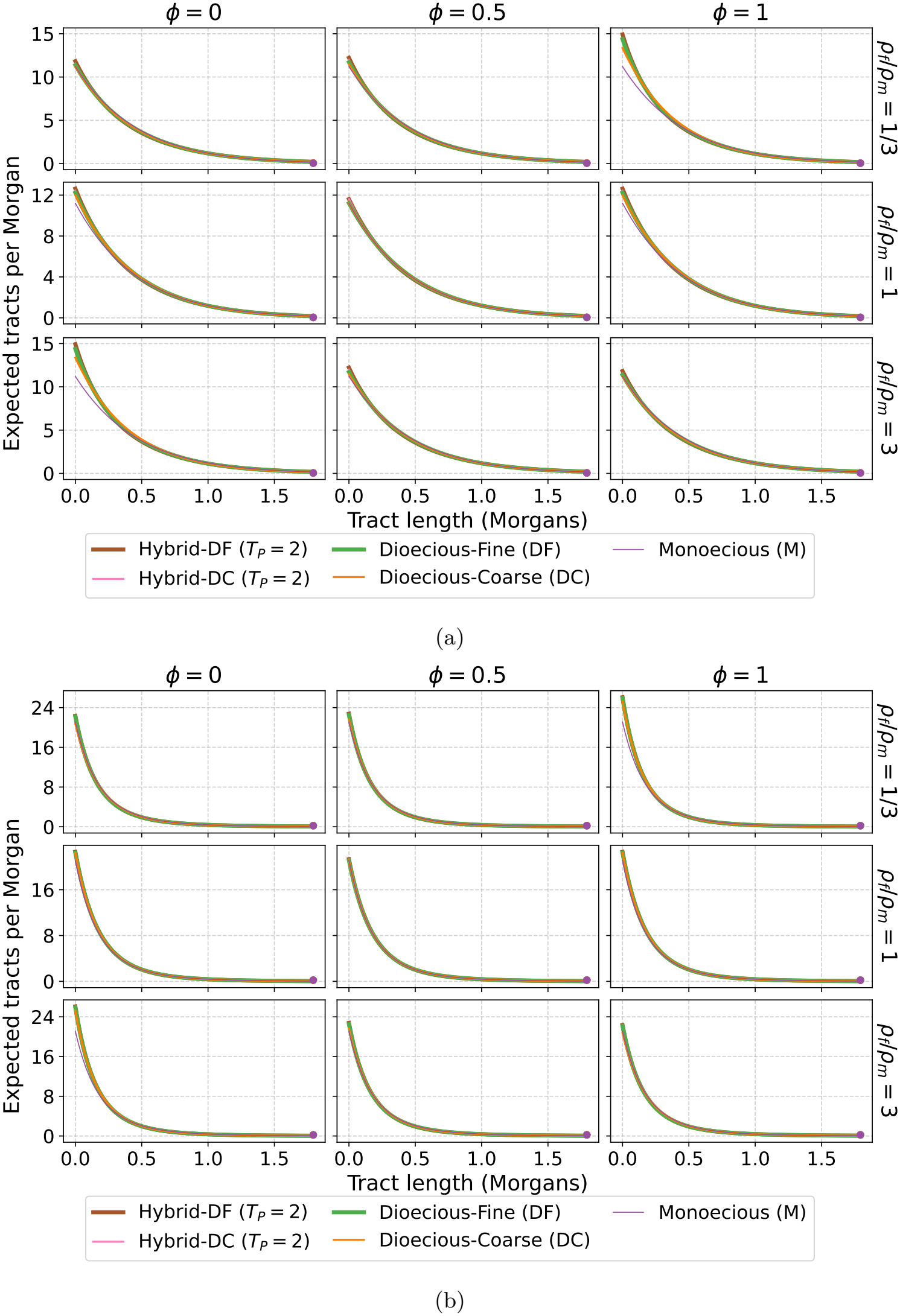
Expected number of tracts per Morgan (Appendix F.3) as a function of tract length on the second chromosome, under the scenario described in Section H, for the models shown in the legend. Tracts correspond to the ancestral (a) and migrant (b) population for *T* = 6. Each row corresponds to a different value of the ratio *ρ*_*f*_ */ρ*_*m*_ ∈ {1*/*3, 1, 3}, and each column represents a different fraction *ϕ* ∈ {0, 0.5, 1}. In the legend, Hybrid-DF and Hybrid-DC stand for the hybrid-pedigree refinements of the DF and DC models respectively. Dots represent the expected number of tracts covering the whole chromosome.

**Figure H.2:**
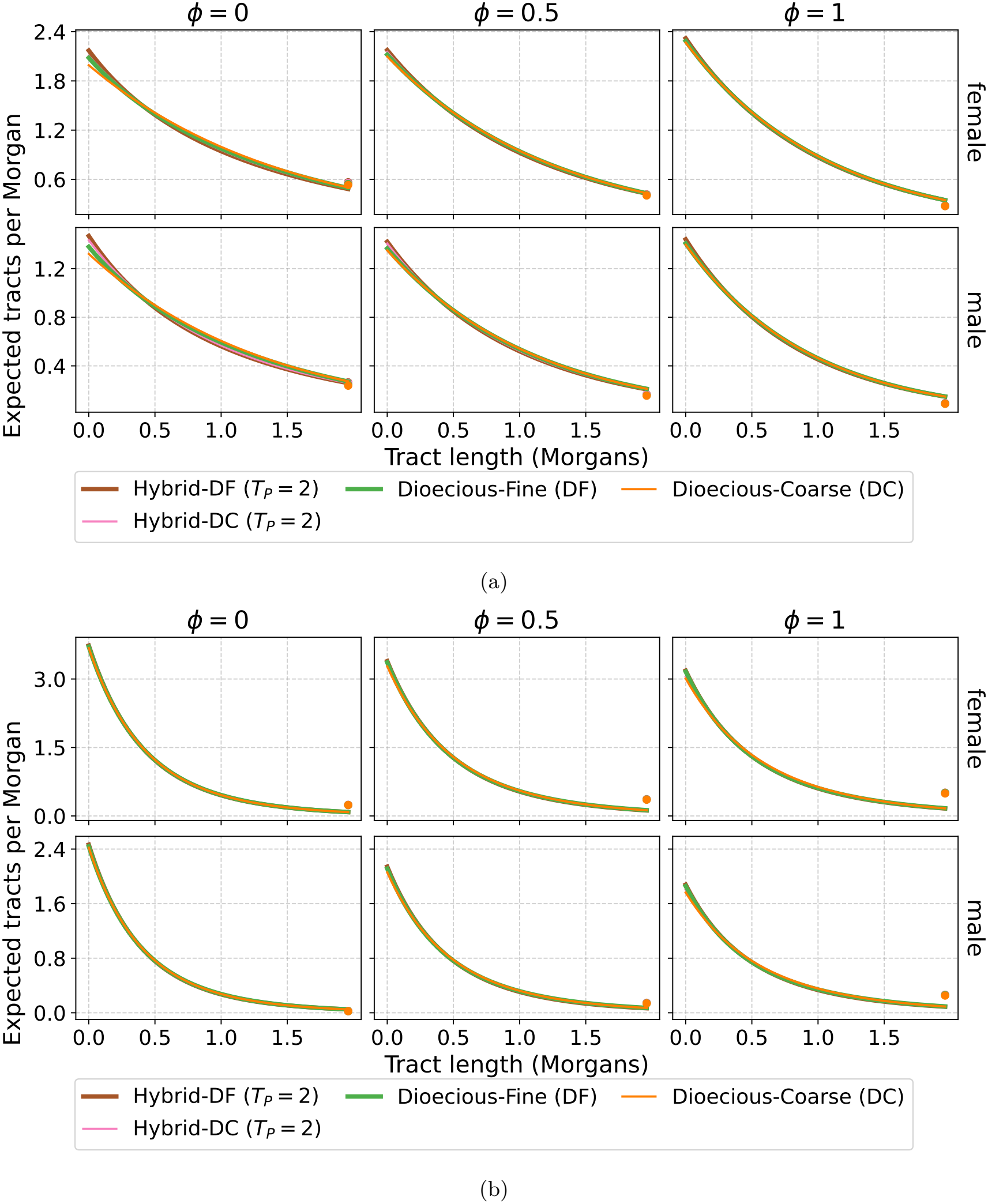
Expected number of tracts per Morgan (Appendix F.3) as a function of tract length on the X chromosome, under the scenario described in Section H, for the models shown in the legend. Tracts correspond to the ancestral (a) and migrant (b) population for *T* = 6. In the first (resp. second) row, the expected tract counts for a female (resp. male) individual are depicted. Each column represents a different fraction *ϕ* ∈ {0, 0.5, 1}. In the legend, Hybrid-DF and Hybrid-DC stand for the hybrid-pedigree refinements of the DF and DC models respectively. Dots represent the expected number of tracts covering the whole chromosome.

**Figure H.3:**
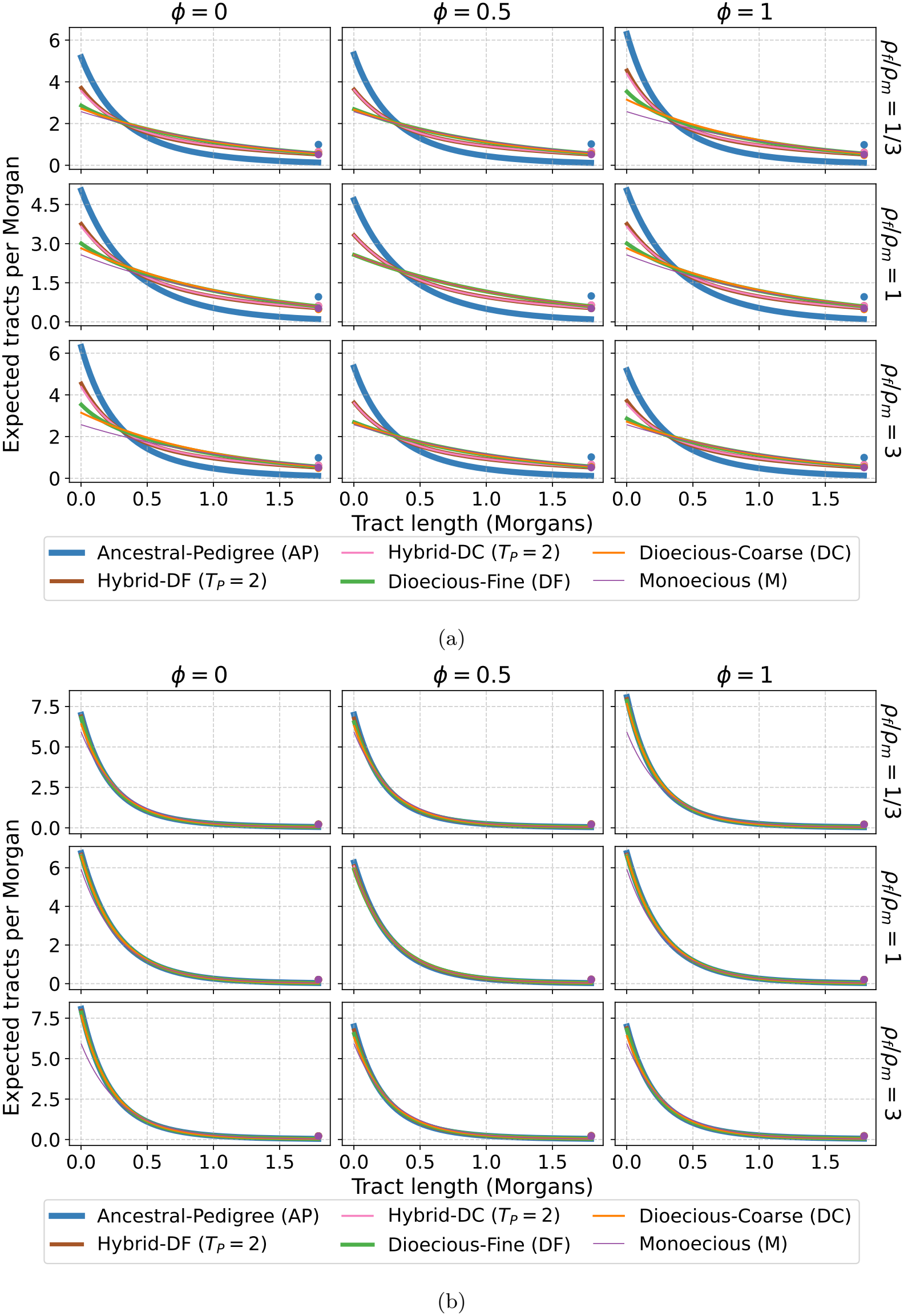
Expected number of tracts per Morgan (Appendix F.3) as a function of tract length on the second chromosome, as in Figure H.1 but for *T* = 4, with the Ancestral-Pedigree (AP) model as a reference. Tracts correspond to the ancestral (a) and migrant (b) population. Dots represent the expected number of tracts covering the whole chromosome.

**Figure H.4:**
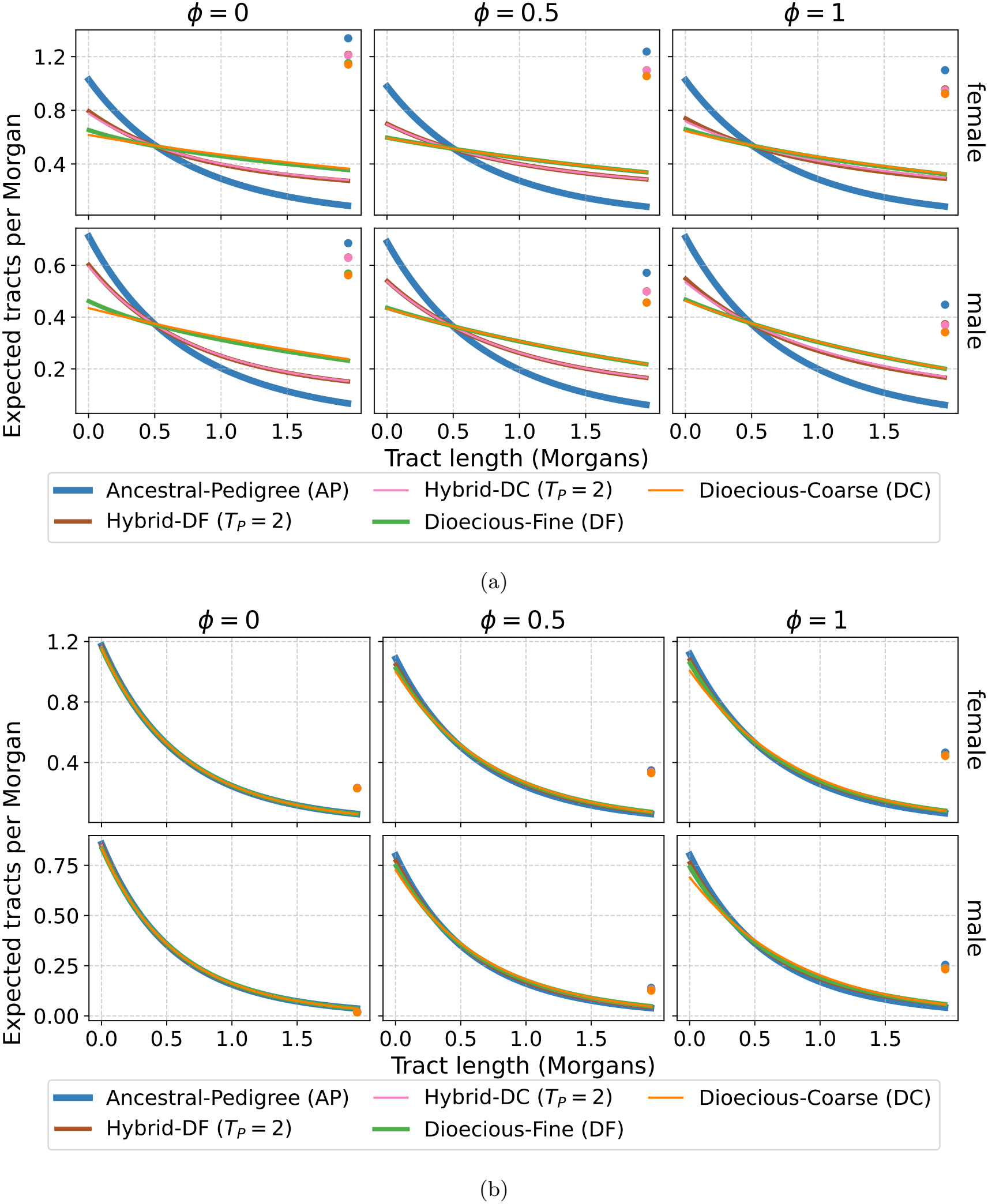
Expected number of tracts per Morgan (Appendix F.3) as a function of tract length on the X chromosome, as in Figure H.2 but for *T* = 4, with the Ancestral-Pedigree (AP) model as a reference. Tracts correspond to the ancestral (a) and migrant (b) population. Dots represent the expected number of tracts covering the whole chromosome.

First, we decompose the parameter vector as ***θ*** = (***θ***_free_, ***θ***_fix_), where ***θ***_free_ denotes the set of parameters that are free to optimize and ***θ***_fix_ denotes the set of parameters that are to be fixed by ancestry proportions. Then, the ancestry proportions predicted by *D*(***θ***) will be denoted by 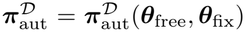 and 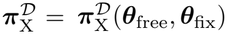 for autosomes and X chromosome, respectively. Recall that these are computed using (55) and (56). The fixing strategy is performed at every trial of the COBYLA algorithm. More precisely, at every trial COBYLA proposes one candidate vector only for the free parameters 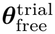. Then, the values of the fixed parameters are derived by solving the following system for ***θ***_fix_:

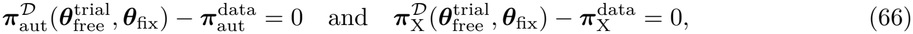

where 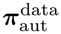 (resp.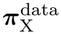) denotes the empirical ancestry proportions that are computed from autosomal (resp. allosomal) tracts data. If 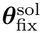 denotes the solution of (66), the algorithm considers 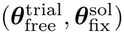 as the full trial point in **Θ**, at which log-likelihood is to be evaluated. Fixing a subset of parameters by ancestry proportions often reduces the computation time when running `tracts`. However, as this constrains the optimization problem, it may make it more difficult for the optimizer to reach a good optimum. In practice, this often results in a lower likelihood compared to leaving all parameters free.

### I.3 Optimization algorithms

In this section, we present the algorithms that make up the full optimization pipeline presented in Section 4.2. Algorithm 1 draws starting vectors uniformly within user-specified bounds *B*_0_ and discards infeasible ones. It fails if fewer than *N*_res_ of at most *N*_0_ = max(1000, 100*N*_res_) draws are feasible. Parameters fixed by value or by ancestry proportions are not sampled. Algorithm 2 is a standard multi-start strategy: it runs a local optimizer from each of *N*_res_ feasible starting points (Algorithm 1) and returns the highest-likelihood local optimum found. Algorithm 3 corresponds to the two-step optimization strategy. In the first step, each free sex-bias parameter is held fixed at a single value, common to all restarts: its starting value if the user specifies a single value, the midpoint of its starting interval if an interval is specified, and the midpoint of its admissibility bounds otherwise. Only the remaining (time and rate) coordinates are sampled and locally optimized, against a likelihood computed from autosomal data only. In Algorithm 3, we use *B*^SB^ to denote the admissibility bounds of the sex-bias parameters. Since these bounds default to [−1, 1], sex-bias parameters are fixed at 0 during step 1 if neither starting values nor bounds are specified for them. At the end of step 1, the algorithm keeps the best of its *N*_res_ restarts. If there is no X chromosome data to inform sex-bias, or if no sex-bias parameter is free (they are all fixed by value or ancestry), the procedure stops there and returns the current optimal parameters. Otherwise it moves to a second step in which time and rate parameters are now frozen at their optimal values found in step 1, and the sex-bias coordinates are sampled using Algorithm 1. These parameters are then locally optimized against the allosomal likelihood (here, the user can choose to consider both autosomal and allosomal likelihood). At the end of step 2, the algorithm keeps the best of its restarts. Algorithm 4 reruns the configured optimizer from the current estimate, and repeats while the log-likelihood improves by more than *ε*_*ℓ*_. A repetition whose log-likelihood decreases by more than *ε*_*ℓ*_ is discarded. It runs only if X chromosome data are available and some sex-bias parameter is free.

Algorithm 5 addresses the limitation of COBYLA when converging onto a boundary of the feasible region and being unable to continue searching along it. The procedure repeats a fix-and-reoptimize cycle for as long as doing so keeps improving the log-likelihood. At the start of each cycle, the algorithm checks which sex-bias parameters (including the one corresponding to the implicit population, defined in Section 4.1) lie within a tolerance *ε*_bd_ of ±1. If some of them do, every directly-optimized parameter found at its boundary is permanently pinned at ±*ζ*_bd_, where *ζ*_bd_ *<* 1 is a value close to one (*ε*_bd_ = 0.1 and *ζ*_bd_ = 0.999 by default). If the implicit population’s sex-bias parameter is at the boundary, the procedure tries to reparametrize the model by declaring a different implicit source population, provided that its sex-bias parameter is not itself at a boundary. If this is possible, the algorithm reoptimizes once more from the current best point with the boundary-hitting parameters held fixed, which lets the optimizer continue moving in the remaining free directions. If the log-likelihood has improved, the new result is accepted and the whole check is repeated from scratch, continuing until either no sex-bias parameter remains free to check, no further improvement is found, or no boundary hit can be resolved. All of the previous strategies are combined into Algorithm 6, which implements the full optimization pipeline of `tracts`.

#### Algorithm 1

Starting parameters sampling

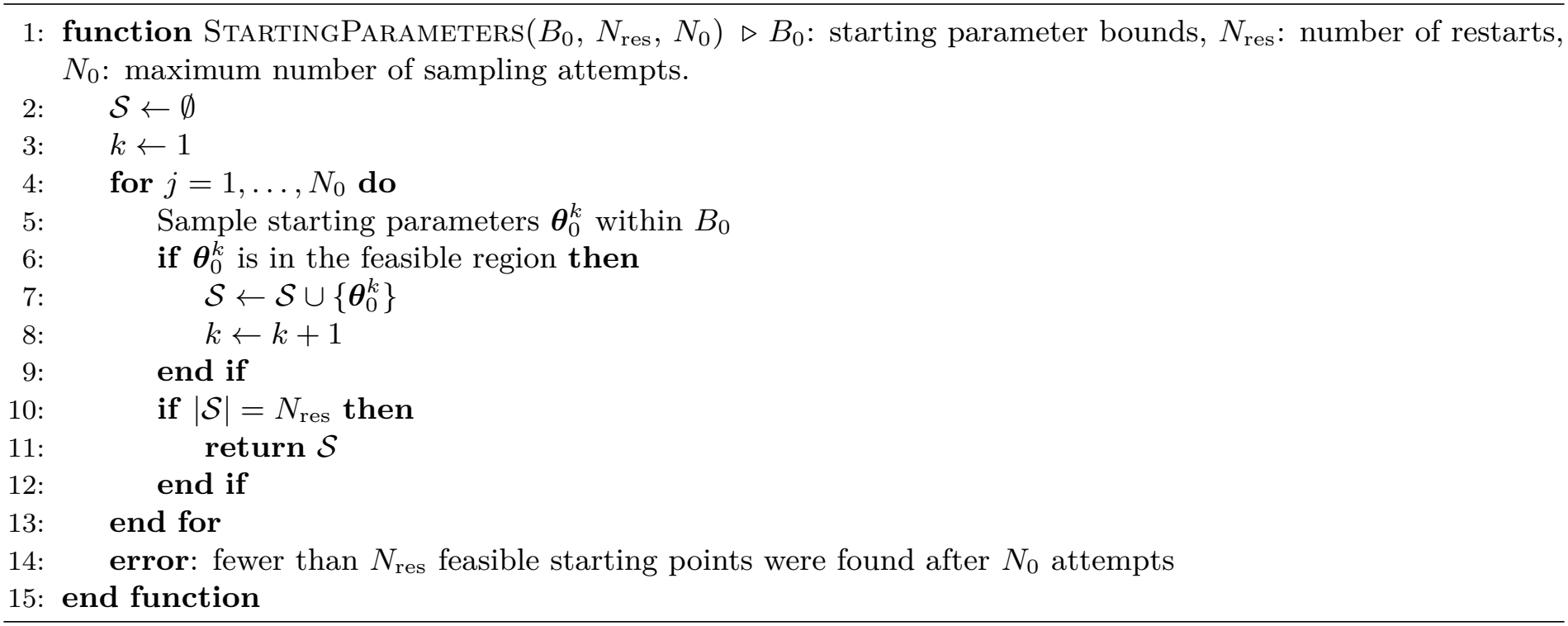

#### Algorithm 2

Single-step optimization

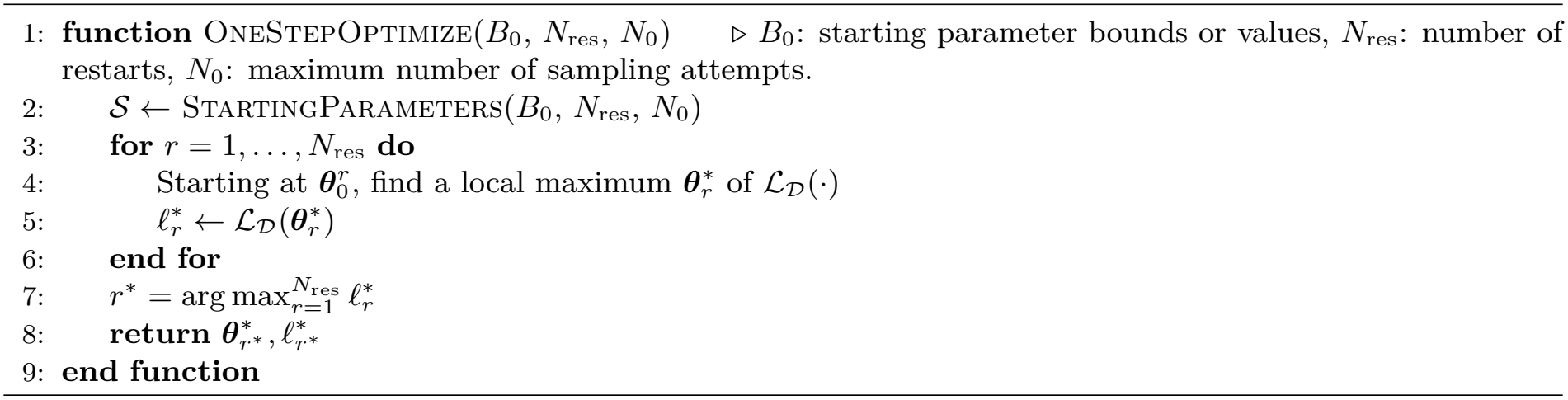

#### Algorithm 3

Two-step optimization

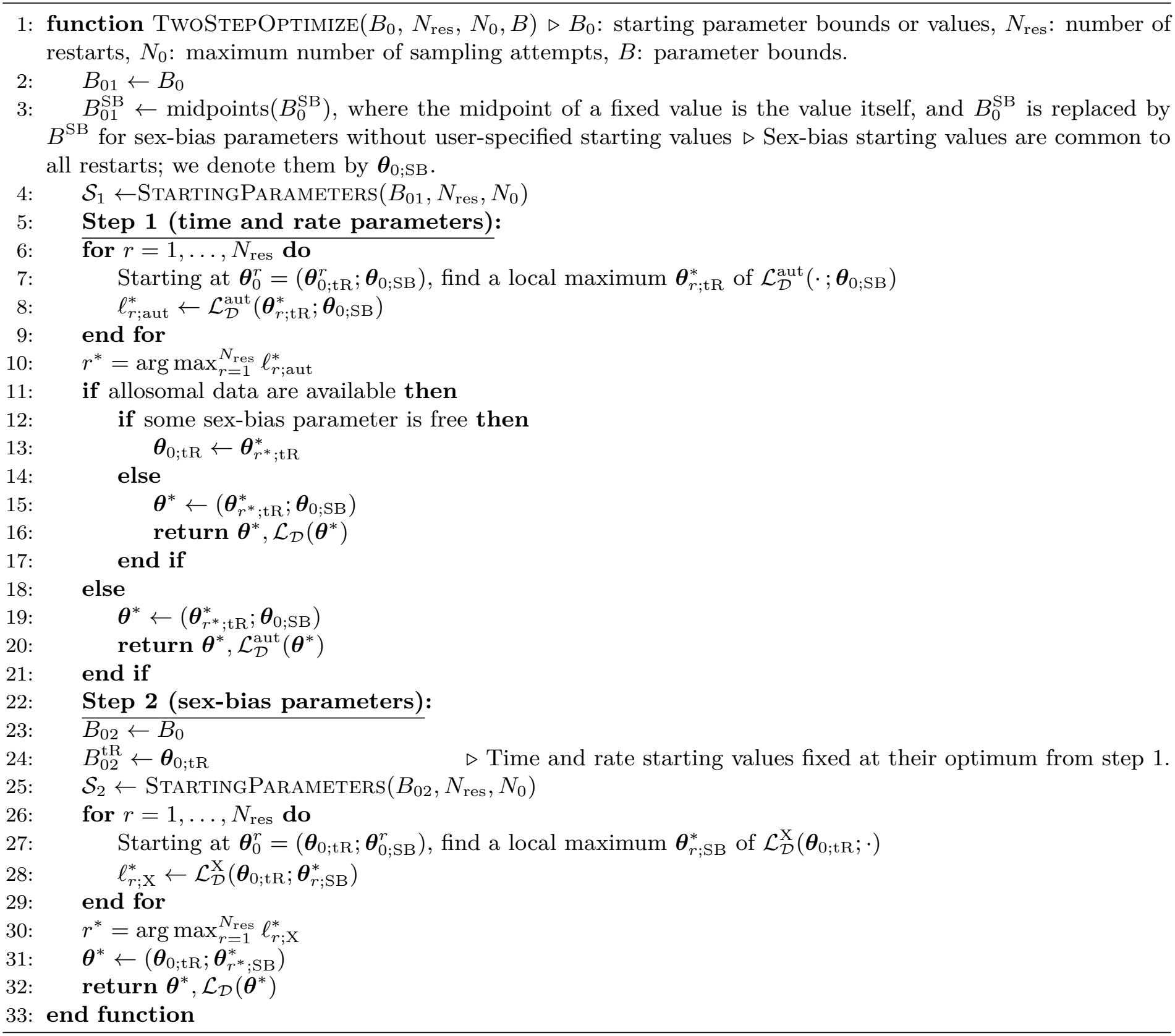

#### Algorithm 4

Sex-bias reoptimization

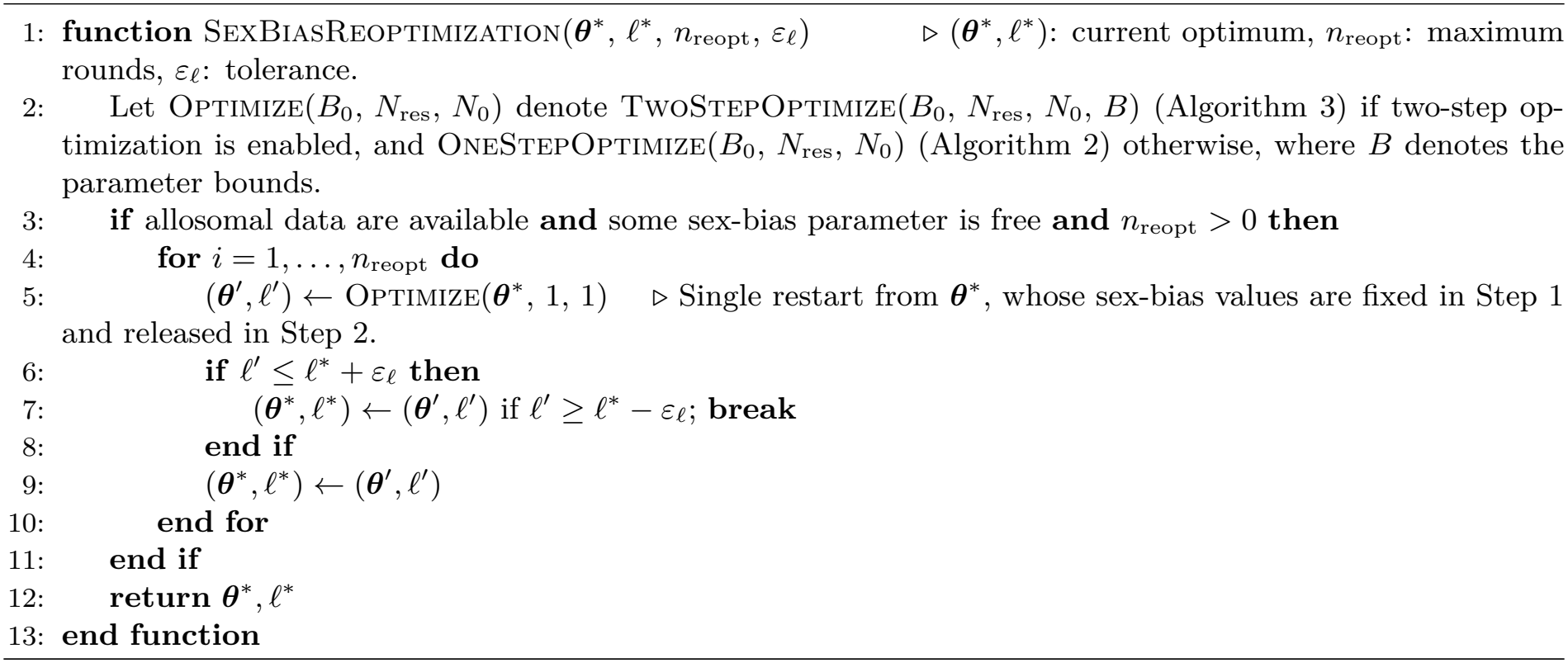

#### Algorithm 5

Boundary reoptimization

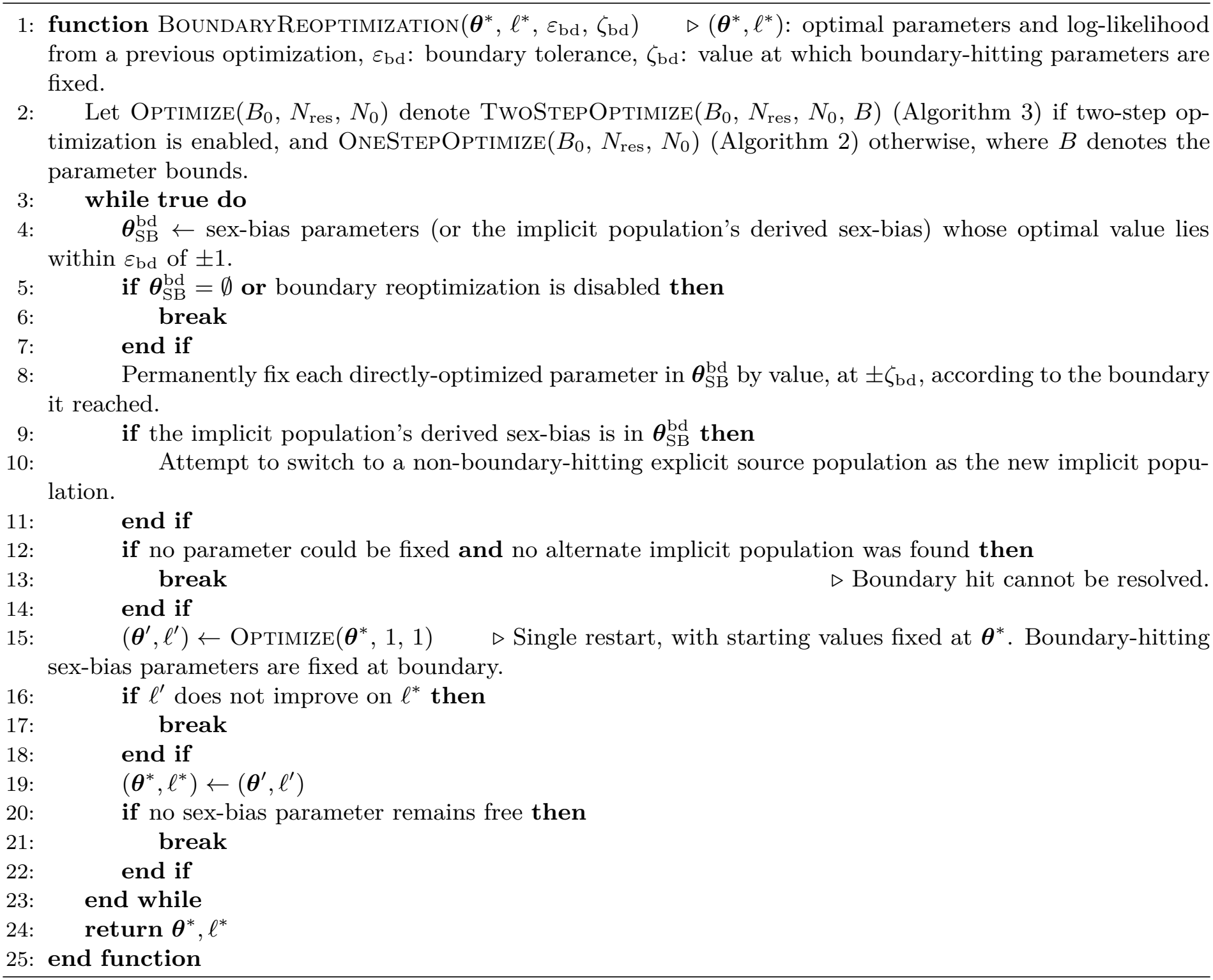

#### Algorithm 6

Overall optimization strategy in tracts

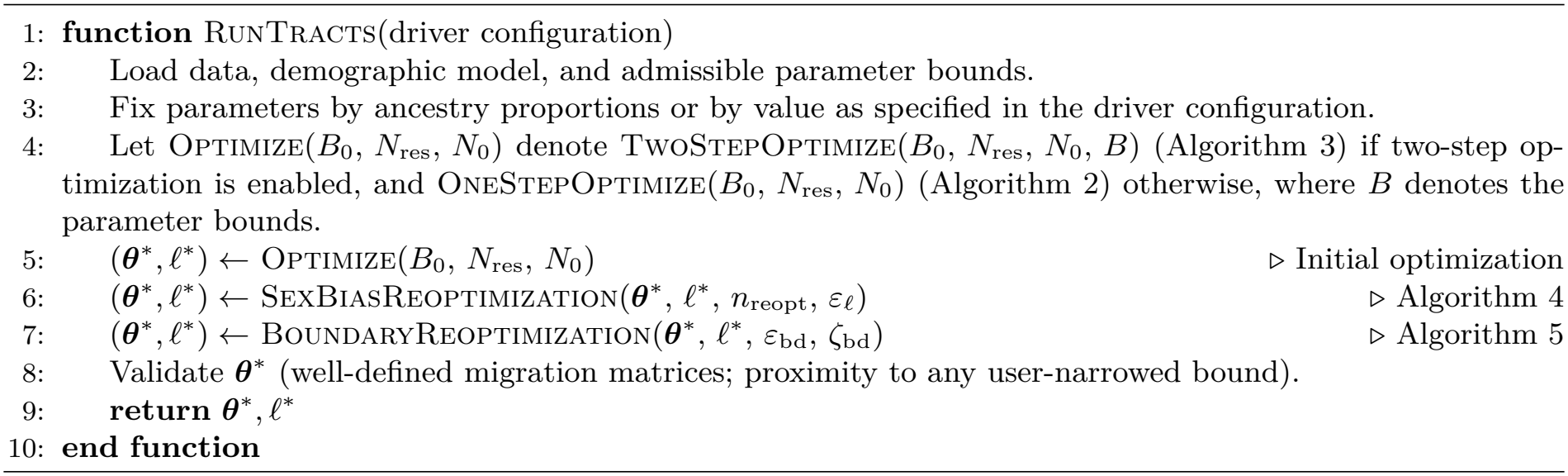

## J Supplementary results

### J.1 Supplementary results of Section 5

**Table J.1:** Observed and predicted tract counts on the autosomes and the X chromosome for the six admixed populations. For each population, predicted counts are given under a single-pulse model and under an alternative admixture model.

|  |  | Autosomes |  |  | X chromosome |  |  |
| Population | Counts | EUR | AMR | AFR | EUR | AMR | AFR |
|---|---|---|---|---|---|---|---|
| ACB | Observed | 3435.0 | 101.0 | 6741.0 | 81.0 | 6.0 | 203.0 |
|  | Single pulse (ppp) | 3273.3 | 90.8 | 6868.0 | 71.9 | 3.9 | 198.7 |
|  | Three pulses (ppx_xxp_pxx) | 3320.8 | 113.1 | 6822.9 | 78.6 | 3.9 | 201.5 |
| ASW | Observed | 3166.0 | 264.0 | 4800.0 | 97.0 | 10.0 | 164.0 |
|  | Single pulse (ppp) | 3065.8 | 256.7 | 4904.2 | 92.1 | 9.1 | 149.2 |
|  | Three pulses (ppx_xxp_pxx) | 3072.9 | 275.8 | 4861.3 | 89.6 | 7.3 | 150.5 |
| CLM | Observed | 12 715.0 | 10 246.0 | 3334.0 | 419.0 | 387.0 | 131.0 |
|  | Single pulse (ppp) | 13 360.6 | 9608.0 | 3226.7 | 394.6 | 323.7 | 115.1 |
|  | Continuous migration (ccc) | 13 062.8 | 9899.4 | 3318.4 | 408.2 | 370.8 | 128.2 |
| MXL | Observed | 7363.0 | 7470.0 | 1645.0 | 198.0 | 242.0 | 57.0 |
|  | Single pulse (ppp) | 7409.4 | 7555.3 | 1571.0 | 181.7 | 226.0 | 51.4 |
|  | Continuous migration with a founding pulse (ccp) | 7403.3 | 7387.4 | 1659.9 | 166.6 | 215.9 | 54.4 |
| PEL | Observed | 6563.0 | 8747.0 | 1045.0 | 141.0 | 239.0 | 42.0 |
|  | Single pulse (ppp) | 6073.8 | 9200.5 | 992.5 | 125.3 | 244.1 | 35.0 |
|  | Continuous migration with a founding pulse (pcc) | 6307.0 | 9086.6 | 1011.0 | 137.0 | 246.4 | 34.4 |
| PUR | Observed | 14 436.0 | 8244.0 | 6447.0 | 526.0 | 346.0 | 262.0 |
|  | Single pulse (ppp) | 15 282.5 | 7502.0 | 6114.9 | 456.4 | 254.7 | 209.3 |
|  | Continuous migration with a founding pulse (cpc) | 14 779.0 | 7946.5 | 6393.0 | 467.7 | 326.5 | 248.8 |

**Table J.2:**
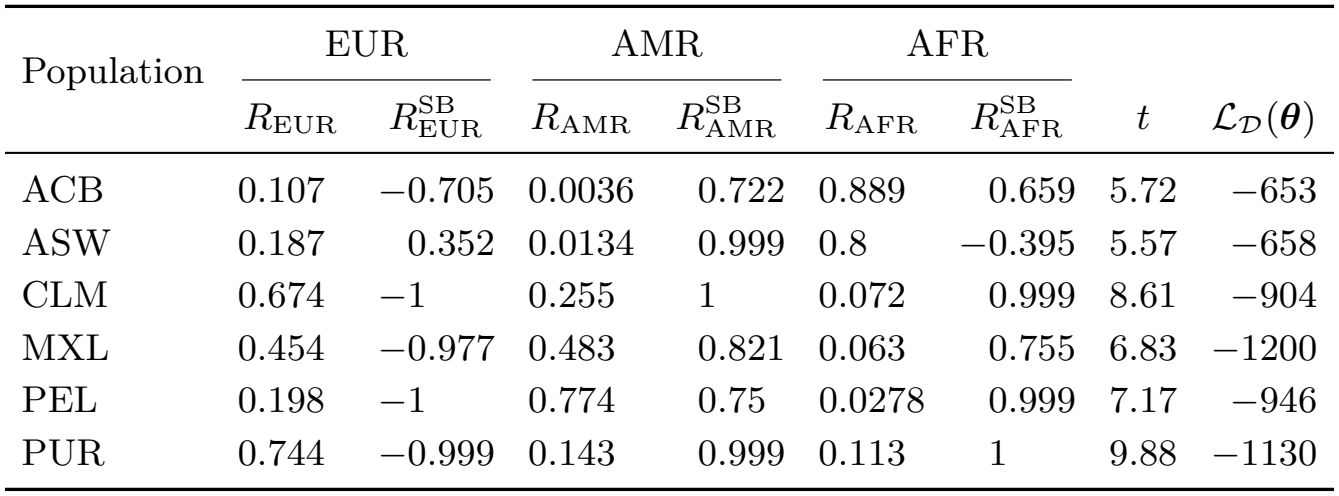
Best-fit parameters for the six admixed populations, inferred using a single-pulse model in which the three source populations contribute at a single admixture event *t* generations ago.

**Figure J.1:**
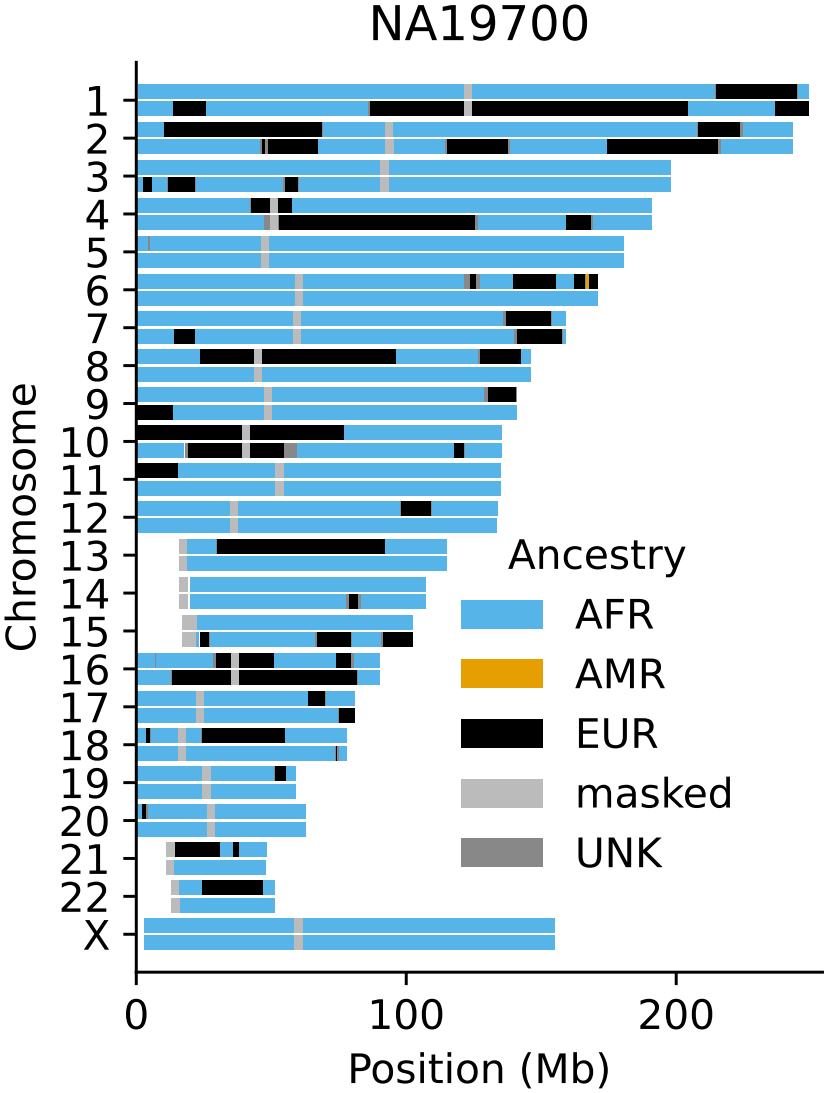
A karyogram visualization of local ancestry inferred in [33] using RFMix for ASW individual NA19700.

**Table J.3:** Observed and predicted ancestry proportions on the autosomes and the X chromosome for the six admixed populations. For each population, predicted proportions are given under a single-pulse model and under an alternative admixture model.

|  |  | Autosomes |  |  | X chromosome |  |  |
| Population | Proportions | EUR | AMR | AFR | EUR | AMR | AFR |
|---|---|---|---|---|---|---|---|
| ACB | Observed | 0.1143 | 0.0011 | 0.8847 | 0.0687 | 0.0011 | 0.9302 |
|  | Single pulse (ppp) | 0.1072 | 0.0036 | 0.8892 | 0.0820 | 0.0045 | 0.9135 |
|  | Three pulses (ppx_xxp_pxx) | 0.1120 | 0.0016 | 0.8863 | 0.0887 | 0.0020 | 0.9093 |
| ASW | Observed | 0.1954 | 0.0098 | 0.7948 | 0.1655 | 0.0063 | 0.8282 |
|  | Single pulse (ppp) | 0.1869 | 0.0134 | 0.7997 | 0.2088 | 0.0179 | 0.7733 |
|  | Three pulses (ppx_xxp_pxx) | 0.1931 | 0.0097 | 0.7971 | 0.1754 | 0.0137 | 0.8109 |
| CLM | Observed | 0.6596 | 0.2655 | 0.0748 | 0.5187 | 0.3909 | 0.0904 |
|  | Single pulse (ppp) | 0.6735 | 0.2545 | 0.0720 | 0.5647 | 0.3393 | 0.0960 |
|  | Continuous migration (ccc) | 0.6657 | 0.2621 | 0.0723 | 0.5152 | 0.3873 | 0.0974 |
| MXL | Observed | 0.4676 | 0.4937 | 0.0387 | 0.3323 | 0.6275 | 0.0402 |
|  | Single pulse (ppp) | 0.4542 | 0.4828 | 0.0630 | 0.3062 | 0.6149 | 0.0788 |
|  | Continuous migration with a founding pulse (ccp) | 0.4711 | 0.4884 | 0.0405 | 0.3136 | 0.6389 | 0.0475 |
| PEL | Observed | 0.2130 | 0.7574 | 0.0296 | 0.1196 | 0.8357 | 0.0447 |
|  | Single pulse (ppp) | 0.1983 | 0.7739 | 0.0278 | 0.1325 | 0.8304 | 0.0371 |
|  | Continuous migration with a founding pulse (pcc) | 0.2021 | 0.7611 | 0.0368 | 0.1225 | 0.8284 | 0.0492 |
| PUR | Observed | 0.7330 | 0.1383 | 0.1288 | 0.6104 | 0.2195 | 0.1701 |
|  | Single pulse (ppp) | 0.7441 | 0.1426 | 0.1133 | 0.6589 | 0.1901 | 0.1510 |
|  | Continuous migration with a founding pulse (cpc) | 0.7394 | 0.1366 | 0.1241 | 0.6005 | 0.2258 | 0.1737 |

**Figure J.2:**
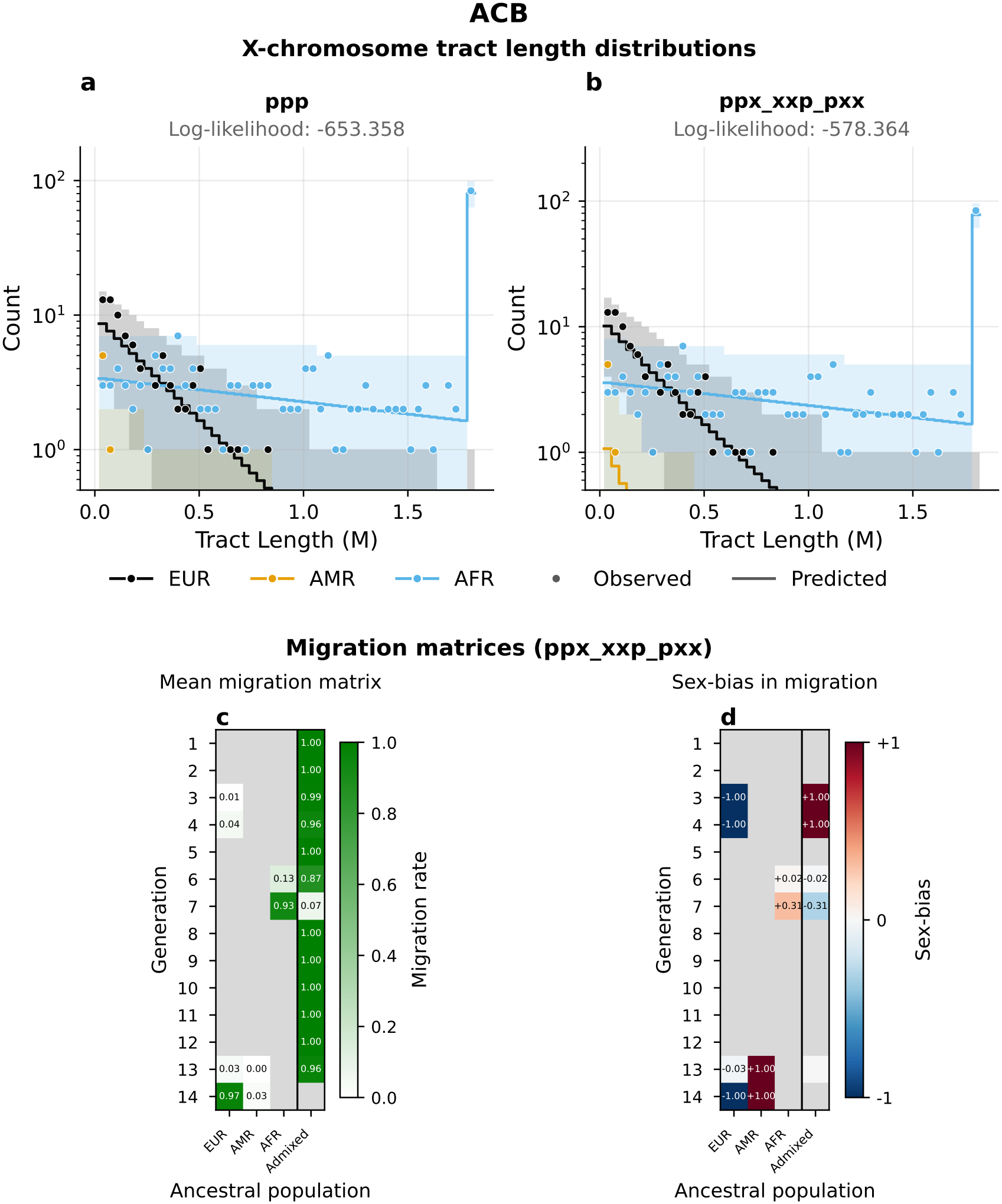
X chromosome tract length distributions and inferred migration matrices for the ACB population. (a, b) Observed and predicted X chromosome tract length distributions under (a) the single-pulse model (ppp) and (b) the three-pulse model (ppx_xxp_pxx). For each source population, dots show the observed number of ancestry tracts in each length bin, pooled over the X chromosomes of all individuals. Lines show the expected counts under the maximum-likelihood parameters, and shaded areas the corresponding 95% Poisson prediction intervals. (c, d) Maximum-likelihood migration matrices under the three-pulse model (ppx_xxp_pxx): (c) mean migration rate *R*_*p*_(*t*), as defined in (R), and (d) sex-bias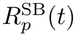, as defined in (SB), for each source population *p* (columns) and generation *t* before present (rows). Positive (resp. negative) sex-bias values indicate female- (resp. male-) biased migration.

**Figure J.3:**
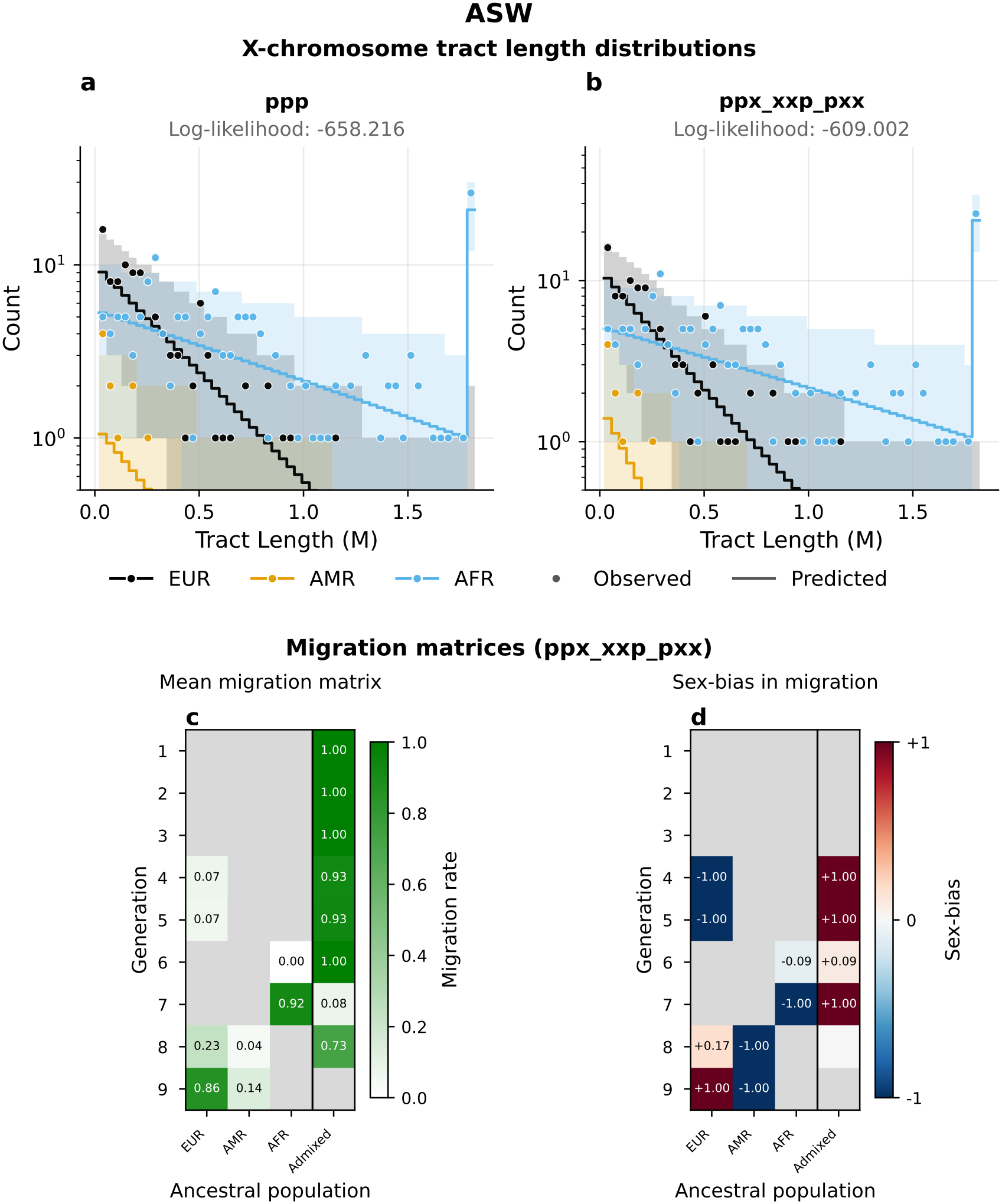
X chromosome tract length distributions and inferred migration matrices for the ASW population. (a, b) Observed and predicted X chromosome tract length distributions under (a) the single-pulse model (ppp) and (b) the three-pulse model (ppx_xxp_pxx). For each source population, dots show the observed number of ancestry tracts in each length bin, pooled over the X chromosomes of all individuals. Lines show the expected counts under the maximum-likelihood parameters, and shaded areas the corresponding 95% Poisson prediction intervals. (c, d) Maximum-likelihood migration matrices under the three-pulse model (ppx_xxp_pxx): (c) mean migration rate *R*_*p*_(*t*), as defined in (R), and (d) sex-bias 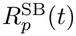, as defined in (SB), for each source population *p* (columns) and generation *t* before present (rows). Positive (resp. negative) sex-bias values indicate female- (resp. male-) biased migration.

**Figure J.4:**
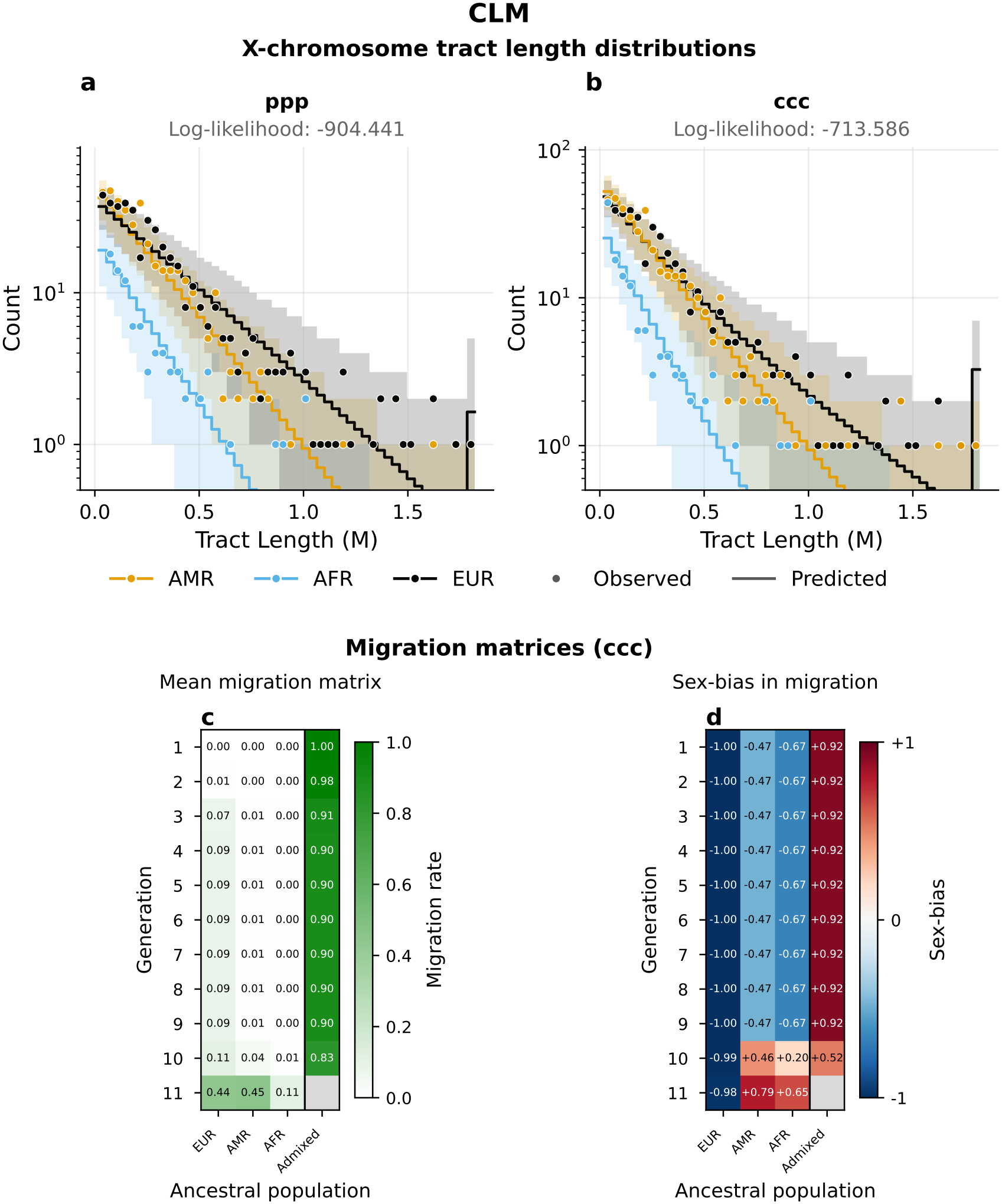
X chromosome tract length distributions and inferred migration matrices for the CLM population. (a, b) Observed and predicted X chromosome tract length distributions under (a) the single-pulse model (ppp) and (b) the continuous-migration model (ccc). For each source population, dots show the observed number of ancestry tracts in each length bin, pooled over the X chromosomes of all individuals. Lines show the expected counts under the maximum-likelihood parameters, and shaded areas the corresponding 95% Poisson prediction intervals. (c, d) Maximum-likelihood migration matrices under the continuous-migration model (ccc): (c) mean migration rate *R*_*p*_(*t*), as defined in (R), and (d) sex-bias 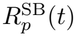, as defined in (SB), for each source population *p* (columns) and generation *t* before present (rows). Positive (resp. negative) sex-bias values indicate female- (resp. male-) biased migration.

**Figure J.5:**
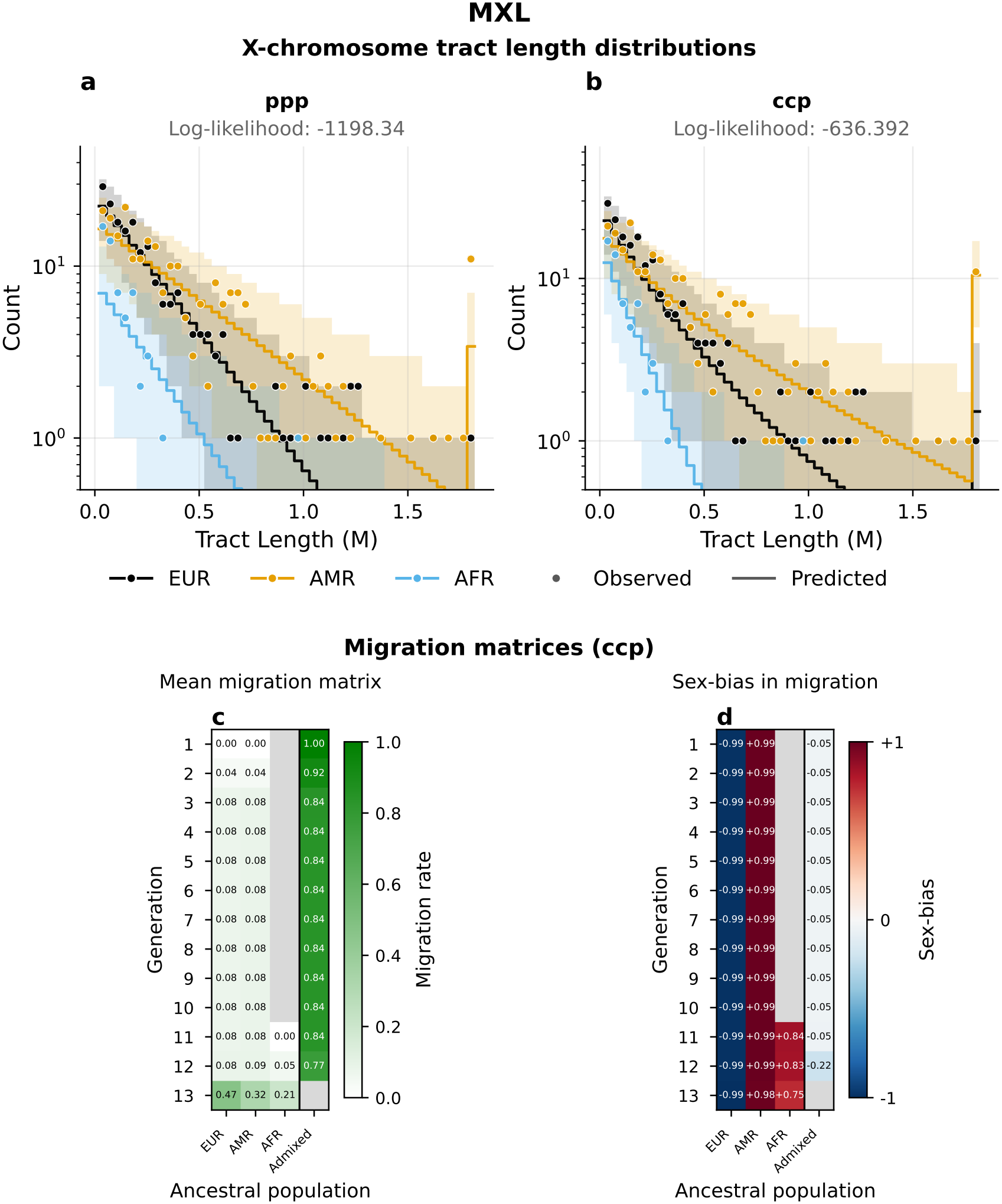
X chromosome tract length distributions and inferred migration matrices for the MXL population. (a, b) Observed and predicted X chromosome tract length distributions under (a) the single-pulse model (ppp) and (b) the continuous-migration with a founding pulse model (ccp). For each source population, dots show the observed number of ancestry tracts in each length bin, pooled over the X chromosomes of all individuals. Lines show the expected counts under the maximum-likelihood parameters, and shaded areas the corresponding 95% Poisson prediction intervals. (c, d) Maximum-likelihood migration matrices under the continuous-migration with a founding pulse model (ccp): (c) mean migration rate *R*_*p*_(*t*), as defined in (R), and (d) sex-bias 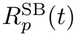, as defined in (SB), for each source population *p* (columns) and generation *t* before present (rows). Positive (resp. negative) sex-bias values indicate female- (resp. male-) biased migration.

**Figure J.6:**
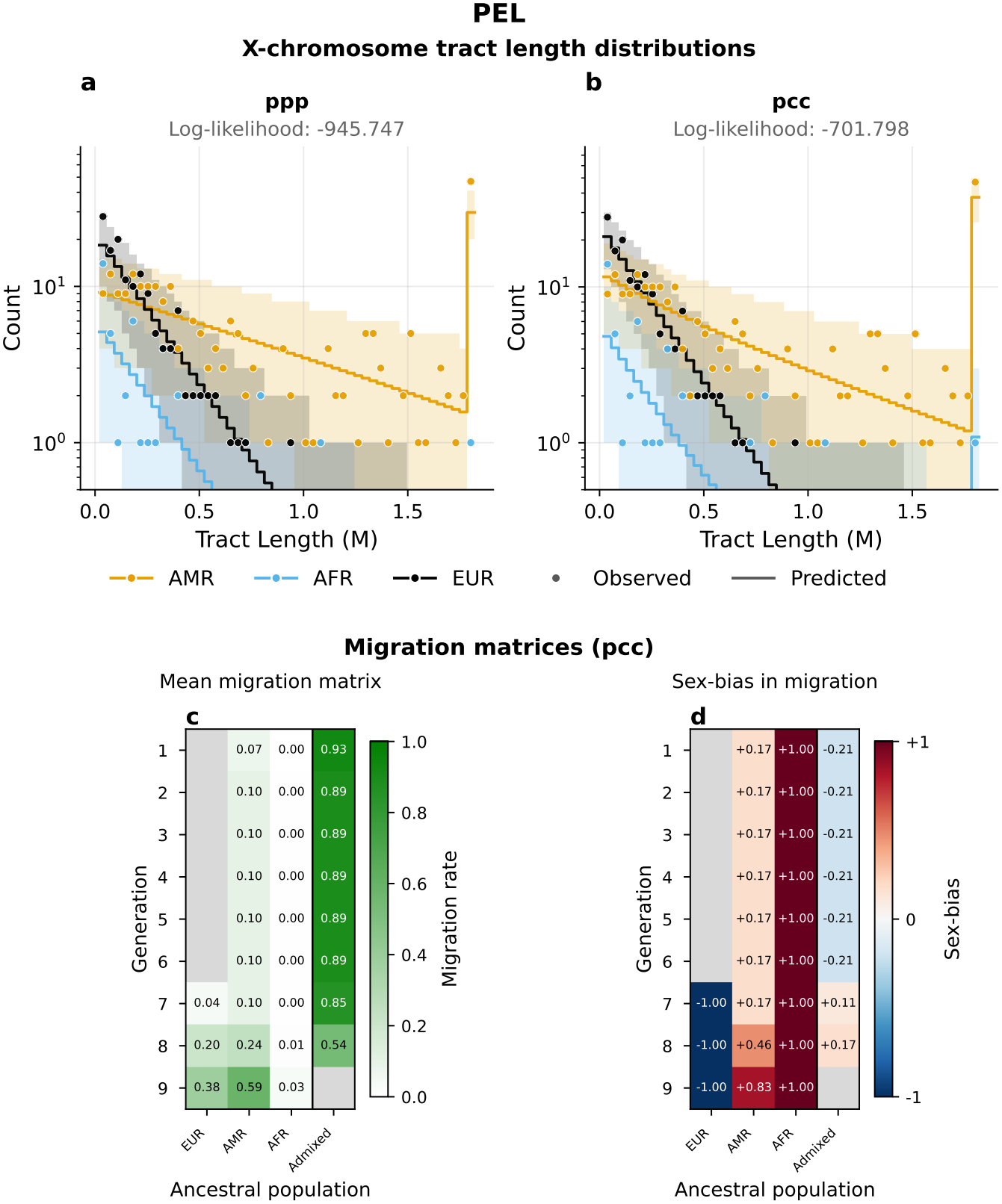
X chromosome tract length distributions and inferred migration matrices for the PEL population. (a, b) Observed and predicted X chromosome tract length distributions under (a) the single-pulse model (ppp) and (b) the continuous-migration with a founding pulse model (pcc). For each source population, dots show the observed number of ancestry tracts in each length bin, pooled over the X chromosomes of all individuals. Lines show the expected counts under the maximum-likelihood parameters, and shaded areas the corresponding 95% Poisson prediction intervals. (c, d) Maximum-likelihood migration matrices under the continuous-migration with a founding pulse model (pcc): (c) mean migration rate *R*_*p*_(*t*), as defined in (R), and (d) sex-bias 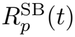, as defined in (SB), for each source population *p* (columns) and generation *t* before present (rows). Positive (resp. negative) sex-bias values indicate female- (resp. male-) biased migration.

**Figure J.7:**
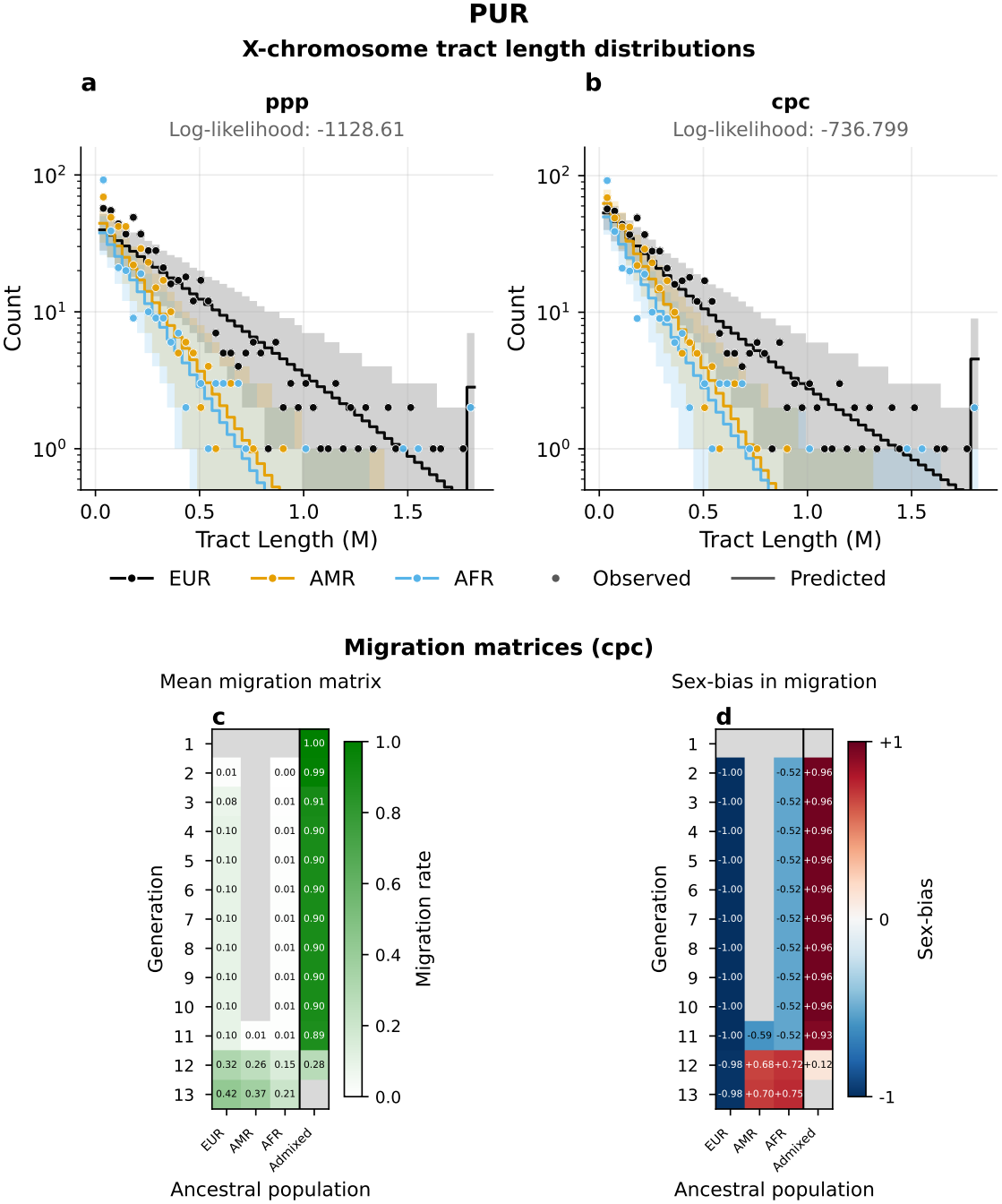
X chromosome tract length distributions and inferred migration matrices for the PUR population. (a, b) Observed and predicted X chromosome tract length distributions under (a) the single-pulse model (ppp) and (b) the continuous-migration with a founding pulse model (cpc). For each source population, dots show the observed number of ancestry tracts in each length bin, pooled over the X chromosomes of all individuals. Lines show the expected counts under the maximum-likelihood parameters, and shaded areas the corresponding 95% Poisson prediction intervals. (c, d) Maximum-likelihood migration matrices under the continuous-migration with a founding pulse model (cpc): (c) mean migration rate *R*_*p*_(*t*), as defined in (R), and (d) sex-bias 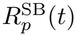, as defined in (SB), for each source population *p* (columns) and generation *t* before present (rows). Positive (resp. negative) sex-bias values indicate female- (resp. male-) biased migration.

**Figure J.8:**
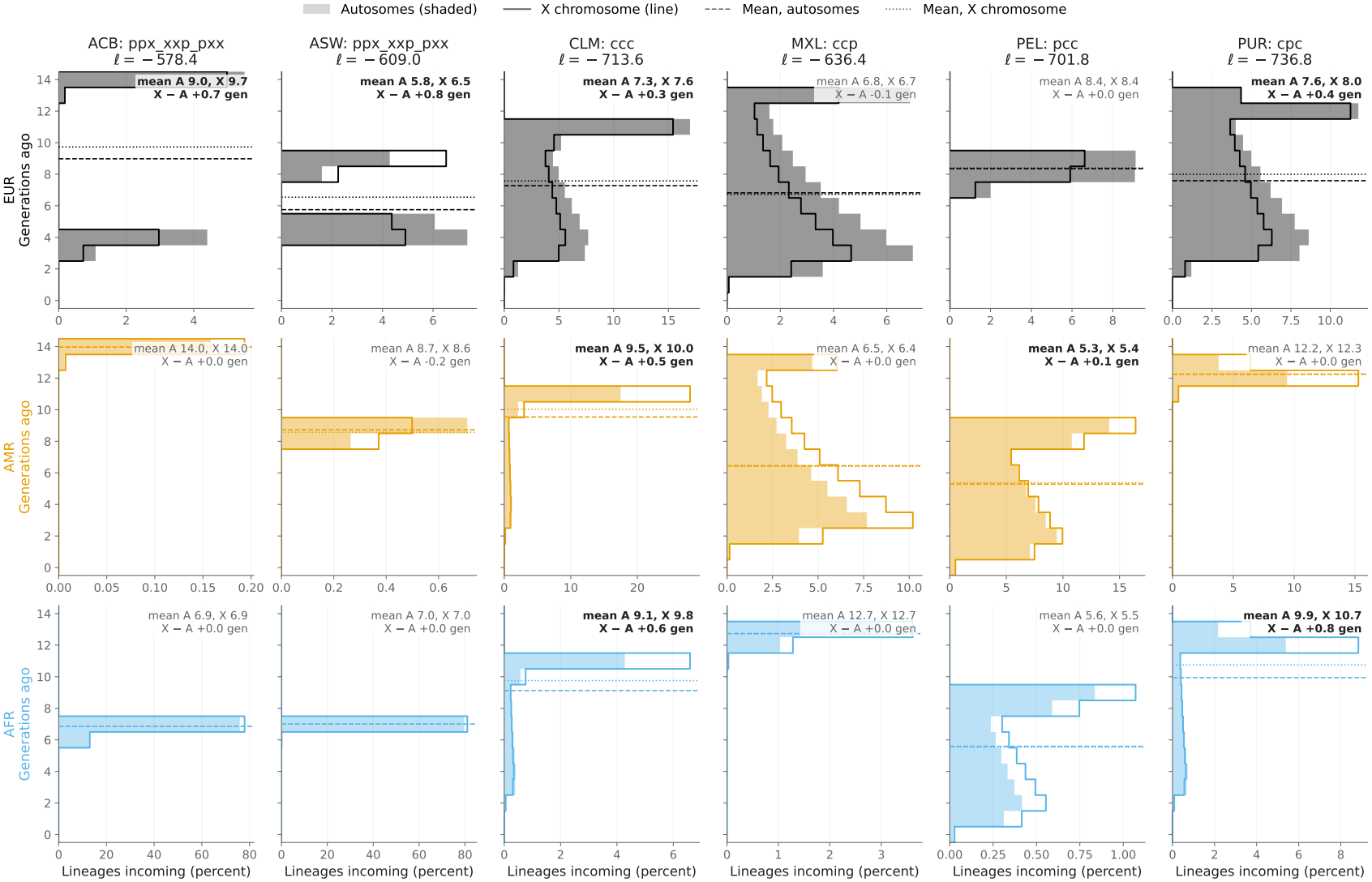
Distribution of migration times inferred for the six populations, under the same models as Figure 6 (model with the highest log-likelihood for each population). Columns correspond to the admixed populations and rows to the source populations. Each panel shows the percentage of present-day lineages of the admixed population that, traced back in time, reach a migrant from the corresponding source population at each generation before present (vertical axis), for the autosomes (shaded) and the X chromosome (solid line). Dashed and dotted horizontal lines mark the mean migration time on the autosomes (A) and on the X chromosome (X), respectively. The difference X−A (in generations) is reported in each panel, in bold when the X chromosome mean is older.

### J.2 Analysis of Section 5 using the DC model for autosomal admixture

We repeated the analyses of Section 5 with the autosomal tract length distribution computed under the DC model instead of the M model, keeping the DC_X_(*ξ*) model for the X chromosome. The DC model accounts for sex-specific transmission on the autosomes and is therefore better suited than the M model when migration is strongly sex-biased (Appendix H), but its likelihood is more expensive to evaluate. Instead of repeating the search over multiple sampled starting points (Algorithm 1), we therefore used a *hot start*: for each population and demographic model, the DC optimization was initialized at the maximum-likelihood parameters ***θ***^*^ of the corresponding M-model fit in Section 5. All other optimization settings were identical to those of the M-model fits. The DC model thus refines the M-model estimates, which serve as a first approximation. As a consequence, the DC estimates reported here are local optima close to the M-model optima, and a better optimum of the DC likelihood far from ***θ***^*^ would not be detected. Table J.4 compares the best-fit single-pulse parameters under both autosomal models, and Tables J.5 and J.6 do the same for the multi-pulse and continuous-migration models. Overall, the inferred demographic histories are robust to the choice of autosomal admixture model: admixture times and migration rates change only slightly, and no sex-bias parameter changes sign, so both models infer the same direction of sex-bias for every source population and migration event. The largest differences are found in the ASW three-pulse model, where the founding event is more European (0.92 instead of 0.86) and the later AFR and EUR pulses are smaller and more recent (Section 5), and in the PEL continuous-migration model, where the DC fit infers a larger EUR pulse (0.146 instead of 0.133) and continuous migration ending slightly earlier (1.37 instead of 1.27 generations ago).

**Table J.4:** Best-fit parameters of the single-pulse model (ppp) for the six admixed populations, with the autosomal tract length distribution computed under the M model and under the DC model hot-started from the M optimum.

| Population | Model | EUR |  | AMR |  | AFR |  |  |  |
|  |  | *R*<sub>EUR</sub> | *R*<sub>EUR</sub><sup>SB</sup> | *R*<sub>AMR</sub> | *R*<sub>AMR</sub><sup>SB</sup> | *R*<sub>AFR</sub> | *R*<sub>AFR</sub><sup>SB</sup> | *t* | ℒ<sub>𝒟</sub>(***θ***) |
|---|---|---|---|---|---|---|---|---|---|
| ACB | M | 0.107 | −0.705 | 0.0036 | 0.722 | 0.889 | 0.659 | 5.72 | −653.4 |
|  | DC | 0.108 | −0.68 | 0.00299 | 0.999 | 0.889 | 0.635 | 5.65 | −656.8 |
| ASW | M | 0.187 | 0.352 | 0.0134 | 0.999 | 0.8 | −0.395 | 5.57 | −658.2 |
|  | DC | 0.186 | 0.372 | 0.0134 | 0.999 | 0.8 | −0.415 | 5.56 | −658.3 |
| CLM | M | 0.674 | −1 | 0.255 | 1 | 0.072 | 0.999 | 8.61 | −904.4 |
|  | DC | 0.678 | −1 | 0.25 | 1 | 0.072 | 1 | 8.41 | −922.0 |
| MXL | M | 0.454 | −0.977 | 0.483 | 0.821 | 0.063 | 0.755 | 6.83 | −1198.3 |
|  | DC | 0.462 | −0.996 | 0.472 | 0.859 | 0.0659 | 0.822 | 6.43 | −1269.5 |
| PEL | M | 0.198 | −1 | 0.774 | 0.75 | 0.0278 | 0.999 | 7.17 | −945.7 |
|  | DC | 0.203 | −0.999 | 0.768 | 0.748 | 0.0291 | 0.999 | 6.86 | −936.6 |
| PUR | M | 0.744 | −0.999 | 0.143 | 0.999 | 0.113 | 1 | 9.88 | −1128.6 |
|  | DC | 0.746 | −0.999 | 0.142 | 0.999 | 0.112 | 1 | 9.74 | −1150.8 |

**Table J.5:** Best-fit parameters of the three-pulse model (ppx_xxp_pxx) for the ACB and ASW populations, with the autosomal tract length distribution computed under the M model and under the DC model hot-started from the M optimum.

|  |  | Pulse 1 |  |  |  |  | Pulse 2 |  |  | Pulse 3 |  |  |  |
| Pop. | Model | *R*<sub>EUR</sub> | *R*<sub>EUR</sub><sup>SB</sup> | *R*<sub>AMR</sub> | *R*<sub>AMR</sub><sup>SB</sup> | *t*<sub>1</sub> | *R*<sub>AFR</sub> | *R*<sub>AFR</sub><sup>SB</sup> | *t*<sub>2</sub> | *R*<sub>EUR,2</sub> | *R*<sub>EUR,2</sub><sup>SB</sup> | *t*<sub>3</sub> | ℒ<sub>𝒟</sub>(***θ***) |
|---|---|---|---|---|---|---|---|---|---|---|---|---|---|
| ACB | M | 0.972 | −0.999 | 0.0279 | 1 | 14 | 0.938 | 0.31 | 6.86 | 0.0545 | −0.999 | 3.8 | −578.4 |
|  | DC | 0.975 | −0.999 | 0.025 | 1 | 15 | 0.938 | 0.276 | 6.8 | 0.0539 | −0.977 | 3.82 | −574.9 |
| ASW | M | 0.858 | 0.999 | 0.142 | −1 | 8.73 | 0.921 | −0.999 | 7 | 0.129 | −0.999 | 4.43 | −609.0 |
|  | DC | 0.917 | 1 | 0.0831 | −1 | 8.42 | 0.84 | −1 | 6.26 | 0.0857 | −0.988 | 3.05 | −582.1 |

**Table J.6:**
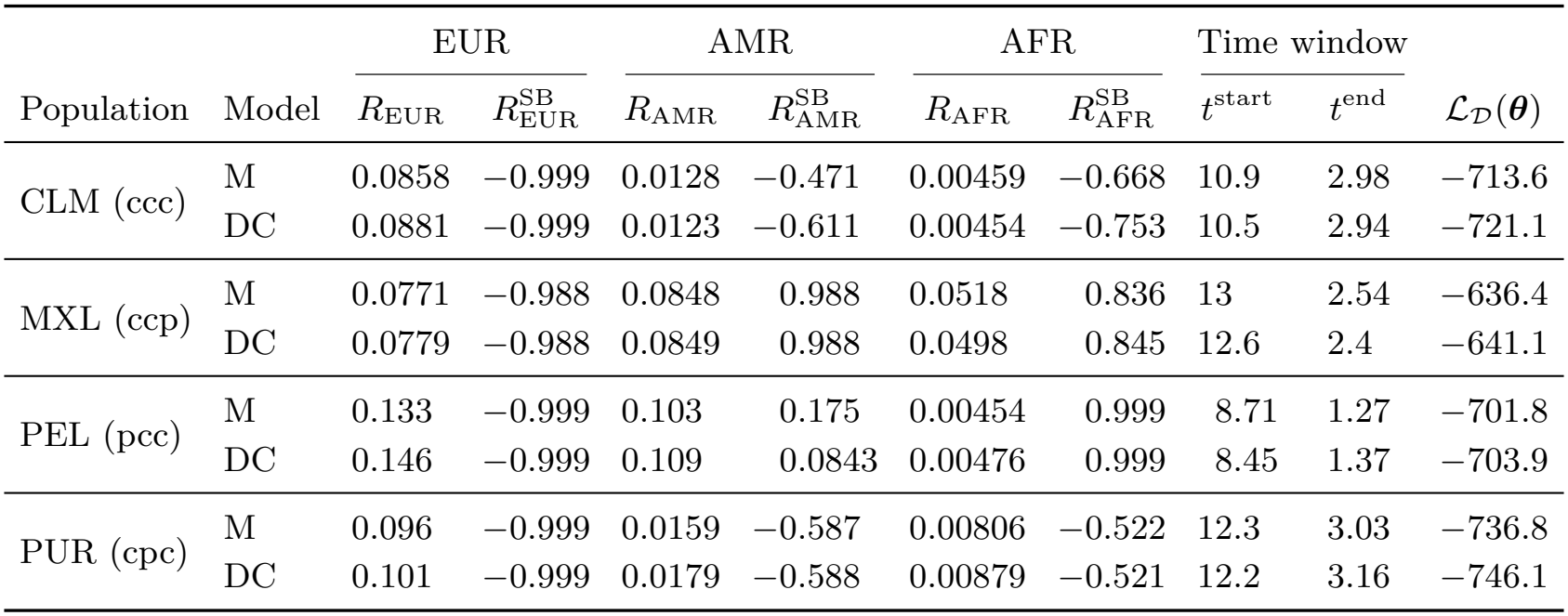
Best-fit parameters of the continuous-migration models for the CLM, MXL, PEL and PUR populations, with the autosomal tract length distribution computed under the M model and under the DC model hot-started from the M optimum. The model name gives, for EUR, AMR and AFR in this order, whether the population contributes through continuous migration between *t*^start^ and *t*^end^ generations ago (c) or through a single pulse *t*^start^ generations ago (p).

|  |  | EUR |  | AMR |  | AFR |  | Time window |  |  |
| Population | Model | *R*<sub>EUR</sub> | *R*<sub>EUR</sub><sup>SB</sup> | *R*<sub>AMR</sub> | *R*<sub>AMR</sub><sup>SB</sup> | *R*<sub>AFR</sub> | *R*<sub>AFR</sub><sup>SB</sup> | *t*<sup>start</sup> | *t*<sup>end</sup> | $\mathcal{L}_{\mathcal{D}}(\boldsymbol{\theta})$ |
|---|---|---|---|---|---|---|---|---|---|---|
| CLM (ccc) | M | 0.0858 | −0.999 | 0.0128 | −0.471 | 0.00459 | −0.668 | 10.9 | 2.98 | −713.6 |
|  | DC | 0.0881 | −0.999 | 0.0123 | −0.611 | 0.00454 | −0.753 | 10.5 | 2.94 | −721.1 |
| MXL (ccp) | M | 0.0771 | −0.988 | 0.0848 | 0.988 | 0.0518 | 0.836 | 13 | 2.54 | −636.4 |
|  | DC | 0.0779 | −0.988 | 0.0849 | 0.988 | 0.0498 | 0.845 | 12.6 | 2.4 | −641.1 |
| PEL (pcc) | M | 0.133 | −0.999 | 0.103 | 0.175 | 0.00454 | 0.999 | 8.71 | 1.27 | −701.8 |
|  | DC | 0.146 | −0.999 | 0.109 | 0.0843 | 0.00476 | 0.999 | 8.45 | 1.37 | −703.9 |
| PUR (cpc) | M | 0.096 | −0.999 | 0.0159 | −0.587 | 0.00806 | −0.522 | 12.3 | 3.03 | −736.8 |
|  | DC | 0.101 | −0.999 | 0.0179 | −0.588 | 0.00879 | −0.521 | 12.2 | 3.16 | −746.1 |

**Figure J.9:**
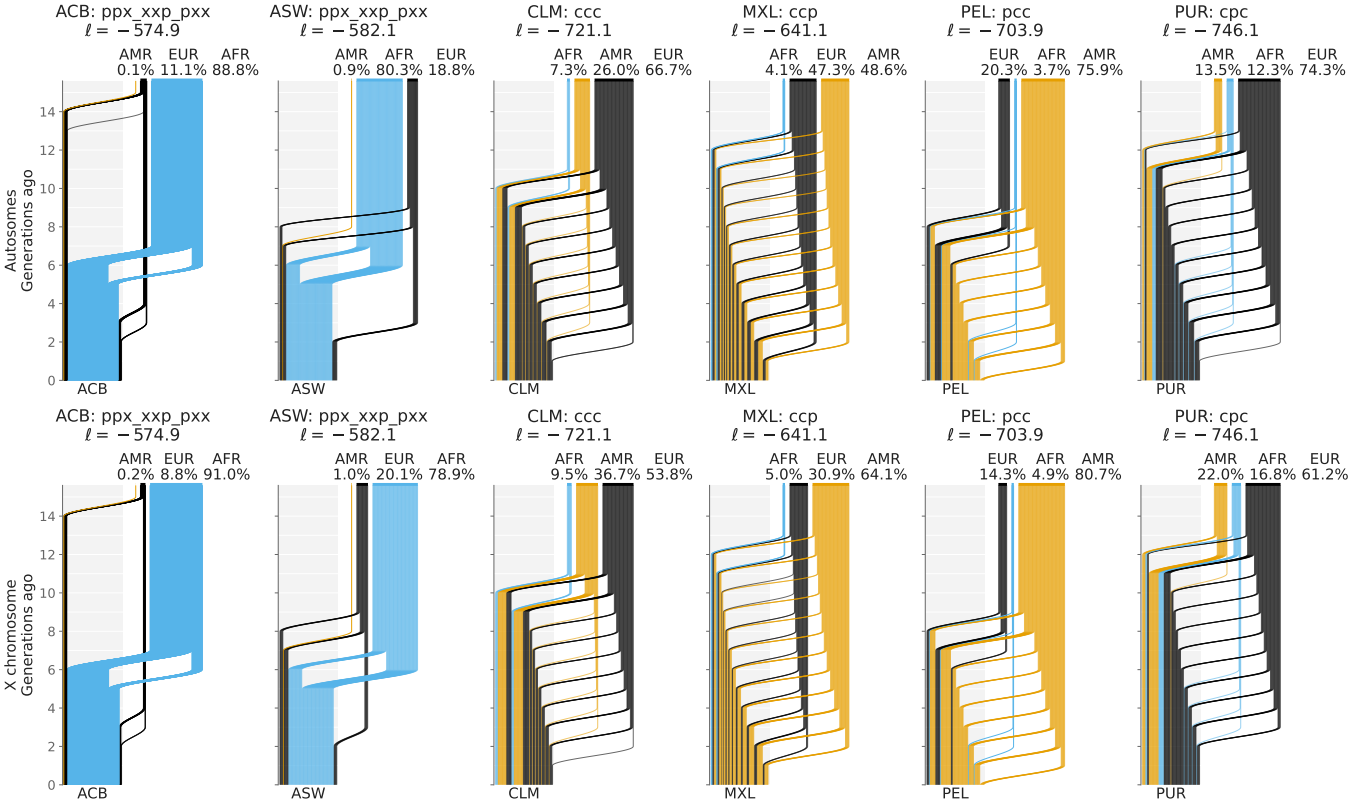
Migration lineage flows inferred for the six populations with the DC model for autosomal admixture, hot-started from the M-model fits. Same layout as Figure 6: model with the highest log-likelihood for each population, autosomes (top row) and X chromosome (bottom row).

**Figure J.10:**
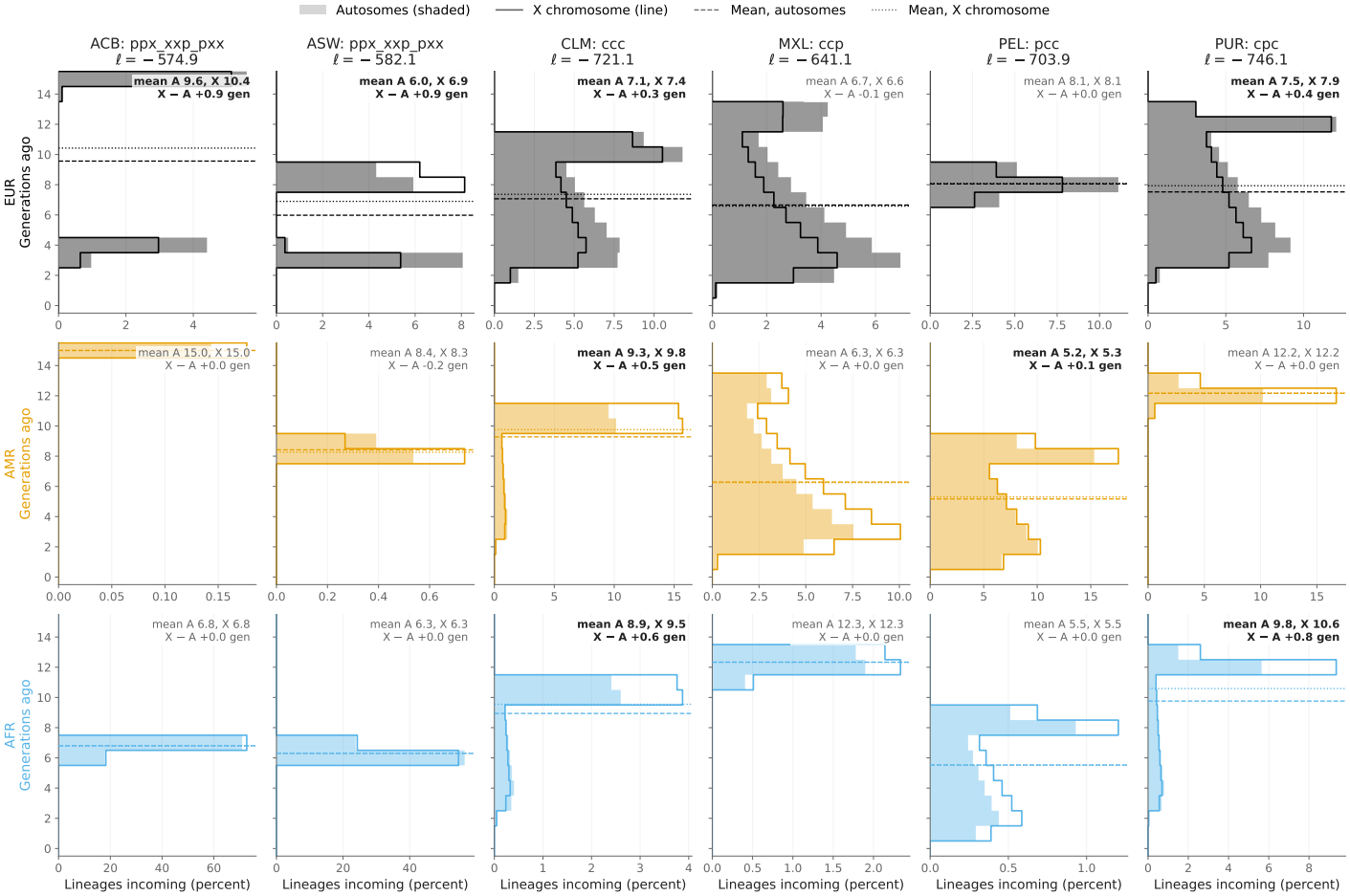
Distribution of migration times inferred for the six populations with the DC model for autosomal admixture, hot-started from the M-model fits, under the same models as Figure J.9. Same layout as Figure J.8.

## Notes

### Competing Interest Statement

The authors have declared no competing interest.

